# Reconstructing regulatory histories of cell fate decisions from single-cell lineage and multi-omics

**DOI:** 10.64898/2026.11.26.769378

**Authors:** Xiaochen Yu, Zihao Wang, Zhenquan Zhang, Yuxin Wang, Han Wang, Yuting Lin, Lijun Hong, Wenjing Yang, Zhiwei Huang, Yu Li, Xiaoshu Chen, Xionglei He, Jian-Rong Yang, Jiajun Zhang

## Abstract

Understanding how distinct cell identities emerge from common progenitors requires access to regulatory histories that molecular snapshots cannot directly reveal. We introduce RegArch, a probabilistic framework integrating transcriptomic profiles, chromatin-derived evidence, and time-scaled cell lineages to reconstruct terminal and unobserved ancestral gene regulatory networks (GRNs). These lineage-resolved networks enable characterization of regulatory reorganization, prioritization of differentiation-associated and branch-biased regulators, and identification of constitutive, lineage-associated, and state-restricted modules. Simulations demonstrate ancestral network recovery and improved terminal GRN inference. In *Caenorhabditis elegans*, inferred ancestral GRNs combined with measured regulator expression generated target-expression signatures preferentially matching their corresponding progenitor profiles. EMS lineage analyses identified a shared regulatory module and branch-enriched modules with distinct ancestral representation. In zebrafish hearts sampled after injury, developmental ancestry informed endocardial- and epicardial-associated candidate regulator prioritization. RegArch thus generates testable hypotheses about the regulatory origins of cellular diversity.

## Introduction

Cell fate diversification involves both the inheritance of regulatory programs from common progenitors and their reorganization as descendant cells acquire distinct identities (*1–3*). Gene regulatory networks (GRNs) describe relationships between transcriptional regulators and their target genes, yet networks reconstructed for differentiated cell types capture only the observed endpoints of a shared lineage history. Organizing cell identities by their ancestry can therefore complement static reference atlases (*4, 5*). A regulatory interaction shared by two descendants may have been inherited from their common ancestor or acquired independently along separate branches. Conversely, differences between terminal networks do not reveal where along the lineage the underlying regulatory changes arose. These possibilities can produce similar terminal patterns but imply different histories of regulatory inheritance and reorganization. Distinguishing them would help explain how related cell identities retain common regulatory features while acquiring branch-associated differences (*6, 7*).

Inferring these histories from single-cell molecular data is challenging. Transcriptomic and chromatin-accessibility assays characterize sampled cells, but destructive profiling generally leaves the regulatory networks of their ancestors unobserved (*8, 9*). Moreover, even accurately inferred terminal GRNs do not uniquely determine how these networks arose. Different ancestral regulatory configurations and combinations of interaction retention, gain, loss, and sign change can produce similar terminal patterns. Reconstructing regulatory history is therefore an underdetermined inverse problem, rather than simply a matter of ordering observed cell states. The central challenge is to identify what additional information and modeling assumptions can constrain ancestral regulatory states and branch-associated changes.

Existing computational methods address complementary aspects of this challenge. Pseudotime and trajectory approaches order sampled cells along inferred developmental paths, while dynamic GRN methods such as Dictys estimate how regulatory relationships vary across developmental continua (*10–12*). Multi-omic GRN methods integrate expression, chromatin accessibility, and regulatory sequence information to infer context-specific networks (*13–18*). Methods incorporating lineage information, including LineageOT, CoSpar, and moslin, infer cell-state trajectories, fate biases, or cross-time couplings (*19–21*). For GRN inference, scMTNI jointly estimates networks for related cell types using lineage structure; earlier tree-structured and phylogeny-informed approaches, including TREEGL, also connect network estimates across related contexts (*22–24*). LineageVAE addresses a complementary historical task by reconstructing progenitor transcriptional states (*25*). Together, these studies have advanced the inference of developmental dynamics and lineage-related regulation. The specific target of the present work is probabilistic support for signed regulator–target states at unobserved ancestral nodes and their distribution across lineage branches.

Lineage information provides additional constraints on ancestral regulatory histories. Heritable CRISPR/Cas9 barcodes and related recording strategies reveal ancestry among sampled descendants (*8, 26–28*), while established developmental lineages, as in *C. elegans*, provide mapped ancestor–descendant relationships (*29, 30*). Unlike a pseudotime ordering, a lineage tree encodes shared ancestry and branching relationships; when temporal calibration is available, its branch lengths also provide a timescale for modeling regulatory-state changes. Yet even a well-resolved lineage tree does not directly reveal the regulatory interactions present at unobserved ancestral nodes. Inferring these ancestral states therefore requires integrating lineage constraints with molecular evidence from observed cells through an explicit model of regulatory-state evolution.

Here, we introduce RegArch, a probabilistic framework that combines transcriptomic and chromatin-derived evidence with cell lineage relationships to infer regulatory histories on time-scaled cell fate maps. RegArch jointly estimates regulator–target coefficients at observed terminal states using an objective that integrates expression fit, chromatin support, and lineage compatibility. These coefficients provide evidence for a three-state model in which regulatory interactions can be negative, absent, or positive and evolve along the tree. Probabilistic inference then estimates regulatory-state support at unobserved ancestral nodes, while continuous ancestral coefficients are obtained through a separate projection step. The resulting lineage-resolved networks allow us to examine regulatory interactions broadly represented across related branches, branch-associated regulatory differences, and candidate regulators and regulatory modules associated with cell fate divergence.

We evaluated RegArch using synthetic data with known regulatory histories, testing recovery of terminal and unobserved ancestral GRNs and the contributions of lineage and chromatin evidence. In *C. elegans*, inferred ancestral GRNs combined with measured regulator expression yielded target-expression signatures preferentially matched to their corresponding ancestral nodes. Separate lineage-resolved analyses identified a candidate interaction module broadly represented across both E- and MS-derived states, together with E-enriched and MS-enriched modules associated with intestinal and mesodermal/pharyngeal programs, respectively. We further applied RegArch to non-cardiomyocytes sampled seven days after zebrafish heart injury, using recorded developmental ancestry to characterize regulatory differences among post-injury cell populations, including endocardial–epicardial contrasts. Together, these analyses demonstrate model-conditioned recovery in synthetic benchmarks and identify biologically interpretable lineage-associated regulatory patterns, providing testable hypotheses about regulatory inheritance and branch-associated reorganization.

## Results

### RegArch reconstructs regulatory histories on time-scaled cell fate maps

RegArch represents regulatory histories as signed regulator–target states distributed over a time-scaled cell fate map (Fig. 1a,b). By linking observed terminal states through their lineage relationships, the framework estimates regulatory states at both observed descendants and unobserved ancestral nodes.

**Figure 1.**
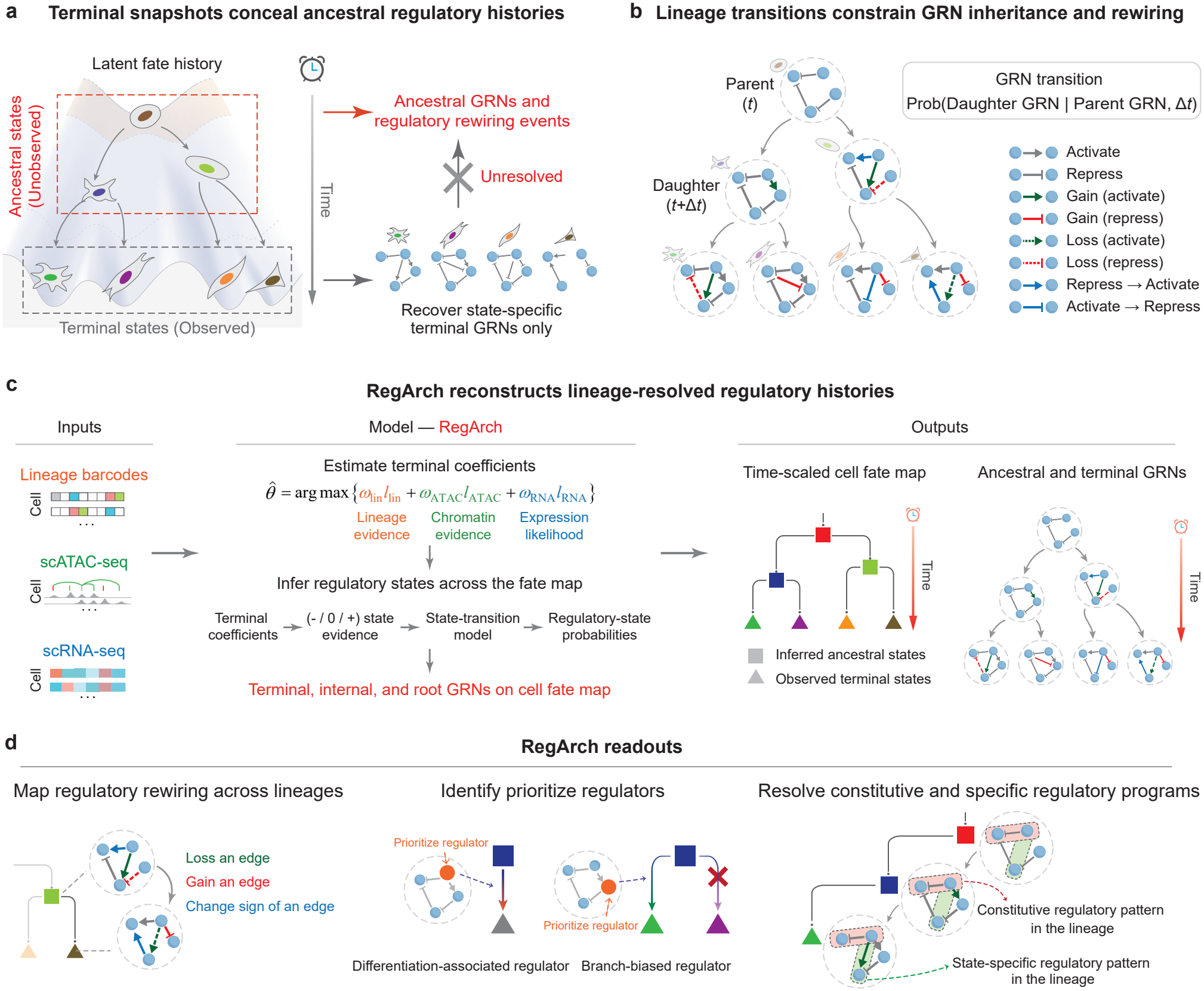
RegArch reconstructs lineage-resolved regulatory histories from single-cell lineage and multi-omic data. **(a)** Terminal molecular snapshots do not directly reveal the regulatory histories linking observed cell states to their unobserved ancestors. Conventional state-specific GRN inference estimates networks for sampled terminal states but leaves ancestral regulatory programs and the ordering of regulatory changes unresolved. **(b)** Conceptual model of regulatory-state evolution along a lineage branch. For each regulator–target pair, a latent regulatory state may be retained, gained, lost, or switched between positive and negative regulation along a parent-to-descendant branch. State-transition probabilities depend on the lineage-time interval through the signed three-state CTMC. **(c)** RegArch inference framework. Terminal regulatory coefficients are estimated by jointly integrating RNA-expression fit, chromatin-derived regulatory evidence, and lineage evidence on a time-scaled cell fate map. The optimized coefficients are converted into three-state regulatory evidence. Tree-wide probabilistic inference then yields state marginals and state-support GRNs for observed terminal and latent ancestral nodes. Continuous coefficients are obtained separately through lineage projection. **(d)** Downstream analyses of lineage-resolved GRNs. RegArch characterizes inferred regulatory changes across lineages, prioritizes differentiation-associated and branch-biased regulators, and identifies constitutive, lineage-associated, and state-restricted regulatory modules.

The fate map defines the branching relationships and time intervals used by the regulatory-state model. For barcode-based datasets, RegArch reconstructs relationships among sampled cells and summarizes their separation history across annotated terminal cell types. Established developmental lineages, as in *C. elegans*, can instead be supplied directly. Branch lengths specify the time intervals over which regulatory states evolve in the model, with their biological interpretation depending on lineage recording and temporal calibration (**Methods**; **Supplemental Notes 1.2**).

RegArch estimates continuous regulator–target coefficients at molecularly observed terminal states using an objective that combines RNA-expression fit, chromatin-derived evidence, and lineage compatibility (Fig. 1c). The lineage term is defined through a three-state continuous-time Markov model of negative, absent, and positive regulatory associations, allowing lineage structure to inform terminal-coefficient estimation. The optimized coefficients provide terminal-state evidence for tree-based probabilistic inference, yielding regulatory-state support at terminal, internal, and root nodes. Continuous ancestral coefficients are constructed separately by projecting terminal coefficient magnitudes along the lineage (**Methods**; **Supplemental Notes 1.3**).

The resulting lineage-resolved state-support networks summarize the distribution of candidate regulatory interactions across related cell states (Fig. 1d). They provide the basis for identifying broadly represented and branch-associated interactions, prioritizing differentiation-associated and branch-biased regulators, and characterizing regulatory edge modules.

### Synthetic benchmarks support inference of terminal and latent ancestral GRNs

We evaluated RegArch using synthetic lineage-resolved data with known signed GRNs at the root, internal nodes, and terminal states (Fig. 2a). RNA- and ATAC-like observations were generated only at terminal states, while ancestral GRNs were withheld during inference and used as ground truth for evaluation (**Supplemental Notes 1.4.1**). This design allows recovery at molecularly observed terminal states and unobserved ancestral nodes to be assessed separately.

**Figure 2.**
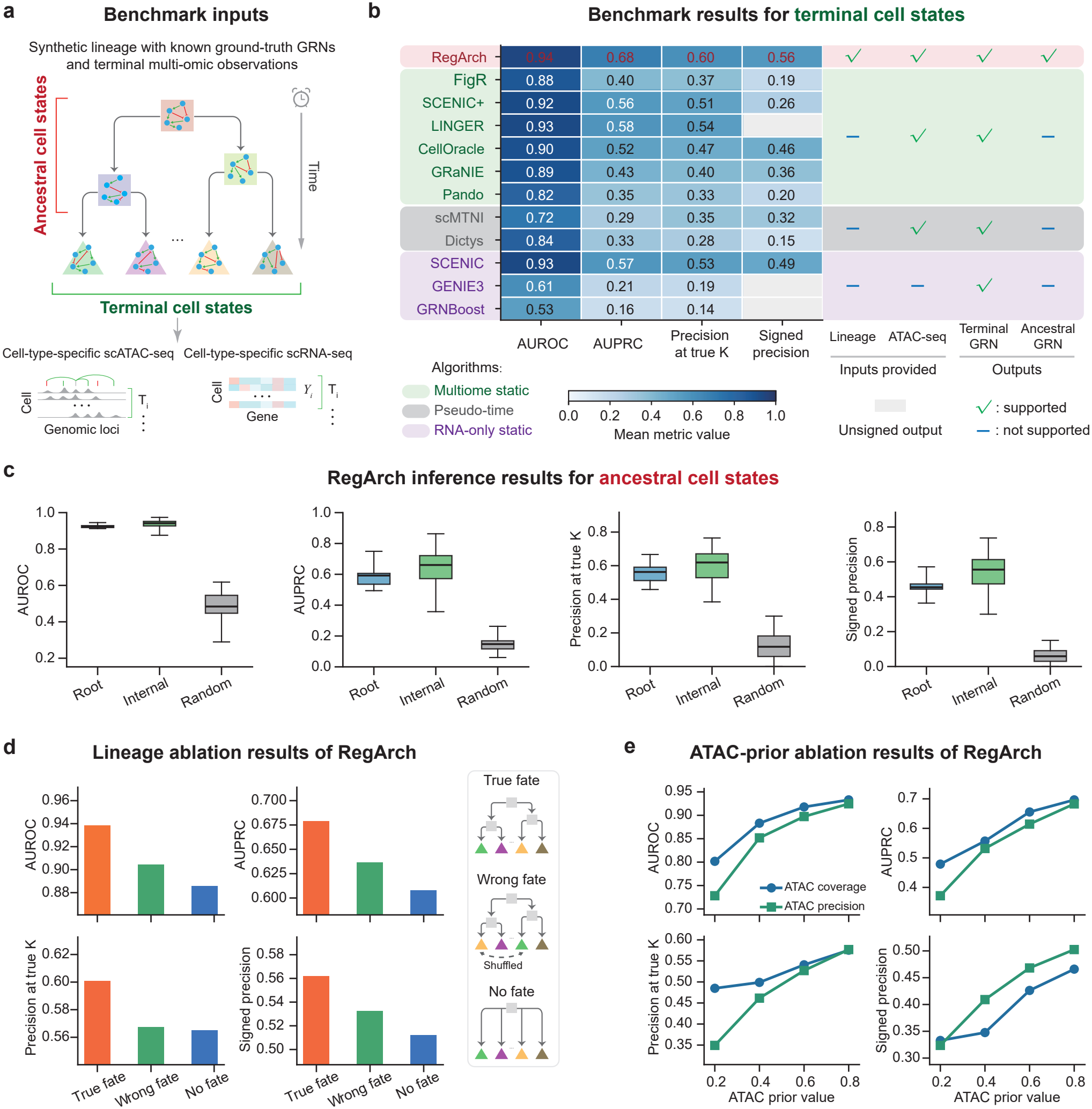
Benchmarking RegArch on synthetic lineage-resolved multi-omic data with known regulatory histories. **(a)** Benchmark design. Signed ground-truth GRNs are generated at all nodes of a synthetic time-scaled fate map, whereas scRNA-seq-like and scATAC-seq-like observations are generated only at terminal states to mimic destructive single-cell profiling. **(b)** GRN inference at observed terminal states. RegArch is compared with static RNA-only, static multi-omic, and pseudotime- or lineage-based GRN inference methods. Performance is assessed using AUROC, AUPRC, Precision@true-*K*, and signed precision. RegArch interactions are ranked by the absolute signed regulatory-state support score 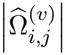. The matrix on the right summarizes the molecular inputs and terminal or ancestral outputs supported by each method. **(c)** GRN inference at unobserved ancestral states. Internal-node and root GRNs are evaluated against simulated ground-truth networks and compared with an uninformed random-ranking baseline. No molecular observations from these ancestral nodes are used for inference. **(d)** Lineage-structure ablation. Terminal-state inference is evaluated using the correct fate map, a perturbed fate map, or no lineage-evidence term, with terminal molecular observations held fixed. **(e)** ATAC-prior ablation. The coverage and correctness of chromatin-derived regulator–target evidence are varied systematically, while ground-truth GRNs, RNA observations, and lineage structure are held fixed.

#### Recovery of terminal regulatory interactions

Across a common set of non-self regulator–target pairs, RegArch achieved an AUROC of 0.94, an AUPRC of 0.68, Precision@true-*K* of 0.60, and signed precision of 0.56 (Fig. 2b), the highest reported value for each metric among the evaluated methods. The differences were most pronounced for AUPRC and Precision@true-*K*, which emphasize recovery of sparse true interactions. Interactions were ranked by the magnitude of the signed state-support score 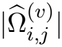, with regulatory signs evaluated separately for methods returning directional predictions.

#### Recovery of latent ancestral regulatory states

No RNA or ATAC measurements from internal or root nodes were used for inference. RegArch recovered ancestral regulatory states above random-ranking baselines across all four metrics (Fig. 2c). Recovery was generally stronger at internal nodes than at the root, consistent with greater uncertainty farther from terminal molecular observations. Because the comparison methods did not produce GRNs for these latent nodes, ancestral performance was evaluated against simulated ground truth rather than competing ancestral predictions. These results demonstrate ancestral recovery under the specified fate-map and regulatory-state transition model.

#### Contribution of lineage and chromatin evidence

To assess the contribution of lineage information, we held terminal molecular observations fixed and compared inference using the correct fate map, a perturbed topology, or no lineage-evidence term (Fig. 2d). The correct map performed best across all four metrics, whereas the latter two conditions yielded lower scores, with small differences between them for some metrics. Thus, correct lineage structure provided additional information beyond terminal molecular observations in this benchmark. We next varied the coverage and precision of chromatin-derived regulator–target priors (Fig. 2e). Recovery generally improved with greater prior coverage or precision, although less reliable priors still permitted informative predictions. These results demonstrate complementary contributions of lineage structure and chromatin evidence to GRN reconstruction.

Together, these synthetic benchmarks support terminal GRN inference and model-conditioned recovery of unobserved ancestral regulatory states. We next examined whether the inferred ancestral networks were consistent with experimental expression measurements in *C. elegans*, where ancestral GRN ground truth is unavailable.

### Inferred ancestral GRNs and measured regulator expression yield node-consistent target signatures in *C. elegans*

We next examined RegArch in *C. elegans* embryogenesis, where a well-characterized lineage provides established ancestor–descendant relationships (*29, 30*). We used the canonical embryonic lineage directly, retaining the established node nomenclature. Because complete ancestral GRN ground truth is unavailable, we assessed the inferred networks through their consistency with experimental progenitor expression rather than direct comparisons with known regulatory interactions.

Embryonic scRNA-seq profiles, including the ancestral-node expression measurements used for evaluation, were obtained from a lineage-resolved single-cell atlas (*31*). The separate fluorescence-based expression resource (*32, 33*) was used only to define the intersecting set of 34 regulators and 41 targets, not to provide expression measurements for this evaluation (see **Methods** and **Data availability**). Chromatin-derived regulatory evidence was obtained from an L2-stage accessibility atlas (*34*) and served as a cross-stage prior rather than a direct measurement of embryonic ancestral chromatin.

The primary evaluation included six ancestral nodes with sufficient experimental coverage to obtain well-resolved expression profiles. A broader evaluation included nine additional nodes with lower coverage, yielding 15 experimentally sampled ancestral nodes in total. Nodes without measured expression profiles were excluded, and node selection was based on experimental coverage rather than RegArch inference scores (**Supplemental Notes 1.4.2–1.4.3**).

For each evaluable node, we combined its inferred ancestral GRN with *regulator expression measured at that node* to predict target-gene expression (Fig. 3a). Predicted and measured target profiles were converted into high-expression gene signatures and compared using pairwise matching costs. We then ranked the biologically correct one-to-one correspondence against alternative assignments (Fig. 3b). Node identities were withheld only during the assignment step; the regulator-expression inputs used to generate predictions remained node-specific. Thus, this procedure evaluates the expression consistency of the combined predictor, rather than the independent predictive contribution of ancestral GRN variation.

**Figure 3.**
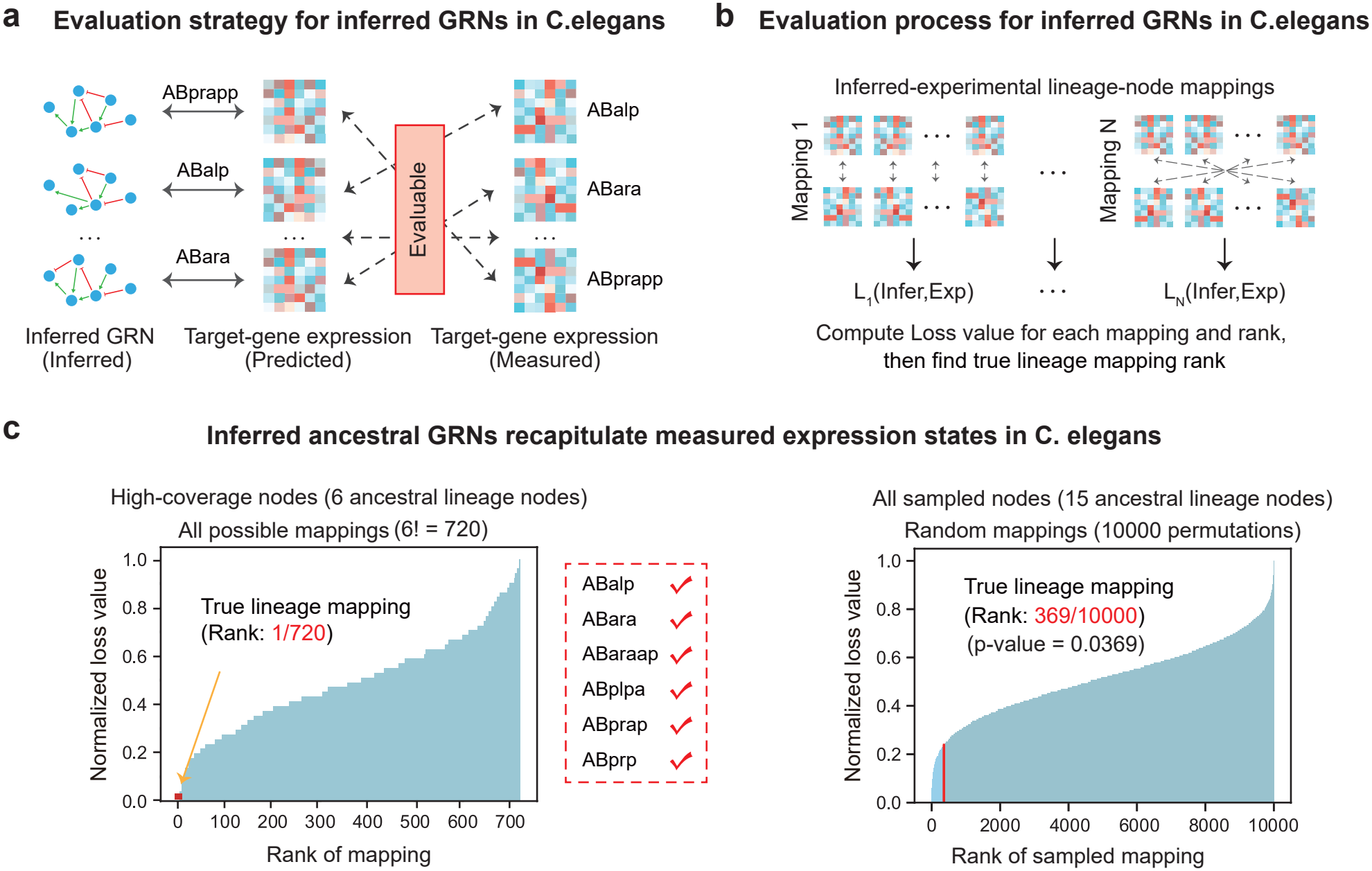
Expression-level evaluation of RegArch-inferred ancestral GRNs in *C. elegans*. **(a)** Evaluation strategy. For each experimentally evaluable ancestral lineage node, the inferred GRN is combined with measured regulator-gene expression to predict a target-gene expression profile. Predicted profiles are compared with measured profiles from candidate ancestral nodes without using node identities during the matching step. **(b)** Assignment-based evaluation. Node labels are withheld during assignment. Pairwise losses are calculated between predicted and measured target-expression profiles, and one-to-one assignments are ranked by their total losses. The predictions themselves use node-matched measured regulator expression. **(c)** Mapping results at two levels of experimental sampling coverage. Left, six high-coverage ancestral nodes are evaluated by exhaustively enumerating all 6! = 720 possible mappings; the biologically correct mapping has the lowest normalized loss (rank 1*/*720). Right, all 15 ancestral nodes with directly sampled expression data are evaluated using 10,000 Monte Carlo mappings; the biologically correct mapping ranks 369th (*P* = 0.0369). Nodes without sampled cells are excluded from this expression-level evaluation.

For the six high-coverage nodes, the biologically correct correspondence achieved the lowest loss among all 6! = 720 possible assignments (rank 1*/*720; Fig. 3c, left). Extending the evaluation to all 15 sampled ancestral nodes, the correct correspondence ranked 369*/*10,000 among sampled assignments, corresponding to an empirical one-sided *P* = 0.0369 (Fig. 3c, right). The weaker separation in the broader analysis is consistent with the lower coverage of the nine additional nodes, although coverage was not independently isolated as the cause. The six-node set is contained within the 15-node set and does not constitute an independent validation cohort.

Together, these results show that target-expression signatures generated from inferred ancestral GRNs and measured regulator expression preferentially match the corresponding experimental ancestral profiles. This conditional expression consistency provides experimental support complementary to the synthetic GRN recovery tests and motivates examining how candidate regulatory interactions are distributed and reorganized along the *C. elegans* lineage.

### Lineage-resolved regulatory interactions exhibit retention and reorganization patterns in *C. elegans*

We next examined how inferred regulatory interactions were distributed across the *C. elegans* lineage (Fig. 4). The main analyses used 34 regulators and 41 targets shared by the single-cell and fluorescence-based expression resources, with parallel analyses covering 244 regulators and 339 targets (Fig. S7a; **Supplemental Notes 1.5**). The displayed branches represent different regions of the lineage and illustrate complementary aspects of regulatory organization.

**Figure 4.**
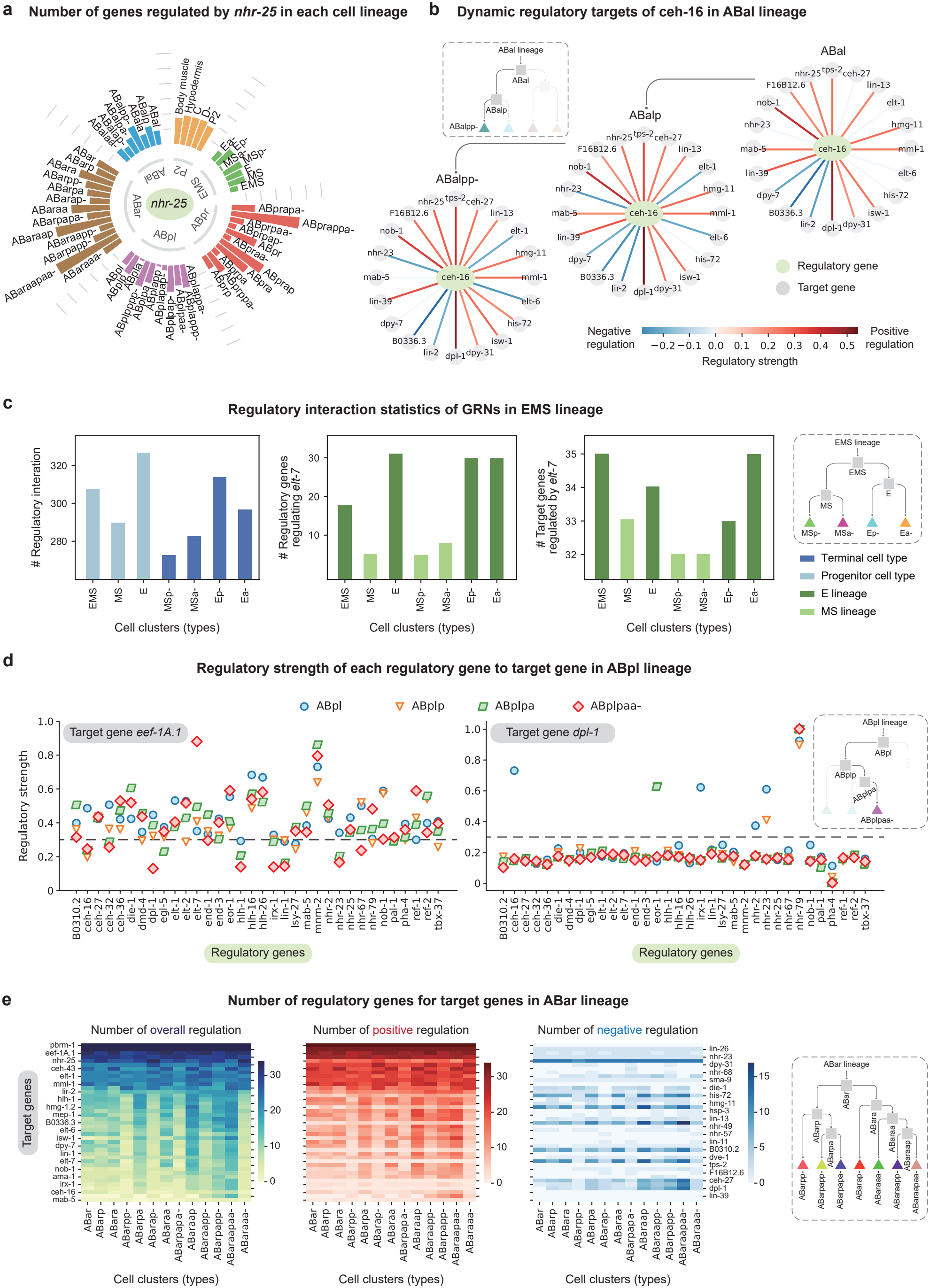
Lineage-resolved GRNs reveal regulatory reorganization during *C. elegans* embryogenesis. **(a)** Number of inferred downstream targets of *nhr-25* across lineage nodes. Radial sectors represent lineage states, and bar heights indicate inferred target coverage. **(b)** Inferred regulatory targets of *ceh-16* along the ABal–ABalp–ABalpp trajectory. Red and blue edges indicate positive and negative inferred interactions, respectively; edge-color intensity represents the RegArch regulatory score. Regulatory-interaction statistics across the EMS lineage: the total number of retained regulator–target interactions, the number of upstream regulators of *elt-7*, and the number of downstream targets of *elt-7*. RegArch scores for upstream regulators of the example targets *eef-1A*.*1* and *dpl-1* along the ABpl lineage. The dashed horizontal line indicates the predefined downstream edge-selection threshold. **(e)** Total, positive, and negative retained upstream regulator counts for target genes across the ABar lineage, illustrating variation in regulatory connectivity and sign composition across lineage nodes.

We first examined regulator-level target coverage across related lineage states. The number of inferred targets of *nhr-25* remained relatively high in portions of the ABara- and ABpra-derived branches (Fig. 4a), indicating broad regulatory coverage across these states without necessarily implying persistence of identical interactions. NHR-25 has an established role in *C. elegans* epidermal development, providing biological context for its inferred lineage-associated regulatory patterns (*35, 36*).

To resolve changes in specific regulatory associations, we examined *ceh-16* along ABal *→* ABalp *→* ABalpp- (Fig. 4b). Its inferred interactions with targets including *nhr-23, elt-1, mab-5*, and *dpy-7* varied in sign or support across the displayed nodes, revealing lineage-associated shifts in the reconstructed regulator–target profile. CEH-16/Engrailed is known to participate in embryonic epidermal patterning and seam-cell specification (*37*), providing developmental context for these candidate regulatory changes.

Network connectivity also varied across the EMS lineage (Fig. 4c). In the 34-regulator/41-target analysis, MS had more inferred interactions than MSa-, while E had more than Ep- or Ea- and also exceeded EMS. In contrast, the broader 244-regulator/339-target analysis showed higher counts at MSa-, Ep-, and Ea- than at their respective parents (Fig. S7b). These differences show that connectivity trends depend on the candidate-interaction universe and cannot be interpreted as a general progression in network size. Within the E-related states, *elt-7* displayed substantial inferred incoming and outgoing connectivity, consistent with its known involvement in intestinal differentiation (*38*).

Regulatory-input patterns further differed between target genes. Along ABpl *→* ABplp *→* ABplpa *→* ABplpaa-, *eef-1A*.*1* exhibited a broader distribution of inferred upstream regulatory scores, whereas *dpl-1* showed predominantly low scores with a few stronger candidate inputs (Fig. 4d). Across the displayed ABar branches, positive inferred inputs outnumbered negative inputs for many targets, although the balance varied among genes, including *pbrm-1* and *nhr-25* (Fig. 4e).

Together, these analyses distinguish lineage-associated regulatory patterns at multiple levels: regulator target coverage, signed support for individual interactions, and node-dependent network connectivity and input composition. This lineage-resolved view provides a basis for examining how candidate regulatory programs are shared across related branches or preferentially associated with distinct daughter-cell identities.

### Branch-associated regulators and edge modules distinguish shared and divergent *C. elegans* programs

The lineage-associated variation in individual regulatory interactions raises a further question: how are these interactions organized in relation to the distinct transcriptional programs of daughter lineages? We examined this through ancestral regulator coverage, regulatory asymmetry at lineage bifurcations, and modules of interactions distributed across related lineage states (Fig. 5).

**Figure 5.**
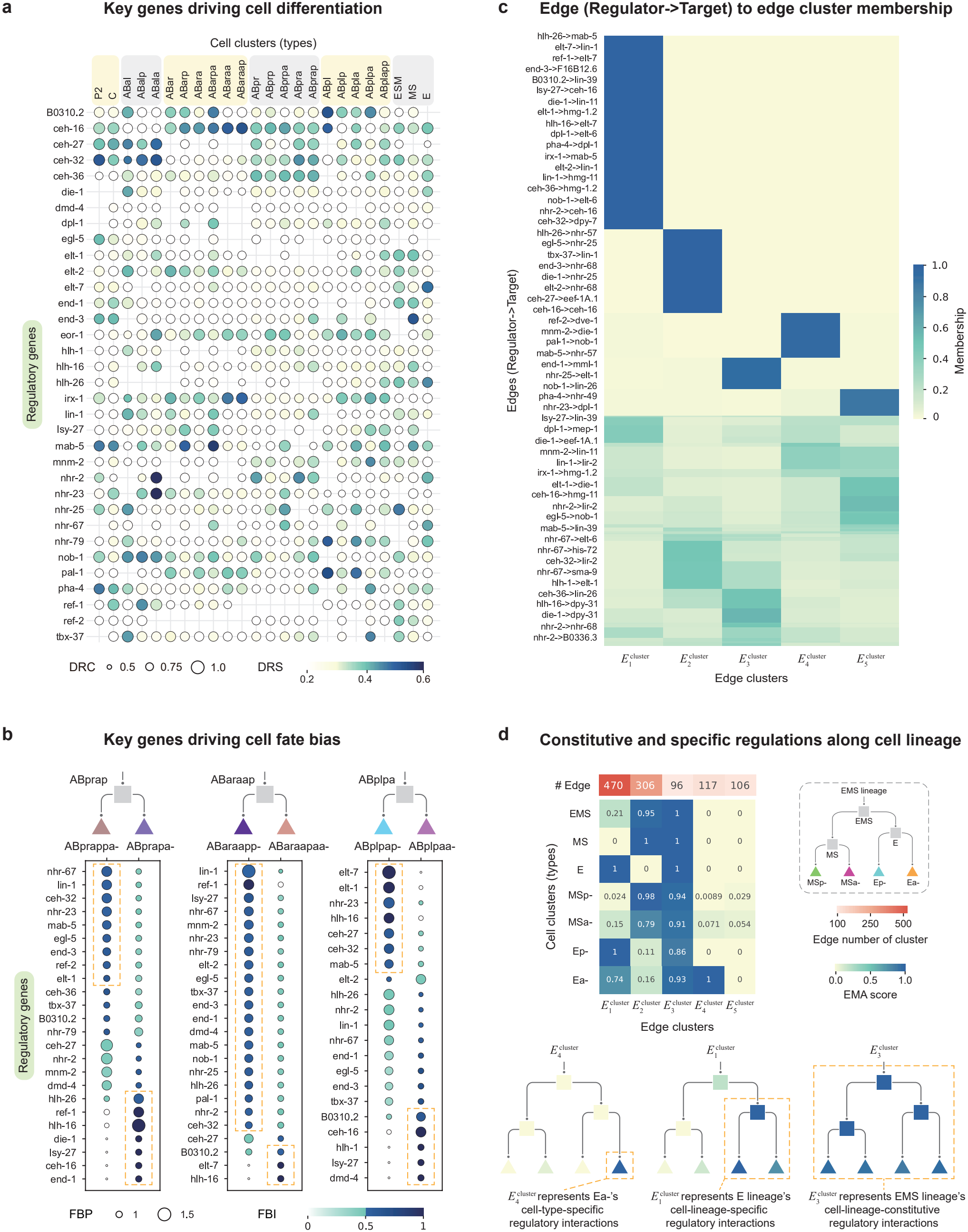
Prioritization of differentiation-associated and branch-biased regulators and identification of regulatory modules in *C. elegans*. **(a)** Prioritization of differentiation-associated regulators across lineage nodes. Circle size indicates Differentiation Regulation Coverage (DRC), and color indicates Differentiation Regulation Support (DRS). **(b)** Prioritization of branch-biased regulators at representative lineage bifurcations. Circle size indicates Fate Bias Preference (FBP), and color indicates Fate Bias Index (FBI). Higher values indicate stronger asymmetric alignment between the inferred regulatory program and the corresponding daughter branch. **(c)** Fuzzy C-Means membership of regulator–target interactions across five edge modules. Rows represent inferred regulatory interactions, and columns represent edge modules. **(d)** Edge Module Activity (EMA) across the EMS lineage. The heatmap shows the fraction of each module’s interactions retained at each lineage node. Representative patterns include an Ea-specific module 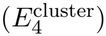, an E-lineage-associated module 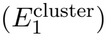, and an EMS-shared constitutive module 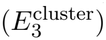.

Differentiation Regulation Coverage (DRC) measures the fraction of highly expressed descendant targets receiving retained positive interactions from a candidate ancestral regulator, while Differentiation Regulation Support (DRS) measures the mean support of these interactions (Fig. 5a; **Methods**). Together, these scores quantify the breadth and strength of inferred positive regulatory associations with descendant expression programs. The intestinal regulator *elt-7* showed elevated coverage and support in EMS/E-associated states, consistent with its established role in intestinal differentiation (*38*). Other regulators, including *ceh-16, nhr-25*, and *B0310*.*2*, showed support across several lineage contexts, indicating less branch-restricted patterns.

Compared with a correlation-based network followed by recursive lineage smoothing, RegArch-based regulator prioritization achieved higher precision and recall and lower false-positive rates against a reference defined by measured ancestral regulator expression (Fig. S15). This comparison indicates better agreement with the expression-based reference rather than experimentally verified fate-regulator activity. Additional predictions from the 244-regulator/339-target analysis are presented in Fig. S16 and Fig. S8–S14.

We next examined whether inferred ancestral regulators preferentially aligned with one of two daughter expression programs. Fate Bias Preference (FBP) combines positive interactions with genes enriched in the focal daughter and negative interactions with genes enriched in the alternative daughter, while Fate Bias Index (FBI) measures the relative positive regulatory support directed toward the focal program (Fig. 5b; **Methods**). At the ABprap bifurcation, *nhr-67, lin-1*, and *ceh-32* showed stronger preference toward ABprappa-, whereas *hlh-16, ref-1*, and *hlh-26* were more closely associated with ABprapa-. Other bifurcations showed distinct candidate preferences, including *lin-1* and *ref-1* toward ABaraapp- and *elt-7* toward ABplpap-. Broader results are shown in Fig. S17 and Fig. S18.

To examine regulatory organization beyond individual regulators, we clustered binary regulator–target interaction profiles across lineage nodes into five edge modules using fuzzy C-means (Fig. 5c). Edge Module Activity (EMA) measures the fraction of a module’s interactions represented at each node (Fig. 5d; **Methods**). In the EMS lineage, module 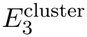 was broadly represented at EMS and throughout both E- and MS-derived states. By contrast, 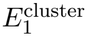 was enriched in E descendants, whereas 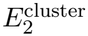 was strongly represented at EMS and in MS descendants but largely absent from the E branch. These distinct distributions are consistent with the separation of intestinal programs in the E lineage and mesodermal/pharyngeal programs in the MS lineage, involving known regulators such as *elt-2, elt-7, hlh-1*, and *pha-4* (*39–42*). Module 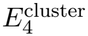 was enriched at Ea-, whereas 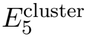 was weakly represented across the displayed EMS nodes. The larger-gene-set analysis also revealed broadly represented and branch-enriched modules, although their cluster identities differ (Fig. S19).

Together, these results reveal two complementary patterns in the inferred EMS regulatory history: candidate interactions represented across a common ancestor and both daughter lineages, and interactions preferentially distributed within individual descendant branches. Their correspondence with established E- and MS-associated developmental programs provides a biologically interpretable basis for investigating regulatory inheritance and branch-associated reorganization during cell fate divergence.

### Developmental lineage information organizes regulatory differences among zebrafish cardiac cells after injury

We next examined RegArch in a distinct biological setting using non-cardiomyocytes from zebrafish hearts sampled seven days post-injury (dpi). We integrated scRNA-seq and lineage barcode data (*43, 44*) with independently generated cardiac scATAC-seq data (*45*) (Fig. 6a). The six populations comprised endocardium, epicardium, smooth muscle cells, fibroblasts, macrophages, and T cells. Because the barcodes were introduced in one-cell embryos and primarily recorded early developmental ancestry, they provide lineage relationships rather than a record of cell divisions following cardiac injury (*43*).

**Figure 6.**
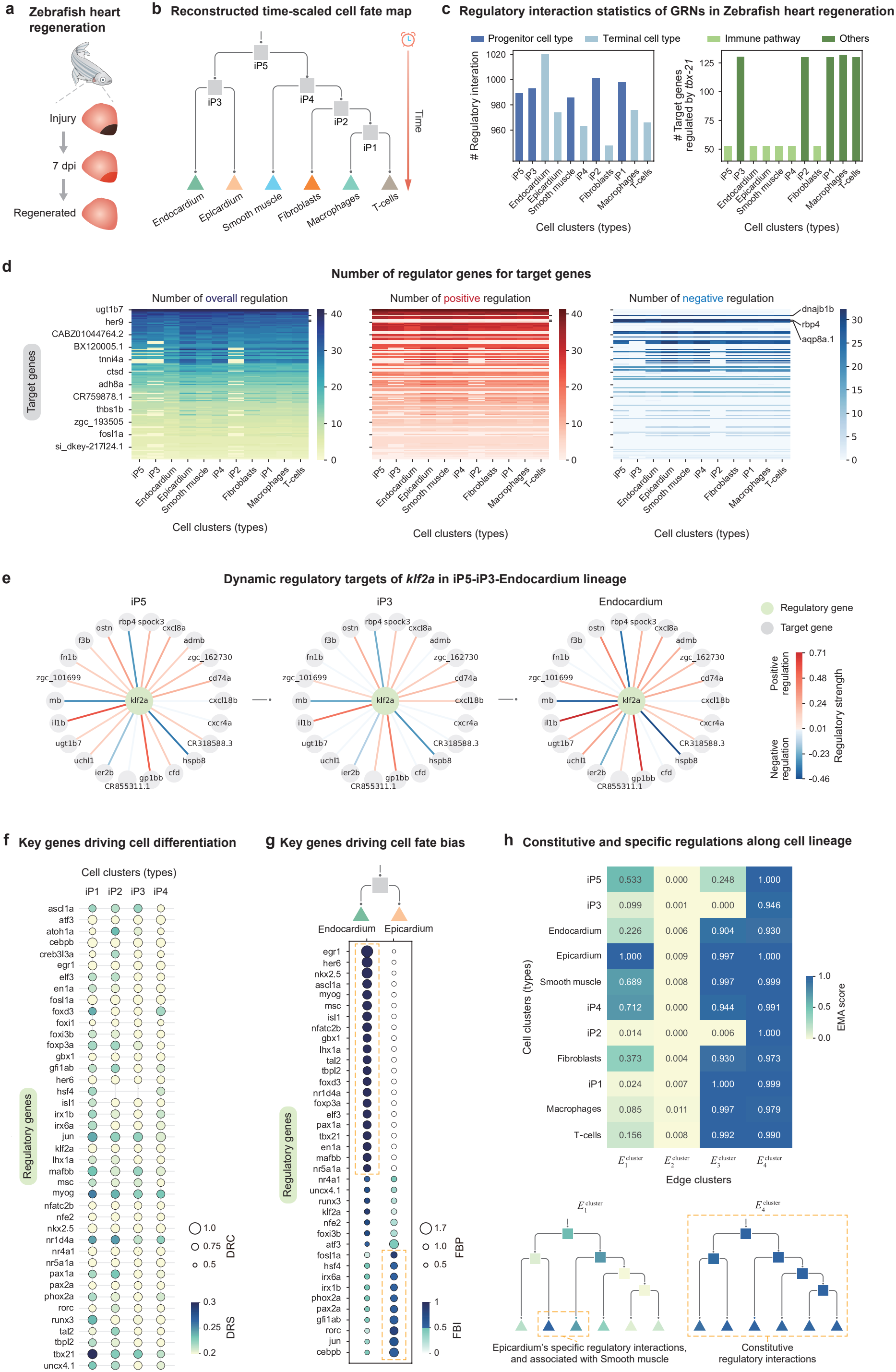
Developmental-lineage-associated regulatory patterns among zebrafish cardiac cells sampled after injury. **(a)** Schematic showing the sampling point at 7 days post-injury. Lineage barcodes were recorded during early embryogenesis, not during the post-injury interval. **(b)** Developmental-lineage-informed fate map connecting six observed non-cardiomyocyte populations through five inferred internal states (iP1–iP5). The internal states are model estimates, not directly observed post-injury progenitors. **(c)** Inferred regulatory-interaction statistics across fate-map nodes. Left, counts of retained interactions; right, downstream target coverage of *tbx21*. **(d)** Counts of total, positive, and negative inferred upstream regulators per target gene. **(e)** *klf2a*-centered scores at iP5, iP3, and endocardium. Red and blue indicate positive and negative signed scores, respectively. The depicted node order does not represent a measured post-injury time course. **(f)** Candidate regulators aligned with descendant expression programs at iP1–iP4. Circle size indicates DRC, and color indicates DRS. **(g)** Regulator scores associated with the modeled endocardial and epicardial branches at iP3. Circle size indicates FBP, and color indicates FBI. These associations do not establish causal control of cell fate. **(h)** EMA distributions of four regulator–target edge modules. One module is broadly represented across inferred network states, whereas an epicardium-enriched module is also represented in smooth muscle.

Using these lineage relationships and terminal population annotations, RegArch constructed a fate map connecting the six observed populations through five inferred internal nodes (iP1–iP5; Fig. 6b). These nodes represent latent regulatory states in the developmental-lineage-informed model, rather than experimentally observed progenitors during regeneration. Accordingly, branch lengths describe the inferred lineage-time scale, not elapsed time after injury.

Inferred regulatory connectivity varied across the reconstructed nodes, with several internal states showing more interactions than terminal populations and endocardium exhibiting relatively high connectivity among observed populations (Fig. 6c). The inferred target coverage of *tbx21* also differed across nodes, with relatively high counts in several internal states and in the macrophage and T-cell populations (Fig. 6c). Regulatory inputs further differed in sign composition: *ugt1b7* showed predominantly positive inferred associations, whereas *her9* had a relatively larger negative component (Fig. 6d). Together, these patterns illustrate heterogeneity in the inferred regulatory organization across lineage-associated cell states.

We next examined individual regulatory associations and candidate differentiation-associated regulators. The inferred *klf2a*-centered interactions, including candidate links to *ugt1b7, fn1b*, and *f3b*, showed different signed scores among iP5, iP3, and endocardium (Fig. 6e). DRC/DRS analysis further identified candidate regulators aligned with descendant expression programs, including elevated *tbx21* support at the immune-associated internal node iP1 (Fig. 6f). Klf2a has a known role in flow-responsive endocardial signaling during zebrafish valve development (*46*), providing biological context for the inferred endocardial regulatory associations.

To examine branch-associated regulatory differences, we analyzed the modeled endocardial–epicardial bifurcation at iP3 (Fig. 6g). FBP/FBI scores preferentially associated *egr1, her6*, and *nkx2*.*5* with the endocardial program, whereas *cebpb, jun*, and *rorc* were more strongly associated with the epicardial program. These differences identify candidate regulatory programs associated with the two cardiac cell populations within the developmental-lineage-informed reconstruction. Independent chromatin profiling has identified regeneration-responsive epicardial regulatory elements enriched for AP-1 motifs (*47*), while the scATAC-seq study used as RegArch input also implicated AP-1 activity in non-cardiomyocyte activation (*45*). These findings provide biological context for the *jun*-associated epicardial pattern, without directly validating its predicted target interactions.

Finally, clustering 5,412 inferred regulator–target interactions identified four edge modules with distinct distributions across the modeled states (Fig. 6h; Fig. S20). Module 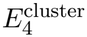 was broadly represented across observed and inferred states, whereas 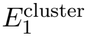 was enriched in epicardium and also represented in smooth muscle cells (EMA = 0.689). Module 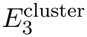 appeared across several cell populations, while 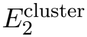 showed little representation in the displayed states. Together with the endocardial–epicardial regulator preferences, these modules reveal both broadly distributed and cell-population-enriched candidate regulatory associations. Thus, the zebrafish application extends RegArch from embryonic differentiation to the analysis of developmental-lineage-associated regulatory heterogeneity in adult tissue sampled after injury.

## Discussion

The main contribution of RegArch is to place differences among terminal gene regulatory networks within a model of their shared lineage history. By combining terminal molecular evidence with signed regulatory-state evolution on a fate map, RegArch estimates state support for regulator–target interactions at unobserved ancestral nodes and relates these estimates to patterns across descendant branches. This focus complements earlier work on lineage-aware cell-state dynamics and ancestral transcriptomic reconstruction (*19, 25, 48*), as well as tree-structured and lineage-aware GRN inference (*22–24*). The specific advance is the explicit inference of signed ancestral regulator–target states, rather than the use of lineage information in GRN analysis itself. This lineage-indexed representation allows candidate regulatory interactions broadly represented across relatives to be distinguished from those preferentially associated with particular branches, providing a common framework for examining regulatory inheritance and divergence.

The evidence for these reconstructed histories comes from two complementary types of analysis. In synthetic datasets with known terminal and ancestral GRNs, RegArch recovered unobserved ancestral states, and correct lineage structure and informative chromatin priors improved recovery. These results establish recoverability under the specified generative assumptions. In *C. elegans*, the available experimental evidence addresses a different question: target-expression signatures predicted using inferred ancestral GRNs together with measured ancestral regulator expression preferentially matched their corresponding ancestral profiles. This provides conditional expression consistency in real data, although the matching alone does not isolate the contribution of variation among inferred ancestral GRNs. Together, the controlled recovery tests and experimental expression comparisons support using the reconstructed networks to investigate lineage-associated regulatory organization, while motivating more direct tests of their node-specific information.

The *C. elegans* analyses illustrate the biological value of this lineage-indexed view. Regulator target coverage, signed support for individual interactions, and network connectivity varied across lineage nodes without following a single uniform pattern. More importantly, edge modules in the EMS subtree exhibited distinct ancestral–descendant distributions. Module 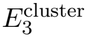was broadly represented at EMS and in both E- and MS-derived states, whereas 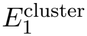 was enriched in the E branch and 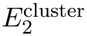 was strongly represented at EMS and in MS descendants but weakly represented in E. Thus, the two branch-enriched modules also differed in their inferred ancestral representation, revealing a richer organization than a simple division into common and daughter-specific interactions. At the level of developmental programs, these patterns are consistent with established roles of ELT-2/ELT-7 in intestinal differentiation and HLH-1/PHA-4 in mesodermal and pharyngeal development (*38, 39, 41, 42, 49*). The resulting modules provide concrete hypotheses about regulatory persistence and branch-associated reorganization, rather than direct evidence of the histories or causal effects of individual edges.

The zebrafish analysis extends this perspective to a different biological setting. In non-cardiomyocytes sampled seven days after cardiac injury, developmental-lineage information organized differences between endocardial and epicardial candidate regulators and identified modules distributed across or enriched in specific cell populations. At the modeled endocardial–epicardial split, *egr1, her6*, and *nkx2*.*5* were preferentially associated with the endocardial program, whereas *cebpb, jun*, and *rorc* were associated with the epicardial program. Independent evidence for AP-1-enriched regulatory elements in regenerating epicardium provides biological context for the *jun*-associated pattern (*47*). The lineage barcodes, however, were established in early embryogenesis and subsequently read out in adult hearts (*43*). The inferred internal nodes therefore do not locate regulatory changes along the post-injury timeline. Unlike time-resolved lineage analyses of regenerative trajectories (*21*), this application uses developmental ancestry as an organizing coordinate for regulatory heterogeneity among cells sampled after injury.

Two extensions could strengthen the interpretation and experimental testing of lineage-resolved regulatory histories. First, uncertainty in barcode-derived lineage relationships (*50*) motivates jointly accounting for lineage topology, branch times, and regulatory-state evolution when evaluating ancestral predictions. Time-scaled lineage inference and probabilistic phylogenetic reconstruction offer methodological starting points for this extension (*51, 52*). Linking lineage recording to temporally resolved transcriptomic and chromatin measurements could provide complementary molecular evidence, as illustrated by multimodal lineage barcoding (*53*). Second, perturbing candidate branch-associated regulators and tracking their descendants could help distinguish functional regulatory effects from model-derived associations. A recent review of single-cell causal modelling emphasizes the importance of interventional evidence and careful consideration of confounding, perturbation efficacy, and context dependence when interpreting regulatory hypotheses (*54*). Single-cell perturbation approaches (*55, 56*) and functional tests of inferred cell-fate regulomes (*7*) provide relevant experimental precedents. Together, these developments could connect model-conditioned ancestral reconstruction to prospective tests of how regulatory programs influence descendant states and cell fates.

## Methods

### Model overview and three inference outputs

RegArch relates terminal molecular measurements to lineage-associated regulatory states on a time-scaled fate map *T* = (*V, ℰ*), with observed terminal nodes *ℒ* ⊂ *V* and latent internal and root nodes. Depending on the dataset, the tree is obtained from a known lineage or estimated from lineage barcodes and terminal cell-state annotations. Terminal RNA profiles supply expression evidence, whereas ATAC, motifs, and peak–gene information, where available, provide candidate regulator–target evidence. The *C. elegans* application combines embryonic expression resources with L2-stage accessibility evidence from distinct developmental stages (*31, 34*). The zebrafish lineage/RNA and chromatin data also originate from different studies (*43, 45*). Chromatin-derived evidence acts as a candidate-interaction prior, not as a direct measurement of ancestral chromatin state.

Three outputs must be distinguished. First, continuous coefficients 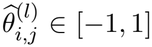 are optimized at observed terminal nodes *l* ∈ *ℒ*. Second, a signed three-state model reconstructs node-specific support for negative, absent, and positive regulatory associations, including at molecularly unobserved ancestors. Third, ancestral continuous coefficient magnitudes are projected separately from terminal coefficients and combined with the reconstructed signs; optimized terminal coefficients are left unchanged. Network topology, edge counts, regulator prioritization, and module profiles use the signed state-support scores, not the projected continuous magnitudes. The corresponding equations and the exact algorithmic steps are given below; full recursive calculations and implementation conventions are in Supplemental Notes 1.2–1.4.

### Construction of the time-scaled cell fate map

For datasets with established cell lineages (as in the *C. elegans* application), RegArch uses the supplied lineage relationships. When lineage barcodes are available, it estimates the time of the most recent common ancestor (MRCA) for each sampled-cell pair. For equal sampling times *t*^sampling^, the inferred pairwise distance is 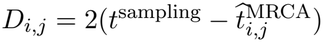. The MRCA estimate maximizes the barcode likelihood integrated over site-specific mutation rates:

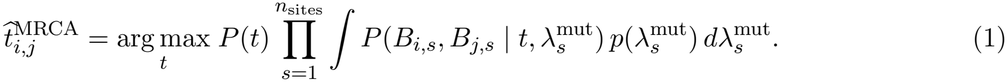

The implementation assumes independent barcode sites, a uniform MRCA time prior, and a Gamma prior on each site’s mutation rate.

RegArch applies UPGMA (*57*) to the sampled-cell distance matrix, annotates ancestral nodes by their descendant terminal cell types, estimates separation times for terminal-cell-type pairs, and constructs a cell-type fate map from the resulting distance matrix. Related tools address distinct tasks: Cassiopeia, LAML, and VINE infer cell-lineage phylogenies from barcode data (*51, 52, 58*), whereas QFM and Carta infer progenitor hierarchies or differentiation maps from lineage information (*48, 59*). FateScape integrates paired lineage barcodes and transcriptomic profiles to reconstruct cell-division topology and quantify lineage-depth-resolved phenotypic patterns (*60*). These methods provide context for fate-map construction but are not the specific algorithm implemented in RegArch. The inferred branch lengths specify the lineage-time scale used in downstream regulatory-state transitions; they are not automatically absolute calendar times or times since tissue injury. The mutation likelihood, rate integration, cell-type distance algorithm, alternative input conditions, and fate-map benchmark are given in Supplemental Note 1.2.

### Inference of dynamic GRNs along the fate map

Given a time-scaled cell fate map, RegArch integrates gene-expression evidence, chromatin-derived regulatory evidence, and a lineage model of regulatory-state evolution to infer lineage conditioned regulatory states and construct node-specific GRN representations. Let the fate map be represented as a rooted tree *T* = (*V, ℰ*), where *V* denotes the set of fate map nodes and *ℰ* denotes the set of directed parent–child branches. The subset *ℒ* ⊂ *V* contains the observed terminal cell states for which transcriptomic and chromatin accessibility information is available. The remaining internal nodes and the root represent latent ancestral nodes for which direct molecular measurements are not used in GRN inference.

RegArch distinguishes three related but conceptually different model quantities. First, for regulator 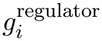, target gene 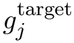, and observed terminal node 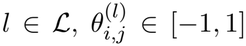 denotes a continuous regulatory coefficient estimated from the terminal molecular data. Its sign represents a positive or negative conditional regulatory association, and its absolute value represents the corresponding coefficient magnitude on the normalized scale of the working model. Second, for every fate map node *v* ∈ *V*, 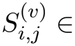 denotes a latent regulatory state, where −1, 0, and +1 correspond to a negative regulatory association, absence of an interaction, and a positive regulatory association, respectively. Third, after regulatory-state inference, RegArch constructs lineage-projected signed effective regulatory coefficients for latent ancestral nodes by combining the inferred regulatory mode with coefficient magnitudes propagated from the optimized terminal coefficients.

The inference procedure consists of three steps. In Step 1, continuous regulatory coefficients are estimated for the observed terminal states by optimizing a composite objective that integrates RNA expression, chromatin-derived regulatory evidence, and lineage compatibility. In Step 2, the optimized terminal coefficients are converted into evidence over the three regulatory states, and exact sum-product inference under the tree structured lineage-evidence model is used to obtain lineage conditioned state marginals for terminal, internal, and root nodes. In Step 3, terminal coefficient magnitudes are projected toward the root using branch-specific weights derived from the joint regulatory-state marginals. The optimized coefficients from Step 1 are retained unchanged at observed terminal nodes. At latent internal and root nodes, the regulatory mode inferred in Step 2 is combined with the coefficient magnitude reconstructed in Step 3.

#### Step 1: Estimating regulatory coefficients for terminal cell states

Let

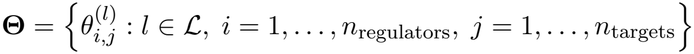

denote the collection of continuous regulator–target coefficients across the observed terminal states. RegArch estimates these coefficients by maximizing the weighted composite objective

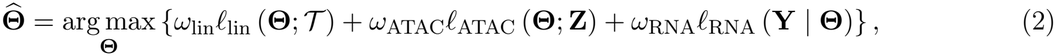

subject to 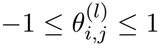. Here, *ℓ*_RNA_ measures the consistency between regulator and target expression, *ℓ*_ATAC_ incorporates chromatin-derived evidence for regulator–target interactions, and *ℓ*_lin_ quantifies the compatibility of the terminal regulatory-state evidence with its evolution along the fate map. The weights *ω*_RNA_, *ω*_ATAC_, and *ω*_lin_ control the relative contributions of the three components. The values used in individual analyses are reported with the corresponding model configurations.

#### Expression likelihood

For each observed terminal node *l*, regulator and target expression values are standardized within that terminal cell population before the expression likelihood is evaluated. Let 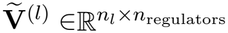 denote the standardized expression matrix of the regulatory genes and 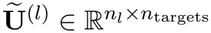 denote the standardized expression matrix of the target genes, where *n*_*l*_ is the number of cells assigned to terminal state *l*. For target gene *j*, RegArch uses the linear Gaussian working model

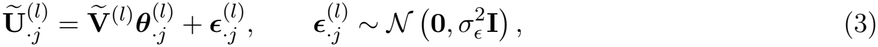

where 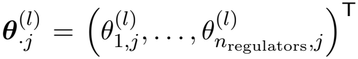. Up to a constant scaling factor absorbed into *ω* _RNA_ , the corresponding log-likelihood is

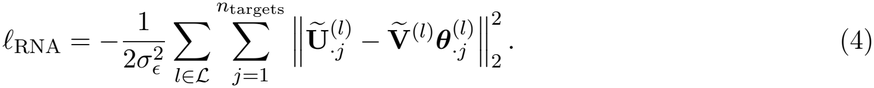

The coefficients estimated from Equation (3) are effective conditional-association coefficients under the RegArch working model.

#### Chromatin-derived regulatory evidence

For regulator *i*, target *j*, and terminal node *l*, let 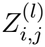 denote a chromatin-derived regulator–target evidence score. Define

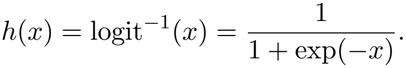

RegArch transforms the chromatin-derived evidence into an edge-presence prior probability

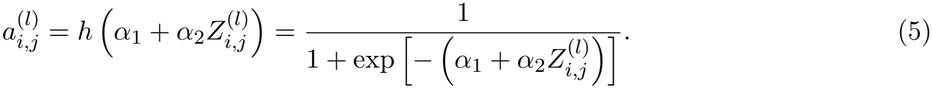

Larger chromatin-derived evidence therefore increases prior support for the presence of the corresponding regulator–target interaction. The construction of 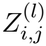 from chromatin accessibility and associated regulatory information is dataset dependent and is described in the corresponding data-processing procedures.

Because 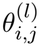 is a continuous optimization variable, RegArch does not use the discontinuous indicator 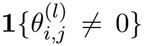 during optimization. Instead, its magnitude is transformed into the differentiable soft edge-presence score

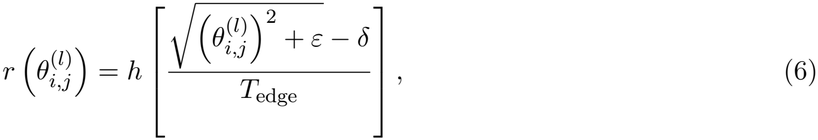

where *δ* is the approximate coefficient magnitude at which an interaction changes from predominantly absent to predominantly present, *T*_edge_ *>* 0 controls the smoothness of this transition, and *ε >* 0 is a small numerical constant.

The chromatin-derived contribution to the composite objective is

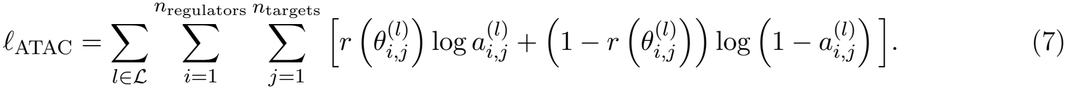

Equation (7) is an expected log-prior compatibility term. It rewards coefficient magnitudes whose soft edge-presence scores favor the edge state supported by the chromatin-derived prior. It is not a soft-label calibration loss that requires 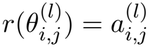.

#### Mapping continuous coefficients to regulatory-state evidence

The continuous coefficient at each observed terminal node is mapped to a normalized evidence vector over the three regulatory states. This mapping provides the interface between terminal coefficient optimization and the discrete lineage model while avoiding a hard threshold on either edge presence or regulatory mode.

For regulator *i*, target *j*, and terminal node *l*, define the soft positive-mode score

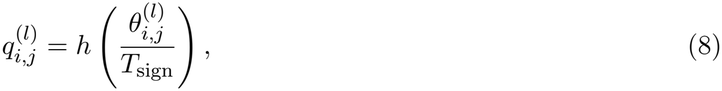

where *T*_sign_ *>* 0 controls how sharply the sign of the continuous coefficient is resolved. Together with the soft edge-presence score 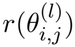, this gives the three-state evidence vector

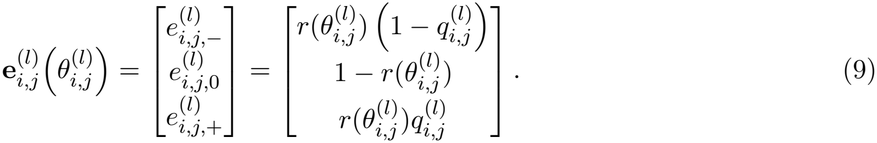

The three components quantify the relative evidence supplied by the terminal coefficient for the negative, absent, and positive regulatory states, respectively, and satisfy 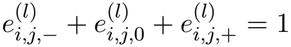. For compact notation, 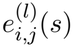 denotes the component of 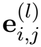 associated with *s* ∈ {−1, 0, +1}. This formulation allows uncertainty in both edge presence and regulatory mode to propagate through the lineage model.

#### Lineage model of regulatory-state evolution

Conditional on the time-scaled fate map *T* = (*V, ℰ*), RegArch models the latent regulatory state of each regulator–target pair as evolving independently along the tree according to a three-state continuous-time Markov chain. For each node *v* ∈ *V*, 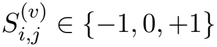. With states ordered as (−1, 0, +1), the infinitesimal generator is

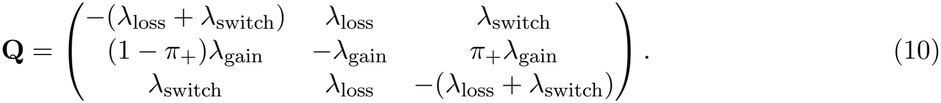

Here, *λ*_gain_ controls the acquisition of previously absent interactions, *λ*_loss_ controls the loss of existing interactions, and *λ*_switch_ controls switching between negative and positive regulatory-association states. Conditional on a gain transition from the absent state, *π*_+_ determines the relative rate at which the gained interaction enters the positive rather than the negative state. In the current implementation, these quantities are treated as fixed model hyperparameters during coefficient optimization.

For a directed branch (*u, v*) ∈ *ℰ* with lineage-time length Δ*t*_*u,v*_, the state-transition matrix is

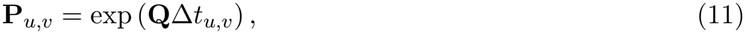

with

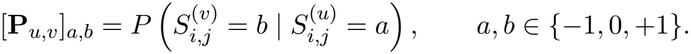

Thus, branch length determines the amount of regulatory-state evolution permitted between parent and child nodes, whereas **Q** determines the relative rates of regulatory gain, loss, and mode switching.

For each regulator–target pair, the root state is assigned a three-state prior. Let *ρ*_*i,j*_ denote the prior probability that the interaction is present at the root. RegArch defines

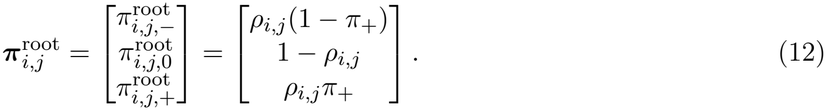

RegArch supports either an informative edge-specific root-presence prior or an edge-agnostic root-presence prior. The choice used in each analysis is specified with the corresponding model configuration.

For a fixed regulator–target pair (*i, j*), let 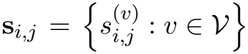 denote a complete assignment of regulatory states to all fate-map nodes. Combining the root prior, branch-specific CTMC transitions, and terminal state-evidence potentials gives the unnormalized lineage weight

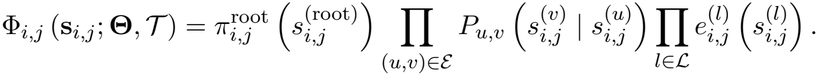

The corresponding lineage evidence score is obtained by summing over all possible regulatory-state assignments:

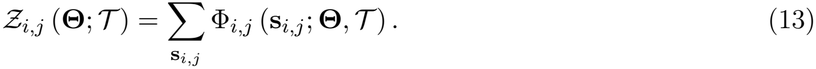

Equation (13) is the partition function of the tree-structured lineage-evidence model after incorporating the terminal state-evidence potentials. Because 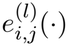 is an evidence potential rather than an explicitly specified emission distribution for the continuous coefficient, *Ƶ*_*i,j*_ is interpreted as a lineage evidence score rather than as a conventional generative marginal likelihood for 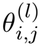.

Under the edge-wise factorization of the lineage model, the lineage contribution to Equation (2) is

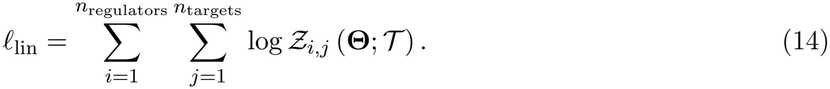

The sum in Equation (13) is evaluated exactly by sum-product message passing on the fate-map tree, independently for each regulator–target pair.

#### Step 2: Lineage-conditioned reconstruction of regulatory states

Once the terminal coefficients have been optimized, RegArch conditions the tree model on their three-state evidence potentials. For a fixed regulator–target pair, the normalized distribution of node states is

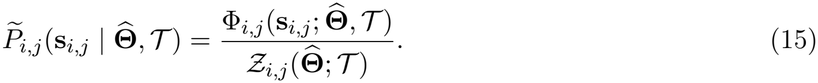

At each terminal, internal, or root node *v*, the model-conditioned three-state marginal is

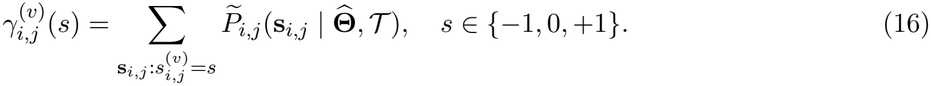

These marginals are computed exactly by upward and downward sum-product messages on the tree, using the tree-likelihood recursion principle established in phylogenetic inference (*61*) (Supplemental Notes 1.3.5– 1.3.6); no direct molecular potential is imposed on unobserved ancestral nodes. The edge-presence support and signed support score are respectively

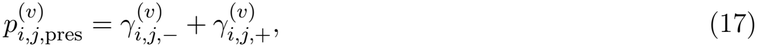

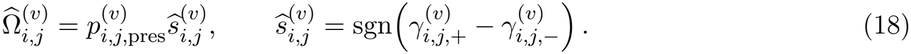

An exactly tied sign is unresolved rather than evidence of edge absence. Sign certainty is recorded separately, and 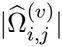 measures edge-presence support when the modal sign is resolved; it is *not* a continuous coefficient magnitude. Full marginal formulae for the three node classes and the sign-certainty convention are in Supplemental Notes 1.3.6–1.3.7.

#### Step 3: Projecting terminal coefficient magnitudes to ancestors

The state-support score does not estimate continuous interaction strength. RegArch therefore projects the magnitudes 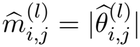 from observed terminal nodes towards the root. For parent *v* and child *c*, the projection weight 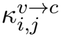 is the joint model-conditioned support that the interaction is present at *both* branch endpoints, computed from their joint state marginal. In particular, this is not the probability that the edge remained present continuously throughout the branch.

For the eligible child set 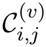 with defined magnitudes and numerically nonzero weights, the postorder update is

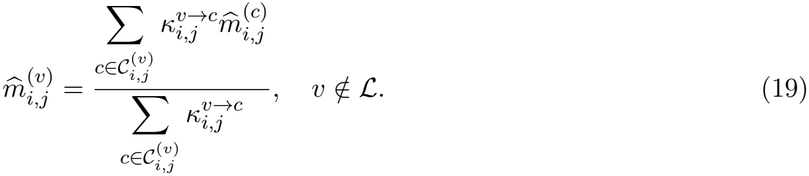

If no eligible child exists, the projected magnitude is undefined, not zero. The signed projected coefficient

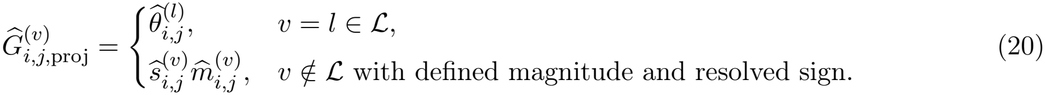

The projected coefficients and the state-support scores remain separate outputs. Coefficients used in analyses that require a resolved signed strength undergo additional, explicitly recorded support and projection-information filters. Parent–child joint marginals, endpoint-change scores, numerical tolerances, sign-discordance handling, and coefficient-retention rules are detailed in Supplemental Note 1.3.10.

### Simulation and evaluation on synthetic single-cell datasets

To evaluate RegArch in a setting where the regulatory states of both observed and unobserved lineage nodes are known, we developed a controlled lineage-resolved multi-omic simulation framework. Each simulation contains a time-scaled fate map and a complete signed ground-truth GRN at every node of the map. In contrast, molecular observations are generated only for the terminal states. Thus, terminal states represent destructive single-cell measurements, whereas the regulatory states of internal and root nodes remain unobserved during inference and are retained only as ground truth for evaluation.

For each regulator–target pair, the ground-truth regulatory state takes one of three values, corresponding to negative regulation, absence of an interaction, or positive regulation. Starting from a sparsely generated root GRN, these states are propagated along the fate map using a signed three-state continuous-time Markov chain. The simulation therefore generates a complete lineage history containing regulatory gains, losses, persistence, and sign switches. Continuous edge magnitudes are generated separately from the discrete regulatory states and are allowed to vary along the lineage. Self-regulatory interactions are excluded when a gene occurs in both the regulator and target sets.

For every terminal state, the simulator generates two molecular observation layers from the corresponding ground-truth GRN. First, peak-level cis-regulatory structure, transcription-factor motif evidence, and chromatin accessibility are simulated to construct scATAC-seq-like observations and ATAC-derived regulator–target prior scores. Second, scRNA-seq-like counts are generated from the node-specific GRN using a custom GRN-driven expression model that includes regulator-level feedback, cell-to-cell variation, negative-binomial count sampling, and expression-dependent dropout. No molecular observations from internal or root nodes are supplied to RegArch.

All benchmarked methods receive the same underlying terminal molecular observations wherever their input requirements permit. RNA-only methods use the common terminal RNA data, whereas multi-omic methods use the same RNA, ATAC, motif, and peak–gene-link information. Method-specific files are used only to adapt these common inputs to the required software formats, and no method receives the ground-truth regulator–target edge table as input. Detailed simulation procedures and parameters are provided in **Supplemental Note 1.4.1**.

The primary RegArch benchmark uses the signed-CTMC lineage model described above. In the matched lineage-transition setting, the CTMC gain, loss, sign-switch, positive-gain, and branch-length parameters supplied to RegArch are the same as those used to generate the ground-truth regulatory-state histories. These quantities are treated as fixed inference hyperparameters and are not estimated from the simulated RNA or ATAC observations.

For terminal states, RegArch and the comparison methods are evaluated on the same non-self regulator–target universe. A ground-truth edge is defined by a non-zero simulated regulatory interaction, and its regulatory sign is defined by the corresponding simulated positive or negative state. For RegArch, edges are ranked by 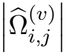, and their inferred regulatory direction is given by 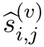. For interactions with a resolved modal sign, the ranking score equals the edge-presence support 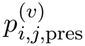.

We evaluate network recovery using AUROC, AUPRC, precision at the true number of regulatory edges (Precision@*K*), and signed precision at *K*. AUROC evaluates discrimination between true edges and non-edges, whereas AUPRC is particularly informative for the sparse regulatory networks used here. Precision@*K* evaluates recovery when the number of selected interactions is fixed to the true edge count, and signed precision further requires the inferred regulatory direction to agree with the ground-truth sign. The random-ranking expectation of AUROC is 0.5, whereas the random expectation of AUPRC depends on the prevalence of true regulatory edges.

Because most existing GRN inference methods generate networks only for observed states, direct method comparisons are performed on terminal nodes. RegArch is additionally evaluated against the known ground-truth GRNs at internal and root nodes to quantify inference of latent ancestral regulatory states. These ancestral-state evaluations assess RegArch itself and are not interpreted as head-to-head comparisons with methods that do not return ancestral networks.

We further perform lineage-structure and chromatin-prior ablations. Lineage ablations compare inference using the correct fate map with inference under perturbed or absent lineage constraints. ATAC-prior analyses vary the coverage and correctness of the chromatin-derived regulatory evidence while holding the underlying ground-truth GRNs and RNA observations fixed. Additional analyses vary lineage complexity, network size, cell number, model parameters, and numerical optimization settings to assess sensitivity and computational scalability.

In addition to the primary GRN-driven RNA simulator, we retain a SERGIO-based simulation procedure as an alternative RNA-expression generation scheme. SERGIO (*62*) generates terminal expression profiles from predefined node-specific GRNs and therefore provides an alternative mapping from ground-truth regulatory networks to observed RNA profiles. This alternative changes the RNA observation model rather than the underlying lineage-resolved regulatory history and is described separately in **Supplemental Notes 1.4.1**.

### Evaluation on experimental datasets

No measured ground-truth ancestral GRNs are available for the *C. elegans* application. Instead, we test conditional expression consistency: for a measured ancestral node *m*, the predicted target profile combines its experimentally measured regulator expression with its RegArch-inferred GRN, 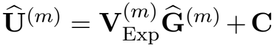. Predicted and measured target-gene high-expression signatures define a pairwise cost matrix. We compare the correct one-to-one node assignment with alternative assignments, enumerating all 6! = 720 for the high-coverage set and using sampled permutations for the larger 15-node set. The procedure tests consistency of *both* measured regulator expression and inferred GRNs with ancestral target profiles; it cannot by itself isolate information supplied by node-specific GRN changes. High-expression thresholds, pairwise matching costs, and permutation sampling are described in Supplemental Notes 1.4.2–1.4.3.

### Identifying regulators associated with cell differentiation

To prioritize regulatory genes associated with lineage differentiation, we consider whether the regulatory program inferred at an ancestral node is aligned with the transcriptional programs expressed in its descendant states. Specifically, we focus on the common differentiation scenario in which an upstream regulator at a parent node positively regulates target genes that become highly expressed after lineage commitment (Fig. S3a; Supplemental Table 3).

For topology- and support-based analyses and their associated network visualizations, we use the thresholded signed regulatory-state support score

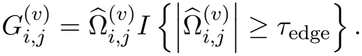

Here, 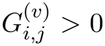 and 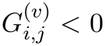 denote retained positive and negative interactions, respectively, whereas 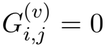denotes an interaction not retained in this signed representation. For a retained interaction, 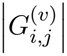represents edge-presence support rather than a continuous coefficient magnitude.

Regulatory-edge counts, DRC, DRS, FBP, FBI, and the binary edge profiles used for module analysis are calculated from this state-support representation. In these analyses, 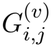 is a local shorthand for the thresholded state-support score, not for 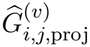 or 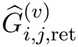. The additional sign-certainty and projection-information thresholds used for coefficient retention do not enter these calculations.

Consider an ancestral node par(*l*_1_, *l*_2_) with daughter states *l*_1_ and *l*_2_. Let *H* denote the set of target genes that are highly expressed in at least one of the two daughter states. For regulatory gene 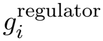, we define two complementary quantities: Differentiation Regulation Coverage (DRC) and Differentiation Regulation Support (DRS),

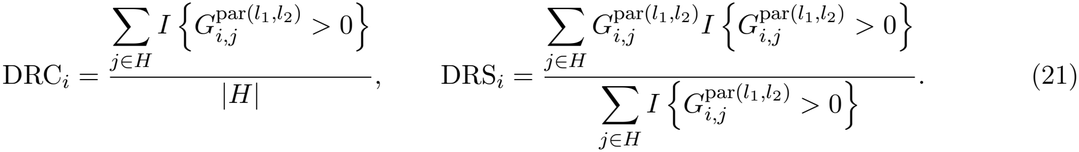

Here, *I*{*·*} is the indicator function and |*H*| is the number of target genes in the descendant high-expression program.

DRC measures the breadth of the inferred positive regulatory program. Its numerator is the number of highly expressed descendant target genes that receive a retained positive interaction from regulator *i*, whereas its denominator is the total number of genes in *H*. Thus, 0 *≤* DRC_*i*_ *≤* 1, and a larger DRC indicates that the regulator is positively connected to a larger fraction of the descendant high-expression program.

DRS complements this coverage measure by summarizing the regulatory scores of those positive interactions. Conditional on regulator *i* having at least one positive interaction with a target in *H*, DRS is the mean 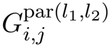 across these positively connected targets. A larger DRS therefore indicates that the regulator’s positive connections to the descendant transcriptional program receive stronger support from the inferred GRN. If no positive interaction is retained for regulator *i* within *H*, DRS is set to zero.

DRC and DRS therefore characterize different aspects of the same inferred regulatory pattern: DRC quantifies how broadly a regulator covers the descendant high-expression program, whereas DRS quantifies the average support of its positive interactions with that program. Regulators with high values of both metrics are prioritized as differentiation-associated regulatory candidates.

### Identifying branch-biased regulators at commitment bifurcations

Differentiation-associated regulators can act broadly across both daughter lineages of a commitment event. We therefore separately ask whether an ancestral regulator shows an asymmetric regulatory pattern that preferentially aligns with one daughter fate over the other. To quantify this branch-specific regulatory asymmetry, we define Fate Bias Preference (FBP) and Fate Bias Index (FBI) for each regulator at a bifurcation (Fig. S3b; Supplemental Table 4).

Consider an ancestral node par(*l*_1_, *l*_2_) with two daughter states *l*_1_ and *l*_2_. Let 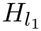 denote the set of target genes that are highly expressed in daughter state *l*_1_ but not in *l*_2_, and let 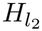 denote the corresponding set of genes that are highly expressed in *l*_2_ but not in *l*_1_. Thus, 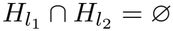, and the two sets represent daughter-specific transcriptional programs.

For a regulatory gene 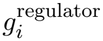 at the parent node, branch preference toward daughter state *l*_1_ is defined as

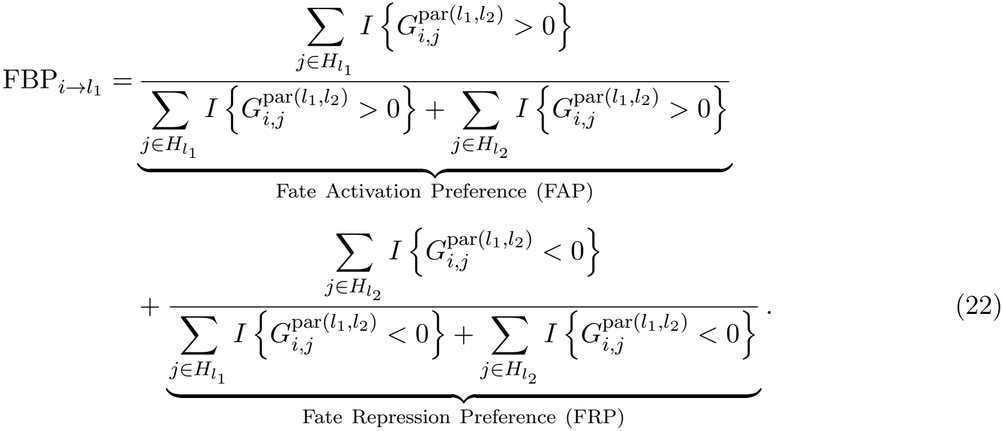

The first component, Fate Activation Preference (FAP), measures the fraction of the regulator’s positive interactions with the two daughter-specific gene sets that are directed toward the *l*_1_ program. A value greater than 0.5 therefore indicates that positive regulation is preferentially concentrated on genes characteristic of daughter *l*_1_.

The second component, Fate Repression Preference (FRP), measures the fraction of negative interactions with the two daughter-specific programs that are directed toward 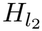. For a regulator biased toward *l*_1_, such negative regulation is consistent with repression of the alternative daughter program. Thus, FBP combines two complementary signatures of branch preference: activation of the *l*_1_-specific program and repression of the alternative *l*_2_-specific program. When a denominator in either FAP or FRP is zero because no qualifying positive or negative interaction is present, the corresponding component is set to zero.

Because each component lies between 0 and 1, 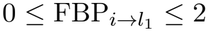. Values above 1 indicate that the combined signed-interaction pattern is more consistent with daughter *l*_1_ than with the alternative branch.

FBP considers the numbers and signs of inferred regulatory interactions but does not distinguish whether the positive interactions receive low or high regulatory scores. We therefore additionally define the Fate Bias Index (FBI),

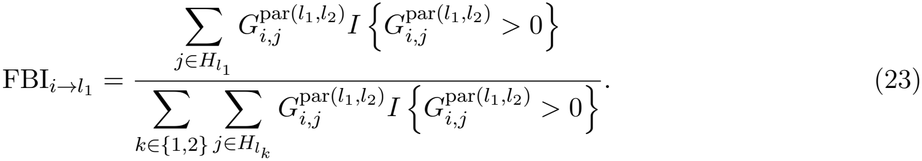

FBI measures the fraction of the regulator’s total positive regulatory score across the two daughter-specific transcriptional programs that is assigned to the *l*_1_ program. Thus, 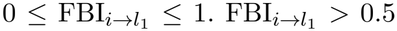 indicates that the positive regulatory support is preferentially concentrated on daughter *l*_1_. When no positive interaction is present in either daughter-specific gene set, FBI is set to zero.

A regulator satisfying 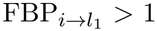 and 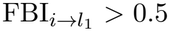 is prioritized as a branch-biased regulatory candidate associated with daughter state *l*_1_. Bias toward *l*_2_ is evaluated analogously by interchanging the daughter labels.

These metrics describe asymmetric regulatory organization inferred at a lineage bifurcation. They do not by themselves establish that a regulator causally determines daughter-cell fate; rather, they identify regulators whose inferred signed interaction patterns are preferentially aligned with one daughter-specific transcriptional program.

### Identifying constitutive and lineage-specific regulatory modules

Beyond prioritizing individual regulators, RegArch is used to characterize how individual regulator–target interactions are distributed across the fate map. We distinguish regulatory interactions that are broadly retained across related lineage states from those that are restricted to particular branches or individual nodes. To do so, we represent every candidate regulatory interaction by its presence pattern across the lineage-resolved GRNs and group interactions with similar patterns into regulatory modules (Fig. S3c; Supplemental Table 5).

Using the thresholded signed state-support scores defined above, the retained regulatory-edge set at fate-map node *v* is

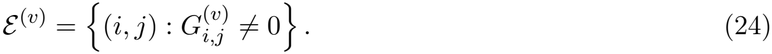

For each candidate regulator–target interaction *e* = (*i, j*), we then construct a binary lineage profile

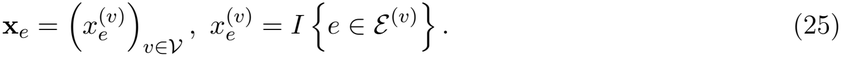

Thus, 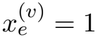 indicates that interaction *e* is retained in the inferred GRN at node *v*, whereas 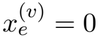 indicates that it is not retained. This representation deliberately focuses on the lineage distribution of an interaction rather than on the magnitude of its regulatory score.

We apply Fuzzy C-Means (FCM) clustering (*63*) to the collection of edge profiles {**x**_*e*_} , thereby grouping regulator–target interactions that exhibit similar presence patterns across the fate map. For *K* edge clusters, 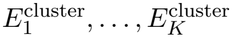, FCM assigns each regulatory interaction *e* a membership value *M*_*e,k*_ ∈ [0, 1] for every cluster *k*. These graded memberships allow an interaction to show partial similarity to more than one lineage pattern rather than forcing all interactions into sharply separated categories.

For downstream module interpretation, an interaction is considered a member of cluster *k* when its membership exceeds a predefined threshold *τ*_mem_:

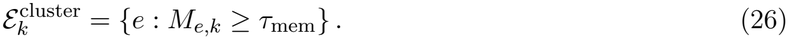

To quantify how extensively a regulatory module is represented at a particular fate-map node, we define the EMA score as

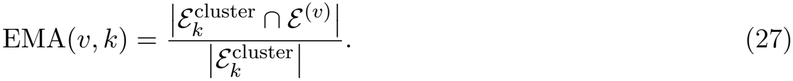

The numerator is the number of interactions assigned to module *k* that are retained in the GRN of node *v*, whereas the denominator is the total number of interactions assigned to that module. Consequently, 0 *≤* EMA(*v, k*) *≤* 1, and a high EMA indicates that a large fraction of the module’s regulatory interactions is represented at that lineage node.

The pattern of EMA values across the fate map is then used to characterize the lineage distribution of each regulatory module. Modules with consistently high EMA across related ancestral and descendant nodes are interpreted as constitutive or broadly retained regulatory programs. Modules with high EMA restricted to one lineage branch are interpreted as lineage-associated modules, whereas modules concentrated at a single node or a short lineage interval represent node-specific or transient regulatory programs.

These classifications describe the inferred distribution of regulatory interactions across lineage states. They do not imply that every edge within a module has been experimentally demonstrated to be functional. Instead, they provide an edge-level organization of the lineage-resolved GRNs that can subsequently be compared with known developmental pathways, experimentally supported regulators, and specific regulatory relationships.

### Expression-consistency comparison for regulator prioritization

For the comparison in Fig. 5, we construct a naïve correlation-based terminal network using Pearson regulator–target correlations: associations above 0.3 or below −0.3 are retained with their respective signs, and intermediate values are treated as absent. Internal-node baseline networks are formed by recursively averaging the two daughter networks; this interpolation is not a probabilistic ancestral-GRN reconstruction. The same DRC/DRS prioritization is applied to the baseline and to RegArch. Precision, recall, and false-positive rate are calculated relative to a reference set defined by experimentally measured high regulator expression at the corresponding ancestral node. These scores assess agreement with an *expression-defined reference*, not the accuracy of identifying experimentally proven fate determinants. Exact correlation formulae, reference-set rules, denominator conventions, and calculations are provided in Supplemental Note 1.4.4.

## Supporting information

Supplemental Notes, Supplemental Tabels, Supplemental Figures

## Data availability

All data used in this study are from the public domain. The scATAC-seq data of *C. elegans* is available at the Gene Expression Omnibus (GEO) database under accession number GSE157017. The scRNA-seq data and cell lineage of *C. elegans* is available at GEO database under accession number GSE126954. The fluorescence-based expression resource for *C. elegans*, used only to define the intersection of 34 regulators and 41 targets, is available at https://epic.gs.washington.edu/. The scATAC-seq of zebrafish heart is available at the GEO database under accession number GSE215988. The scRNA-seq and single-cell lineage barcode data of zebrafish heart is available at the GEO database under accession number GSE159032. All datasets are publicly available without restrictions. Source data are provided in this paper.

## Code availability

RegArch code is available on GitHub (https://github.com/yuxiaochen11/RegArch).

## Acknowledgements

National Key R&D Program of China [2021YFA1302500]; Natural Science Foundation of P. R. China [12171494, 12301646]; Key-Area Research and Development Program of Guangzhou, P. R. China [202007030004]; Guangdong Basic and Applied Basic Research Foundation [2024A1515012786, 2023A1515110273, 2023A1515011982].

## Author contributions

J.Z. conceptualized and designed the study. X.Y. and Z.W. developed and implemented the method. X.Y., Z.W., Z.Z., Y.W., and H.W. tested the method and analyzed data. All authors contributed to designing benchmarks and interpreting the results. X.C., X.H., J.Y., and J.Z. supervised the study. X.Y., Z.W., and J.Z. wrote the manuscript, with input and assistance from all authors. All authors read and approved the manuscript.

