## Supplemental Notes, Supplemental Tabels, Supplemental Figures for "Reconstructing regulatory histories of cell fate decisions from single-cell lineage and multi-omics"

#### Supplementary Contents



| | |
|---|---|
| **1. Supplemental Notes** | 2 |
| 1.1 Scope and comparison of related GRN inference tasks | 2 |
| 1.2 Details on the inference of the time-scaled fate map | 2 |
| 1.2.1 Reconstructing the lineage history of individual cells | 2 |
| 1.2.2 Reconstructing the time-scaled fate map | 4 |
| 1.2.3 Benchmarking fate-map reconstruction against QFM | 4 |
| 1.3 Details on the probabilistic lineage model and reconstruction of regulatory states | 5 |
| 1.3.1 Evidence and neutral internal-node potentials | 5 |
| 1.3.2 Shared signed-CTMC transition settings | 5 |
| 1.3.3 Root-prior modes and benchmark construction | 6 |
| 1.3.4 Edge-wise factorization and computation | 6 |
| 1.3.5 Exact upward and downward message passing | 6 |
| 1.3.6 Node-specific regulatory-state marginals | 7 |
| 1.3.7 Modal-sign certainty and output conventions | 8 |
| 1.3.8 Initialization of terminal regulatory coefficients | 8 |
| 1.3.9 Optimization and implementation settings | 10 |
| 1.3.10 Joint branch marginals and coefficient-projection details | 10 |
| 1.4 Details on the validation of RegArch performance | 13 |
| 1.4.1 Synthetic data generation and evaluation | 13 |
| 1.4.2 Conditional expression-consistency evaluation for inferred ancestral GRNs in *C. elegans* | 17 |
| 1.4.3 Expression-profile matching across lower-coverage ancestral nodes | 19 |
| 1.4.4 Correlation-baseline and expression-reference evaluation | 20 |
| 1.5 Supplementary *C. elegans* network analyses | 21 |
| **2. Supplemental Tables (S1–S2)** | 22 |
| **3. Supplemental Figures (S1–S20)** | 30 |
| **Supplementary References** | 56 |

### 1. Supplemental Notes

#### 1.1 Scope and comparison of related GRN inference tasks

The methods summarized in Supplemental Table S1 span distinct inference tasks and observation regimes, as emphasized by recent surveys of multimodal lineage analysis and barcode technologies (*1, 2*). The table serves to identify the *objects* returned by the relevant methods—for example, networks of observed cell states, state-dependent networks along an inferred trajectory, lineage-related terminal networks, reconstructed cell states, or GRNs assigned to unobserved ancestral nodes. This distinction is important because the availability of time information, lineage information, or multiple molecular modalities does not alone determine whether a method estimates ancestral regulatory interactions.

Methods for single-cell GRN reconstruction infer context-specific regulatory relations from expression or additional chromatin-derived evidence; multi-omic frameworks incorporate accessibility, motifs, or cis-regulatory relationships. Developmental trajectory and dynamic-GRN methods provide valuable descriptions of changes among observed cell states. Lineage-aware network methods, including scMTNI, already exploit relationships among related cell types. Lineage-history and fate-map methods reconstruct ancestor–descendant relationships or ancestral cellular states, which is a different inferential target from reconstructing signed regulator–target associations at latent nodes (*3–8*). Earlier tree-regularized GRN methods and regulatory network phylogenetics provide more direct network-level precedents, but use distinct assumptions and observational settings (*9–11*). These neighboring capabilities should not be described as wholly absent from earlier work.

The particular output studied here is a three-state regulator–target association at each fate-map node, estimated conditionally on terminal molecular evidence, the supplied or reconstructed lineage tree, and a specified transition model. In addition to node-specific state support, RegArch reports shared and branch-associated patterns derived from the resulting inferred networks. In the comparisons reported in this study, methods that do not return ancestral GRNs are benchmarked only for their observed terminal-node outputs; synthetic ancestral-node accuracy is reported for RegArch without implying a direct ancestral-node head-to-head comparison. This is a task-level distinction, not a claim that earlier work has never used lineages, multi-omics, or ancestor-state inference. The more detailed algorithmic assumptions appear in Supplemental Notes 1.2–1.4.

#### 1.2 Details on the inference of the time-scaled fate map

**Core objective of generative modeling.** Inferring dynamic GRNs in time requires reconstructing cell lineage history and mapping cell-type evolution. A key challenge is that ancestral cell types are unobservable. To address this, RegArch constructs a time-scaled cell fate map that captures lineage history. The leaf nodes represent sampled cell types, while internal and root nodes denote progenitor cell types. We define these progenitor types based on differentiation potential and commitment timing. The branch length reflects the time required for transitions between parent and descendant cell types.

##### 1.2.1 Reconstructing the lineage history of individual cells

When observed lineage barcodes are the source of the fate map, RegArch first infers pairwise MRCA times and reconstructs a sampled-cell tree. The model treats distinct recording sites as conditionally independent and integrates their mutation rates against Gamma distributions with shape $\alpha_s$ and unit scale. The following expressions give the complete barcode-state likelihood and its closed-form evaluation, which is only summarized in the main Methods. These assumptions concern the barcode recording process, not the subsequent regulatory CTMC. The model is appropriate only to the extent that the recording and rate assumptions are compatible with the experiment.

**Calculate the distance matrix $D$ of sampled cells**. Let $n_{\text{cells}}$ denote the number of sampled cells, $t^{\text{sampling}}$ denote the sampling time, and $t_{i,j}^{\text{MRCA}}$ denote the time interval from the progenitor cell to the most recent common ancestor (MRCA) of cells $C_i$ and $C_j$. The $i,j$-th element of the distance matrix $D$ is defined as $D_{i,j} = 2\left(t^{\text{sampling}} - t_{i,j}^{\text{MRCA}}\right),\ i < j \in \{1, \ldots, n_{\text{cells}}\}$, where the sampling time $t^{\text{sampling}}$ is already known. It follows that our goal is to estimate the $t_{i,j}^{\text{MRCA}}$ with the maximum posteriori probability. We assume that the mutations at different target sites are independent. Then, $\mathrm{argmax}_{t_{i,j}^{\mathrm{MRCA}}} P\left(t_{i,j}^{\mathrm{MRCA}} \mid B_i, B_j\right) = \mathrm{argmax}_{t_{i,j}^{\mathrm{MRCA}}} \prod_{s=1}^{n_{\mathrm{sites}}} P\left(B_{i,s}, B_{j,s} \middle| t_{i,j}^{\mathrm{MRCA}}\right) P\left(t_{i,j}^{\mathrm{MRCA}}\right)$, where $B_i$ and $B_j$ is the lineage barcodes of cells $C_i$ and $C_j$ with $n_{\mathrm{sites}}$ target sites. Based on the description in the **Methods** section of the main text, we have

$$
\begin{aligned}
P\left(t_{i,j}^{\mathrm{MRCA}} \mid B_{i,s}, B_{j,s}\right) \propto{} & \frac{1}{t^{\mathrm{sampling}}} \int \left[Q^{\mathrm{before}} + Q^{\mathrm{after}}\right] \\
& \times \frac{\left(\lambda_s^{\mathrm{mut}}\right)^{\alpha_s - 1} e^{-\lambda_s^{\mathrm{mut}}}}{\Gamma(\alpha_s)} \, \mathrm{d}\lambda_s^{\mathrm{mut}},
\end{aligned}
\tag{S1}
$$

where

$$
Q^{\mathrm{before}} = \left(1 - e^{-\lambda_s^{\mathrm{mut}} t_{i,j}^{\mathrm{MRCA}}}\right) P\left(B_{i,s} = A_{s,J_i}\right) I\{B_{i,s} = B_{j,s}\}, \tag{S2}
$$

$$
Q^{\mathrm{after}} = e^{-\lambda_s^{\mathrm{mut}} t_{i,j}^{\mathrm{MRCA}}} P_{s,C_i} P_{s,C_j}. \tag{S3}
$$

Here, $P_{s,C_i}$ and $P_{s,C_j}$ are the conditional barcode-state probabilities evaluated for the descendant observation intervals. For a non-zero barcode state, the corresponding factor is

$$
\left(1 - e^{-\lambda_s^{\mathrm{mut}} (t^{\mathrm{sampling}} - t_{i,j}^{\mathrm{MRCA}})}\right) P\left(B_{k,s} = A_{s,J_k}\right), \qquad k \in \{i,j\}. \tag{S4}
$$

For a zero barcode state, the corresponding conditional factor is $P_{s,C_k} = \exp(-\lambda_s^{\mathrm{mut}} \Delta t_{i,j})$, where $\Delta t_{i,j} = t^{\mathrm{sampling}} - t_{i,j}^{\mathrm{MRCA}}$. For a nonzero state, it is the post-MRCA mutation probability times the stated mutation frequency. Here 0 denotes the unmutated barcode state and $A_{s,J_k}$ is a particular recorded nonzero state. Thus, both cases of $P_{s,C_k}$ are specified within this supplemental likelihood calculation.

Based on the Gamma formula, i.e., $\int_0^\infty x^{a-1} e^{-bx} \mathrm{d}x = \Gamma(a)/b^a \quad (a > 0, b > 0)$, we can get an analytic expression for the integral over the variable $\lambda_s^{\mathrm{mut}}$ in above equation, that is,

$$
\begin{aligned}
& P\left(t_{i,j}^{\mathrm{MRCA}} \mid B_{i,s}, B_{j,s}\right) \propto I\{B_{i,s} = B_{j,s} = s_1\} \times \left[a_{s_1 J_s} + \left(-a_{s_1 J_s} + a_{s_1 J_s}^2\right) I_1 - 2a_{s_1 J_s}^2 I_2 + a_{s_1 J_s}^2 I_3\right] \\
& + I\{B_{i,s} = B_{j,s} = 0\} \times I_3 + I\{B_{i,s} = s_1, B_{j,s} = s_2\} \times a_{s_1 J_s} a_{s_2 J_s} (I_1 - 2I_2 + I_3) \\
& + I\{B_{i,s} = s_1, B_{j,s} = 0\} \times a_{s_1 J_s} (I_2 - I_3) + I\{B_{i,s} = 0, B_{j,s} = s_2\} \times a_{s_2 J_s} (I_2 - I_3),
\end{aligned}
\tag{S5}
$$

where

$$
\begin{aligned}
a_{s_i J_s} &= P\left(s_i = A_{s,J_s}\right), \\
I_1 &= \left(1 + t_{i,j}^{\mathrm{MRCA}}\right)^{-\alpha_s}, \\
I_2 &= \left(1 + t^{\mathrm{sampling}}\right)^{-\alpha_s}, \\
I_3 &= \left(1 + 2t^{\mathrm{sampling}} - t_{i,j}^{\mathrm{MRCA}}\right)^{-\alpha_s}.
\end{aligned}
\tag{S6}
$$

We use the alternative iterating method to optimize $t_{i,j}^{\mathrm{MRCA}}$ $(i < j \in \{1, \ldots, n_{\mathrm{cells}}\})$ and $\alpha_s$ by maximizing the objective functions $\left\{ P\left(t_{i,j}^{\mathrm{MRCA}} \mid B_{i,s}, B_{j,s}\right) \middle| \, i < j \in \{1, \ldots, n_{\mathrm{cells}}\} \right\}$, which is a function of $t_{i,j}^{\mathrm{MRCA}}$ and $\alpha_s$ (see **Supplemental Table 1** for details). Then, we can get the $t_{i,j}^{\mathrm{MRCA}}$ with the maximum posteriori probability and symmetric cell distance matrix $D = [D_{i,j}]$

**Reconstruct the cell lineage tree using the Unweighted Pair Group Method with Arithmetic Mean (UPGMA) algorithm based on the distance matrix** $D$. The UPGMA algorithm first treats each cell as an individual cluster and iteratively selects the two most similar clusters, $A$ and $B$, corresponding to the smallest distance $d(A, B)$ in the matrix, and merges them into a new cluster $C$. The distance between the new cluster $C$ and any other remaining cluster $X$ is computed as follows,

$$
d(C, X) = \left[\sum\nolimits_{a \in A} d(a, X) + \sum\nolimits_{b \in B} d(b, X)\right] / (|A| + |B|), \tag{S7}
$$

where $|A|$ and $|B|$ represent the sizes of clusters $A$ and $B$, $d(a, X)$ and $d(b, X)$ are the distances from cells $a$, $b$ to cluster $x$, respectively. After the merging step, the distance matrix is updated by removing the distances between merged cells and adding the distance between the new cluster and the other remaining clusters. This process is repeated until all cells or clusters are merged into a single cluster, forming the final cell lineage tree. During each merging step, the merged cells or clusters and their corresponding distances are recorded, ultimately generating a tree structure that reflects the lineage relationships between cells.

The cell lineage tree can depict the cell lineage history of individuals on a time scale. However, the cell lineage tree alone, which only captures the genealogical relationships between individual cells, is insufficient to reveal how regulatory programs are associated with cell-fate transitions. To understand the dynamic process by which regulatory interactions shape cell identity over time, it is necessary to construct a cell fate map–a tree structure built upon the lineage tree–that explicitly encodes the progression and divergence of cell fates.

##### 1.2.2 Reconstructing the time-scaled fate map

The reconstruction process of the cell fate map includes the inference of ancestral cell types, the calculation of the distance matrix between cell types, and the hierarchical clustering of cell types to construct a biologically meaningful hierarchy.

**Annotate the cell types of inferred progenitor cells.** We annotate the cell types of inferred progenitor cells based on their differentiation potential toward descendant leaf nodes. Specifically, the cell type annotation of an internal node $C_i^{\text{progen}}$ in the cell lineage tree is denoted as $\mathcal{A}^{\text{Anno}}(C_i^{\text{progen}})$. By definition, this annotation is determined by the set of cell types corresponding to its descendant leaf nodes, i.e., $\mathcal{A}^{\text{Anno}}(C_i^{\text{progen}}) = \{\bigcup_l T_{i_l} | l = 1, \ldots, n_{\text{leaves}}\}$. where $T_{i_l}$ denotes the cell type of a leaf node $C_{i_l}$ that descends from $C_i^{\text{progen}}$, and $n_{\text{leaves}}$ is the total number of such descendant leaf nodes.

**Calculate the distances matrix $D^{\text{celltype}}$ of sampled cell types.** Let $t_{k,l}^{\text{separating}}$ denotes the separating time of cell type cell types $T_k$ and $T_l$ $(k, l = 1, \ldots, n_{\text{celltypes}})$. The *i,j*-th element of the distance matrix is defined as $D_{k,l}^{\text{celltype}} = t^{\text{sampling}} - t_{k,l}^{\text{separating}},\ k < l \in \{1, \ldots, n_{\text{celltypes}}\}$, where the sampling time $t^{\text{sampling}}$ is already known. It follows that our goal is to calculate the $t_{k,l}^{\text{separating}}$. In the first step, we find internal nodes in the lineage tree whose annotations contain both cell types $T_k$ and $T_l$, i.e., $\left\{ C_i^{\text{progen}} | \{T_k, T_l\} \subseteq \mathcal{A}^{\text{Anno}}(C_i^{\text{progen}}) \right\}$. In the second step, we select the nodes in $\{C_i^{\text{progen}}\}$ under which the cell types $T_k$ and $T_l$ are totally separated. In the third step, we calculate the time of the nodes–identified in the second step–that completely separate cell types $T_k$ and $T_l$ on the lineage tree. This yields the estimated separation time $t_{k,l}^{\text{separating}}$, which is then used to compute the cell type distance $D_{k,l}^{\text{celltype}}$.

**Reconstruct the fate map using the UPGMA algorithm based on the distance matrix $D^{\text{celltype}}$.** Finally, we use the UPGMA algorithm to hierarchically cluster cell types and obtain a cell fate map. The distance between cell types is measured by the time in the cell lineage, so the branch length and depth of the fate map reflect the real time scale.

##### 1.2.3 Benchmarking fate-map reconstruction against QFM

To evaluate the accuracy of fate map reconstruction from synthetic lineage barcodes, we conducted a systematic benchmark comparing RegArch and QFM (*3*), an established time-scaled fate-map reconstruction framework, across different ground-truth developmental topologies. This experiment does not benchmark Carta, whose optimization permits a broader class of differentiation maps including DAGs, or compare with barcode phylogeny algorithms such as VINE (*5, 7*).

**Data generation and setup**

We manually designed three ground-truth cell fate maps containing 7, 11, and 19 nodes, respectively, and used these as input to simulate synthetic lineage data with a simulator named TedSim (*12*). For each fate map, TedSim generated a binary cell lineage tree along with 1024 sampled terminal cells, each labeled by a cell type and a lineage barcode containing 15 mutation sites. The mutation process was governed by a range of pseudotime parameters: $p_a \in \{0.1, 0.2, \ldots, 0.8, 0.9\},\ \text{step size} = 0.1$.

For each combination of map and noise setting, we repeated the simulation with independent random seeds and collected multiple replicates.

**Reconstruction and evaluation** RegArch directly takes the lineage barcodes and cell types as input and reconstructs a time-scaled fate map via Bayesian inference. For comparison, we applied the

QFM pipeline as follows:

- First, a time-scaled phylogenetic tree was reconstructed from the barcodes using the Phylotime algorithm.
- Next, ICE-FASE was applied to convert the phylogenetic tree into a cell-fate map.
- The resulting tree was rescaled such that all root-to-leaf path lengths were normalized to 1.

We evaluated the reconstruction accuracy using the Normalized Path Difference Distance (NPDD) metric, which quantifies the relative difference in path lengths between every pair of shared leaf nodes across two trees

$$\text{NPDD} = \sum\nolimits_{i<j} |d_1(i,j) - d_2(i,j)| / \sum\nolimits_{i<j} \max(d_1(i,j), d_2(i,j)) \tag{S8}$$

where $d_1(i,j)$ and $d_2(i,j)$ denote the root-to-leaf path distances between nodes $i$ and $j$ in the reconstructed and ground-truth trees, respectively. Only leaf pairs shared by both trees were included in the computation.

As shown in Fig. S4, RegArch consistently outperformed QFM across all tree sizes. For ground-truth fate maps with 7, 11, and 19 nodes, the average path difference distance of RegArch reconstructions remained near 0.2, with low variance across replicates. In contrast, QFM reconstructions produced much higher distances, with medians consistently above 0.3. This substantial performance gap underscores the advantage of RegArch in faithfully recovering lineage structures from barcode data.

These results demonstrate that RegArch achieves high-fidelity reconstruction of cell fate maps across varying developmental complexities, providing a reliable basis for downstream GRN inference.

#### 1.3 Details on the probabilistic lineage model and reconstruction of regulatory states

This section details the lineage component of RegArch: the mapping from continuous terminal coefficients to three-state regulatory evidence, the signed CTMC on fate-map branches, exact upward and downward message passing, and the construction of signed regulatory-state support scores. The relationship between these state-support outputs and the continuous coefficient outputs constructed in Step 3 of the main Methods is summarized in Supplemental Note 1.3.7.

Throughout this section, the fate map is denoted by $\mathcal{T} = (\mathcal{V}, \mathcal{E})$, with root node $r$, observed terminal-node set $\mathcal{L} \subset \mathcal{V}$, and directed branches $(u, v) \in \mathcal{E}$. For regulator $i$ and target gene $j$, the latent regulatory state at node $v$ is $S_{i,j}^{(v)} \in \{-1, 0, +1\}$, representing negative regulation, absence of an interaction, and positive regulation, respectively.

##### 1.3.1 Evidence and neutral internal-node potentials

The continuous terminal coefficients, smooth edge-presence mapping, and normalized signed evidence vector are defined in main Equations (3)–(9). The smoothing parameters $T_{\text{edge}}$, $T_{\text{sign}}$, $\delta$, and $\varepsilon$ are numerical/model hyperparameters rather than directly measured biological rates. After optimizing the terminal coefficients, evidence potentials are recomputed from the fitted coefficients; no hard edge threshold enters the sum-product inference. At unobserved internal and root nodes, the local molecular potential is neutral: $e_{i,j}^{(v)}(s) = 1$ for $v \notin \mathcal{L}$.

##### 1.3.2 Shared signed-CTMC transition settings

The signed three-state generator and transition matrices are defined in main Equations (10)–(11). Within an analysis, the same gain, loss, sign-switch, and positive-gain settings are used for all candidate regulator–target pairs. Edge-specific histories can nevertheless have different conditional state support because their terminal evidence differs. The CTMC settings and branch lengths are fixed inference hyperparameters in the present implementation; they are not independently identified from the terminal RNA/ATAC data.

##### 1.3.3 Root-prior modes and benchmark construction

Equation (12) defines the root prior through an edge-presence probability $\rho_{i,j}$. In the informative mode an edge-specific root score is used after restriction to $(0, 1)$; in the edge-agnostic mode $\rho_{i,j} = \rho_0$ for all candidates. In the primary synthetic benchmark, no root chromatin profile is observed. Instead, the informative root score is constructed from the average of terminal ATAC-derived edge priors,

$$\rho_{i,j} = |\mathcal{L}|^{-1} \sum_{l \in \mathcal{L}} a_{i,j}^{(l)}. \tag{S9}$$

This construction should not be interpreted as an independent measurement of root chromatin accessibility.

##### 1.3.4 Edge-wise factorization and computation

The complete lineage weight $\Phi_{i,j}$, its partition function $\mathcal{Z}_{i,j}$, and the lineage objective $\ell_{\text{lin}}$ are defined in main Equations (13)–(14). Under the specified factorization, different candidate regulatory interactions have separate three-state tree models conditional on the shared fate map. Exact tree messages replace an exponential enumeration of all joint regulatory states across the entire candidate network. The upward/downward recursions below specify the actual computations.

##### 1.3.5 Exact upward and downward message passing

After the terminal coefficients have been optimized, RegArch performs sum-product inference on the tree separately for every regulator–target pair. This reconstructs regulatory-state marginals at unobserved internal and root nodes and updates the state marginals at observed terminal nodes using the complete lineage context. All node types therefore have state-support distributions defined under the same lineage-evidence model.

For clarity, the regulator and target indices are omitted temporarily in the derivation below. Let $e_v(s)$ denote the local state-evidence potential at node $v$. For an observed terminal node $l \in \mathcal{L}$, $e_l(s)$ is the three-state potential obtained from the optimized terminal coefficient through Equation (9). For an unobserved internal node or the root, $e_v(s) = 1(v \notin \mathcal{L})$, because no direct terminal molecular observation is assigned to that node.

**Upward propagation of descendant evidence.** Define $U_v(s_v)$ as the total evidence contributed by the subtree rooted at $v$, conditional on node $v$ being in regulatory state $s_v$.

For a terminal node $l$, there are no descendants, and therefore $U_l(s_l) = e_l(s_l)$. For an internal node $v$, let $\text{ch}(v)$ denote its children. The message sent from child $c$ to $v$ is

$$M_{c \to v}(s_v) = \sum_{s_c \in \{-1,0,+1\}} P_{v,c}\,(s_c \mid s_v)\, U_c(s_c), \tag{S10}$$

where $P_{v,c}(s_c \mid s_v) = [\exp(\mathbf{Q}\Delta t_{v,c})]_{s_v,s_c}$. The upward quantity at $v$ is then

$$U_v(s_v) = e_v(s_v) \prod_{c \in \text{ch}(v)} M_{c \to v}(s_v). \tag{S11}$$

For an unobserved internal node, $e_v(s_v) = 1$, so Equation (S11) reduces to

$$U_v(s_v) = \prod_{c \in \text{ch}(v)} M_{c \to v}(s_v). \tag{S12}$$

Thus, $U_v(s_v)$ summarizes all terminal molecular evidence contained in the descendant subtree of node $v$, after propagation through the branch-specific CTMC transitions.

At the root $r$, the lineage evidence score is

$$\mathcal{Z} = \sum_{s_r} \pi^{\text{root}}(s_r) U_r(s_r), \tag{S13}$$

which is equivalent to the explicit state summation in the tree partition function.

**Downward propagation of complementary lineage context.** Upward messages alone summarize only the evidence contained in a node's own descendant subtree. To obtain the posterior regulatory state of every node, RegArch also propagates the complementary information from the rest of the tree downward.

Define $D_v(s_v)$ as the evidence arriving at node $v$ from the portion of the fate map outside the subtree rooted at $v$, conditional on state $s_v$.

At the root, no tree structure exists above the node, so the downward quantity is initialized by the root prior,

$$D_r(s_r) = \pi^{\text{root}}(s_r). \tag{S14}$$

Consider a child $c$ of parent $v$. The information propagated from $v$ to $c$ includes: (i) the downward evidence already received by $v$; (ii) any local evidence assigned to $v$; and (iii) the upward evidence received from all children of $v$ other than $c$. The downward quantity for $c$ is therefore

$$D_c(s_c) = \sum_{s_v} D_v(s_v) e_v(s_v) \prod_{g \in \text{ch}(v), g \neq c} M_{g \to v}(s_v) P_{v,c}(s_c \mid s_v). \tag{S15}$$

Equation (S15) ensures that information originating from sister branches and more distant regions of the fate map can contribute to the posterior state of node $c$, without reusing the evidence already contained within $c$'s own descendant subtree.

##### 1.3.6 Node-specific regulatory-state marginals

Combining the upward and downward quantities gives the complete posterior state marginal at any fate-map node $v$:

$$\gamma_v(s_v) = \frac{D_v(s_v) U_v(s_v)}{\displaystyle\sum_{s'_v} D_v(s'_v) U_v(s'_v)} = \frac{D_v(s_v) e_v(s_v) \displaystyle\prod_{c \in \text{ch}(v)} M_{c \to v}(s_v)}{\displaystyle\sum_{s'_v} D_v(s'_v) e_v(s'_v) \prod_{c \in \text{ch}(v)} M_{c \to v}(s'_v)}. \tag{S16}$$

Although Equation (S16) applies to every node, its interpretation differs for terminal, internal, and root nodes.

**Posterior marginal at an observed terminal node.** For a terminal node $l$, there are no child messages, and the empty product over descendants equals one. Hence

$$\gamma_l(s_l) = \frac{D_l(s_l) e_l(s_l)}{\displaystyle\sum_{s'_l} D_l(s'_l) e_l(s'_l)}. \tag{S17}$$

Thus, the terminal-state posterior combines two sources of information: terminal state evidence ($e_l(s_l)$) and lineage context from the rest of the tree ($D_l(s_l)$).

The first term is derived from the optimized continuous terminal coefficient, which itself was estimated from the joint RNA–ATAC–lineage objective in Step 1. The second term incorporates the root prior, ancestral transitions, sister-branch evidence, and other lineage information propagated through the tree.

**Posterior marginal at an unobserved internal node.** For an internal node $v$, no direct molecular evidence is available and $e_v(s_v) = 1$. Equation (S16) therefore becomes

$$\gamma_v(s_v) = \frac{D_v(s_v) \displaystyle\prod_{c \in \text{ch}(v)} M_{c \to v}(s_v)}{\displaystyle\sum_{s'_v} D_v(s'_v) \prod_{c \in \text{ch}(v)} M_{c \to v}(s'_v)}. \tag{S18}$$

The two factors have complementary interpretations. The product $\prod_{c \in \text{ch}(v)} M_{c \to v}(s_v)$ summarizes the molecular evidence observed in all terminal descendants of $v$, propagated upward through the corresponding lineage transitions. In contrast, $D_v(s_v)$ summarizes information from outside the descendant subtree of $v$, including its ancestors, the root prior, and sister or more distant branches.

**Posterior marginal at the root.** For the root $r$, $D_r(s_r) = \pi^{\mathrm{root}}(s_r)$ and $e_r(s_r) = 1$. Its posterior therefore reduces to

$$\gamma_r(s_r) = \frac{\pi^{\mathrm{root}}(s_r) \prod\limits_{c \in \mathrm{ch}(r)} M_{c \to r}(s_r)}{\sum\limits_{s'_r} \pi^{\mathrm{root}}(s'_r) \prod\limits_{c \in \mathrm{ch}(r)} M_{c \to r}(s'_r)}. \tag{S19}$$

Thus, the root posterior is determined by the root-state prior together with the combined regulatory evidence propagated from all observed terminal states through the complete fate map.

**Relationship between Step 1 terminal coefficients and Step 2 state marginals.** The terminal coefficient $\widehat{\theta}_{i,j}^{(l)}$ and the final terminal-state marginal $\boldsymbol{\gamma}_{i,j}^{(l)}$ serve different roles in RegArch.

The coefficient $\widehat{\theta}_{i,j}^{(l)}$ is the continuous parameter obtained by optimizing the weighted RNA–ATAC–lineage objective in Step 1. Because the lineage evidence term is already present in this optimization, it is a lineage-regularized terminal coefficient rather than a molecular-only estimate.

The evidence vector $\mathbf{e}_{i,j}^{(l)}$ is a deterministic transformation of this optimized coefficient and serves as the local terminal factor in the discrete lineage-state model.

Finally, $\boldsymbol{\gamma}_{i,j}^{(l)}$ is the normalized marginal obtained after conditioning the complete tree-structured model on all optimized terminal evidence. It therefore incorporates both the local terminal factor and complementary evidence from the rest of the fate map.

In summary,

$$\widehat{\theta}_{i,j}^{(l)} \longrightarrow \mathbf{e}_{i,j}^{(l)} \longrightarrow \boldsymbol{\gamma}_{i,j}^{(l)} \tag{S20}$$

represents the progression from a continuous terminal coefficient, through a local three-state evidence representation, to the final lineage-conditioned terminal regulatory-state marginal.

For an internal or root node, the first two quantities are absent because no direct terminal molecular measurement is available; its regulatory-state marginal is reconstructed directly through the tree model from the terminal evidence and lineage-transition structure.

##### 1.3.7 Modal-sign certainty and output conventions

The node-specific three-state marginal, edge-presence support, and signed support score are given by main Equations (16), (17), and (18). The modal sign is zero when positive and negative supports are exactly tied; this does *not* imply edge absence. To record the strength of the inferred directional preference conditional on the edge being present, RegArch also saves

$$c_{i,j,\mathrm{sign}}^{(v)} = \begin{cases} \dfrac{|\gamma_{i,j,+}^{(v)} - \gamma_{i,j,-}^{(v)}|}{\gamma_{i,j,+}^{(v)} + \gamma_{i,j,-}^{(v)}}, & p_{i,j,\mathrm{pres}}^{(v)} > 0, \\ 0, & p_{i,j,\mathrm{pres}}^{(v)} = 0. \end{cases} \tag{S21}$$

The three-state marginal, presence support, modal sign, and sign certainty are all retained as separate outputs. Edge ranking and support-based topology use the state-support representation $\widehat{\Omega}_{i,j}^{(v)}$, not a continuous coefficient. The latter is constructed separately by the projection rule in the main Methods and the implementation details of Supplemental Note 1.3.10. In particular, coefficient-specific retention filters do not change posterior state marginals or support-based network summaries.

##### 1.3.8 Initialization of terminal regulatory coefficients

The objective used to estimate the terminal regulatory coefficients combines the RNA, chromatin, and lineage terms and is optimized numerically. RegArch therefore initializes the continuous terminal coefficients from the observed molecular data rather than assigning arbitrary random starting values. The purpose of this initialization is purely numerical: it places the optimizer in a region that is already broadly consistent with the available expression and chromatin evidence. The initialized coefficients are not interpreted as inferred regulatory interactions, and they do not constitute an additional prior in the

RegArch model. The final coefficients are determined by optimization of the complete RNA–ATAC–lineage objective described in the main Methods.

The initialization uses the two molecular modalities for complementary purposes. Gene-expression data provide an initial estimate of both the direction and relative magnitude of the regulator–target association, whereas the chromatin-derived score provides additional information about whether a regulator–target interaction is structurally plausible. These two sources are combined only to construct the starting value of each terminal coefficient.

For target gene $j$ in terminal node $l$, let $\widetilde{\mathbf{V}}^{(l)}$ denote the standardized expression matrix of the candidate regulatory genes and let $\widetilde{\mathbf{U}}_{\cdot j}^{(l)}$ denote the standardized expression vector of target gene $j$. We first obtain an expression-based coefficient vector using ridge regression,

$$\widehat{\boldsymbol{\beta}}_{j}^{(l)} = \left[\left(\widetilde{\mathbf{V}}^{(l)}\right)^{\mathsf{T}} \widetilde{\mathbf{V}}^{(l)} + \mathbf{I}\right]^{-1} \left(\widetilde{\mathbf{V}}^{(l)}\right)^{\mathsf{T}} \widetilde{\mathbf{U}}_{\cdot j}^{(l)}. \tag{S22}$$

Because the absolute scale of the ridge coefficients can vary across target genes and terminal states, the coefficients are rescaled by the largest absolute coefficient for the same target and terminal node,

$$\widetilde{\beta}_{i,j}^{(l)} = \frac{\widehat{\beta}_{i,j}^{(l)}}{\max_k \left|\widehat{\beta}_{k,j}^{(l)}\right|}, \tag{S23}$$

whenever the denominator is non-zero. Thus, $|\widetilde{\beta}_{i,j}^{(l)}| \leq 1$, while the sign of $\widetilde{\beta}_{i,j}^{(l)}$ preserves the direction of the expression-based association.

Let $Z_{i,j}^{(l)}$ denote the regulator–target score supplied by the chromatin-prior input for regulator $i$, target $j$, and terminal node $l$. The starting magnitude of the continuous regulatory coefficient is constructed by combining the chromatin-derived score with the magnitude of the normalized ridge coefficient,

$$m_{i,j}^{(l)} = \text{clip}\left[w_{\text{ATAC}}^{\text{init}} \left|Z_{i,j}^{(l)}\right| + w_{\text{RNA}}^{\text{init}} \left|\widetilde{\beta}_{i,j}^{(l)}\right|, 0, 1\right], \tag{S24}$$

where the current implementation uses $w_{\text{ATAC}}^{\text{init}} = 0.7, w_{\text{RNA}}^{\text{init}} = 0.3$. The chromatin-derived component therefore contributes more strongly to the initial distance of the coefficient from zero, whereas the expression-based component provides complementary information about the observed regulator–target association. The clipping operation ensures that the initial magnitude remains within the admissible coefficient range.

These values are numerical initialization weights. They are not the objective-function weights $\omega_{\text{ATAC}}$ and $\omega_{\text{RNA}}$ used in the final RegArch inference, nor are they estimates of the relative biological importance of chromatin accessibility and gene expression. Their role is only to construct a deterministic, data-informed starting point for optimization.

Chromatin-derived evidence does not by itself determine whether an interaction is positive or negative. The initial regulatory sign is therefore taken from the expression-based ridge coefficient,

$$s_{i,j}^{(l),\text{init}} = \begin{cases} -1, & \widetilde{\beta}_{i,j}^{(l)} < 0, \\ +1, & \widetilde{\beta}_{i,j}^{(l)} \geq 0. \end{cases} \tag{S25}$$

The initial continuous coefficient is then

$$\theta_{i,j}^{(l),\text{init}} = m_{i,j}^{(l)} s_{i,j}^{(l),\text{init}}. \tag{S26}$$

This data-informed initialization is used instead of a random starting value to avoid beginning optimization from regulatory configurations that are arbitrarily inconsistent with both the expression and chromatin evidence. This consideration is particularly relevant because the complete RNA–ATAC–lineage objective is nonlinear, so the starting point can affect numerical convergence. Nevertheless, the initialization itself is not treated as a regulatory estimate: after initialization, all admissible terminal coefficients are optimized under the complete RegArch objective and are free to move away from their starting values.

When a target gene is also included in the regulator set, the corresponding self-regulatory coefficient is fixed to zero at initialization and remains fixed at zero throughout optimization. This prevents the target’s own expression from generating a trivial self-predictive regulatory interaction.

##### 1.3.9 Optimization and implementation settings

For each target gene, all terminal-node regulator coefficients are optimized jointly under the weighted objective described in the main Methods. Each coefficient is constrained to $-1 \le \theta_{i,j}^{(l)} \le 1$. For the signed-CTMC implementation, the default soft-state parameters are

$$\delta = 0.1, \qquad T_{\text{edge}} = 0.03, \qquad T_{\text{sign}} = 0.05. \tag{S27}$$

The implementation-level fallback CTMC parameters are

$$\lambda_{\text{gain}} = 0.015, \qquad \lambda_{\text{loss}} = 0.45, \qquad \lambda_{\text{switch}} = 0.04, \qquad \pi_{+} = 0.60. \tag{S28}$$

These values can be overridden by an analysis-specific configuration.

The default objective-component weights in the core implementation are

$$\omega_{\text{lin}} = \omega_{\text{ATAC}} = \omega_{\text{RNA}} = 1. \tag{S29}$$

For the primary synthetic benchmark, the benchmark runner used

$$\omega_{\text{lin}} = 0.5, \qquad \omega_{\text{ATAC}} = 1, \qquad \omega_{\text{RNA}} = 1, \tag{S30}$$

unless otherwise specified.

Importantly, the primary matched-model synthetic benchmark supplies RegArch with the same signed-CTMC gain, loss, sign-switch, and positive-gain parameters used to generate the underlying regulatory-state histories. For the retained lineage-signal simulations described in Supplemental Note 1.4.1, these values are

$$\lambda_{\text{gain}} = 0.06, \qquad \lambda_{\text{loss}} = 0.70, \qquad \lambda_{\text{switch}} = 0.08, \qquad \pi_{+} = 0.60. \tag{S31}$$

These transition parameters are treated as fixed inference hyperparameters in that benchmark and are not re-estimated from the simulated RNA or ATAC observations.

Analysis-specific CTMC parameters, root-prior settings, and objective weights for experimental datasets are recorded with the corresponding run configuration and should be interpreted as model hyperparameters rather than as independently estimated biological transition rates.

##### 1.3.10 Joint branch marginals and coefficient-projection details

Step 2 determines lineage-conditioned regulatory states, edge-presence support, and regulatory modes, but the three-state marginal does not by itself provide the magnitude of a continuous regulatory coefficient. RegArch therefore reconstructs ancestral coefficient magnitudes separately from the continuous coefficients estimated at the observed terminal nodes.

For every observed terminal node $l \in \mathcal{L}$, define $\widehat{m}_{i,j}^{(l)} = \left| \widehat{\theta}_{i,j}^{(l)} \right|$. Only coefficient magnitude is projected upward because the lineage-conditioned regulatory mode is represented separately by $\widehat{s}_{i,j}^{(v)}$. This separation prevents positive and negative terminal coefficients from cancelling when their difference reflects an inferred regulatory-mode change rather than weak interaction magnitude.

To quantify how strongly the coefficient magnitude assigned to a child node should inform that of its parent, RegArch uses the joint regulatory-state marginal at the two endpoints of each parent–child branch. For branch $v \to c$, define

$$\xi_{i,j}^{v \to c}(a, b) = P_{\widetilde{P}_{i,j}} \left( S_{i,j}^{(v)} = a, S_{i,j}^{(c)} = b \mid \widehat{\boldsymbol{\Theta}}, \mathcal{T} \right), \qquad a, b \in \{-1, 0, +1\}, \tag{S32}$$

where the probability is taken under the normalized lineage-evidence distribution in Equation (15).

The joint marginal in Equation (S32) is computed from the same upward and downward messages used in Step 2. Define the child-subtree contribution

$$L_{i,j}^{(c)}(b) = e_{i,j}^{(c)}(b) \prod_{h \in \text{ch}(c)} M_{i,j;h \to c}(b), \tag{S33}$$

with the product over an empty child set defined as one. The corresponding upward message is

$$M_{i,j;c\to v}(a) = \sum_{b\in\{-1,0,+1\}} P_{v,c}(b \mid a) L_{i,j}^{(c)}(b). \tag{S34}$$

The parent–child joint marginal can then be evaluated as

$$\xi_{i,j}^{v\to c}(a,b) = \frac{D_{i,j}^{(v)}(a) e_{i,j}^{(v)}(a) \prod\limits_{g\in \mathrm{ch}(v)\setminus\{c\}} M_{i,j;g\to v}(a) P_{v,c}(b \mid a) L_{i,j}^{(c)}(b)}{\sum\limits_{a',b'} D_{i,j}^{(v)}(a') e_{i,j}^{(v)}(a') \prod\limits_{g\in \mathrm{ch}(v)\setminus\{c\}} M_{i,j;g\to v}(a') P_{v,c}(b' \mid a') L_{i,j}^{(c)}(b')}. \tag{S35}$$

For the root, $D_{i,j}^{(\mathrm{root})}(a)$ is identified with the root prior $\pi_{i,j}^{\mathrm{root}}(a)$. Calculation of $\xi_{i,j}^{v\to c}$ therefore requires no modification of the CTMC, the optimized terminal coefficients, or the node marginals from Step 2.

The joint non-zero-state support for branch $v \to c$ is

$$\kappa_{i,j}^{v\to c} = \sum_{a\in\{-1,+1\}} \sum_{b\in\{-1,+1\}} \xi_{i,j}^{v\to c}(a,b). \tag{S36}$$

Thus,

$$\kappa_{i,j}^{v\to c} = P_{\widetilde{P}_{i,j}} \left( S_{i,j}^{(v)} \neq 0, S_{i,j}^{(c)} \neq 0 \mid \widehat{\boldsymbol{\Theta}}, \mathcal{T} \right). \tag{S37}$$

This quantity measures joint support for interaction presence at the two branch endpoints. It includes positive-to-positive, negative-to-negative, positive-to-negative, and negative-to-positive state combinations. A supported change in regulatory mode therefore does not, by itself, prevent the coefficient magnitude from informing the ancestral projection.

The quantity $\kappa_{i,j}^{v\to c}$ is an endpoint joint-state support, not the probability that an interaction remained continuously present throughout the entire branch. Branch length influences the coefficient projection indirectly through the CTMC transition matrix $\mathbf{P}_{v,c} = \exp(\mathbf{Q}\Delta t_{v,c})$ used to calculate $\xi_{i,j}^{v\to c}$. No additional branch-length-dependent stochastic model is assumed for the evolution of coefficient magnitude.

The same joint marginal can also be used to quantify support for net regulatory-state changes between the two branch endpoints:

$$\begin{aligned}
p_{i,j,\mathrm{gain}}^{v\to c} &= \sum_{b\in\{-1,+1\}} \xi_{i,j}^{v\to c}(0,b), \\
p_{i,j,\mathrm{loss}}^{v\to c} &= \sum_{a\in\{-1,+1\}} \xi_{i,j}^{v\to c}(a,0), \\
p_{i,j,\mathrm{switch}}^{v\to c} &= \xi_{i,j}^{v\to c}(-1,+1) + \xi_{i,j}^{v\to c}(+1,-1).
\end{aligned} \tag{S38}$$

These quantities represent support for different states at the parent and child endpoints. They do not identify the number or timing of unobserved CTMC transitions occurring within the branch.

Coefficient magnitudes are projected from the terminal nodes toward the root in postorder. Let $\varepsilon_\kappa > 0$ denote a fixed numerical tolerance used only to exclude weights that are indistinguishable from zero at machine precision. For an internal node $v$, define the eligible child set

$$\mathcal{C}_{i,j}^{(v)} = \left\{ c \in \mathrm{ch}(v) : \widehat{m}_{i,j}^{(c)} \text{ is defined and } \kappa_{i,j}^{v\to c} > \varepsilon_\kappa \right\}. \tag{S39}$$

If $\mathcal{C}_{i,j}^{(v)}$ is nonempty, the ancestral coefficient magnitude is defined as Equation (19) of the main Methods Equivalently, $\widehat{m}_{i,j}^{(v)}$ is the unique solution of the local weighted least-squares problem

$$\widehat{m}_{i,j}^{(v)} = \underset{m\geq 0}{\arg\min} \sum_{c\in\mathcal{C}_{i,j}^{(v)}} \kappa_{i,j}^{v\to c} \left( m - \widehat{m}_{i,j}^{(c)} \right)^2. \tag{S40}$$

If $\mathcal{C}_{i,j}^{(v)}$ is empty, the ancestral coefficient magnitude is recorded as undefined rather than being assigned a value of zero. This distinction prevents absence of usable descendant coefficient information from being interpreted as evidence for a zero-strength interaction.

For each internal node, RegArch records the normalized projection information

$$\overline{\mathcal{I}}_{i,j}^{(v)} = \frac{1}{|\mathrm{ch}(v)|} \sum_{c \in \mathcal{C}_{i,j}^{(v)}} \kappa_{i,j}^{v \to c}, \tag{S41}$$

with $\overline{\mathcal{I}}_{i,j}^{(v)} = 0$ when $\mathcal{C}_{i,j}^{(v)}$ is empty. Because $0 \leq \kappa_{i,j}^{v \to c} \leq 1$, $0 \leq \overline{\mathcal{I}}_{i,j}^{(v)} \leq 1$. A small value indicates that the projected magnitude is weakly informed by descendant coefficients, even when the regulatory-state model assigns nonzero support to the interaction at the ancestral node.

Whenever Equation (19) is defined, it is a convex combination of the eligible child coefficient magnitudes. Because $0 \leq \widehat{m}_{i,j}^{(l)} \leq 1$ at every terminal node, the postorder projection preserves $0 \leq \widehat{m}_{i,j}^{(v)} \leq 1$ at every internal node and at the root for which the magnitude is defined.

The lineage-projected coefficient is defined separately for observed terminal nodes and latent ancestral nodes by Equation (20) of the main Methods No signed projected coefficient is assigned at an ancestral node when its magnitude is undefined or its regulatory mode is unresolved. Thus, the optimized terminal coefficient from Step 1 is retained unchanged at an observed terminal node, whereas the coefficient at a latent ancestral node combines the regulatory mode inferred in Step 2 with the magnitude reconstructed in Step 3.

For terminal nodes, RegArch records the sign-concordance indicator $d_{i,j}^{(l)} = \mathbf{1}\left\{\mathrm{sgn}\left(\widehat{\theta}_{i,j}^{(l)}\right) = \widehat{s}_{i,j}^{(l)}\right\}$. A sign-discordant terminal edge is not silently reversed. Its optimized coefficient, state marginal, edge-presence support, and sign certainty remain available as separate outputs, but it is excluded from analyses that require a uniquely supported signed coefficient.

When a sparse and directionally interpretable coefficient matrix is required, RegArch applies separate criteria for edge support, sign certainty, and coefficient information. Let $\tau_{\mathrm{edge}} \in (0, 1)$ denote the edge-presence threshold, $\tau_{\mathrm{sign}} \in (0, 1]$ the minimum conditional sign certainty, and $\tau_{\mathrm{proj}} \in [0, 1]$ the minimum ancestral projection information. Define the coefficient-retention indicator

$$\begin{aligned}
\mathcal{M}_{i,j}^{(v)} = {} & \mathbf{1}\left\{p_{i,j,\mathrm{pres}}^{(v)} \geq \tau_{\mathrm{edge}}\right\} \mathbf{1}\left\{c_{i,j,\mathrm{sign}}^{(v)} \geq \tau_{\mathrm{sign}}\right\} \\
& \times \mathbf{1}\left\{\widehat{s}_{i,j}^{(v)} \neq 0\right\} \\
& \times \begin{cases}
d_{i,j}^{(l)}, & v = l \in \mathcal{L}, \\
\mathbf{1}\left\{\widehat{m}_{i,j}^{(v)} \text{ is defined}\right\} & v \in \mathcal{V} \setminus \mathcal{L}. \\
\quad \times \mathbf{1}\left\{\overline{\mathcal{I}}_{i,j}^{(v)} \geq \tau_{\mathrm{proj}}\right\} &
\end{cases}
\end{aligned} \tag{S42}$$

The retained signed effective regulatory coefficient is defined piecewise as

$$\widehat{G}_{i,j,\mathrm{ret}}^{(v)} = \begin{cases}
\widehat{G}_{i,j,\mathrm{proj}}^{(v)}, & \mathcal{M}_{i,j}^{(v)} = 1, \\
0, & \mathcal{M}_{i,j}^{(v)} = 0.
\end{cases} \tag{S43}$$

This piecewise definition avoids treating an undefined projected coefficient as a numerical zero before the retention rule is applied.

The existing edge-presence threshold used for topology construction is retained as $\tau_{\mathrm{edge}}$. The additional quantities $c_{i,j,\mathrm{sign}}^{(v)}$ and $\overline{\mathcal{I}}_{i,j}^{(v)}$, and their corresponding thresholds, are applied only to analyses that require a signed continuous coefficient. They do not alter the state marginals, edge-presence supports, signed state-support scores, or topology-based network summaries obtained in Step 2.

A zero entry in $\widehat{\mathbf{G}}_{\mathrm{ret}}^{(v)}$ indicates that the interaction was not retained for coefficient-based analysis under Equation (S42). It does not replace or alter the state-inference outputs. Evidence concerning that regulator–target pair remains available through $\boldsymbol{\gamma}_{i,j}^{(v)}$ and $p_{i,j,\mathrm{pres}}^{(v)}$.

The resulting retained coefficient matrices satisfy $\widehat{\mathbf{G}}_{\mathrm{ret}}^{(v)} \in [-1, 1]^{n_{\mathrm{regulators}} \times n_{\mathrm{targets}}}, \ v \in \mathcal{V}$. This is a common bounded numerical range inherited from the constrained terminal optimization and the convex ancestral projection.

#### 1.4 Details on the validation of RegArch performance

##### 1.4.1 Synthetic data generation and evaluation

To evaluate RegArch in a setting with known regulatory ground truth, we designed a controlled lineage-resolved multi-omic simulation framework. The simulator generates (i) a time-scaled fate map, (ii) a complete signed GRN at every node of the fate map, (iii) peak-level cis-regulatory information, and (iv) paired scRNA-seq-like and scATAC-seq-like observations for the terminal states. Complete GRNs at internal and root nodes are retained only as simulation ground truth and are not supplied as molecular observations during RegArch inference. The benchmark therefore mimics destructive single-cell profiling, in which contemporary terminal states are observed while ancestral regulatory states remain latent.

**Time-scaled fate maps.** For each simulation replicate, we generated a rooted binary fate map $\mathcal{T} = (\mathcal{V}, \mathcal{E})$, where $\mathcal{V}$ denotes the set of lineage nodes and $\mathcal{E}$ the directed parent–child branches. The root is denoted by $v_0$, internal ancestral nodes by $P_k$, and observed terminal states by $T_l$. Each branch $(u, v) \in \mathcal{E}$ has a positive lineage-time length $t_{u,v}$.

All terminal leaves in a simulated fate map were contemporaneous and reached a normalized terminal time of $\tau_{\text{leaf}} = 1$, whereas internal branches retained heterogeneous lengths. The retained lineage-signal benchmarks included a four-leaf setting with seven total nodes and a ten-leaf setting with nineteen total nodes. Unless otherwise specified, each condition was generated for multiple independent replicates, and RNA and ATAC observations were paired within each observed terminal state.

For incorrect-fate-map ablations, the relationships among terminal clades were perturbed while retaining identifiable terminal labels so that inferred nodes could be aligned to the corresponding ground-truth states for evaluation.

**Ground-truth regulatory networks.** Let $\mathcal{R}$ denote the set of regulatory genes and $\mathcal{G}$ the set of target genes, with $\mathcal{R} \subseteq \mathcal{G}$. For node $v$, the ground-truth signed GRN is represented by $\mathbf{W}^{(v)} \in \mathbb{R}^{|\mathcal{G}| \times |\mathcal{R}|}$, where $W_{j,i}^{(v)}$ denotes the simulated interaction from regulator $i$ to target $j$. Its discrete regulatory state is

$$A_{j,i}^{(v)} = \operatorname{sign}\left(W_{j,i}^{(v)}\right) \in \{-1, 0, +1\}, \tag{S44}$$

where $-1$, $0$, and $+1$ denote negative regulation, absence of an interaction, and positive regulation, respectively. Self-regulatory interactions were excluded when a regulator was also included in the target set.

At the root $v_0$, candidate non-self regulator–target pairs were sampled with edge density $\rho$. Conditional on the presence of an edge, the sign was sampled as positive with probability $\pi_+$ and negative with probability $1 - \pi_+$. The magnitude of a present root interaction was sampled as

$$\left|W_{j,i}^{(v_0)}\right| = \operatorname{clip}\left(|Z|, w_{\min}, w_{\max}\right), \qquad Z \sim \mathcal{N}\left(\mu_w, \sigma_w^2\right), \tag{S45}$$

and the signed weight was $W_{j,i}^{(v_0)} = A_{j,i}^{(v_0)} \left|W_{j,i}^{(v_0)}\right|$.

Unless otherwise specified, the retained benchmark used

$$\rho = 0.08, \; \pi_+ = 0.60, \; \mu_w = 1.0, \; \sigma_w = 0.25, \; w_{\min} = 0.2, \; w_{\max} = 1.0. \tag{S46}$$

To avoid targets with no simulated regulatory signal, each target was required to receive at least one incoming regulatory interaction.

**Lineage-dependent regulatory evolution.** Starting from the root GRN, discrete regulatory states were propagated along the fate map using the same three-state CTMC state space as in the signed RegArch lineage model. With the states ordered as $(-1, 0, +1)$, the simulation generator was

$$\mathbf{Q}_{\text{sim}} = \begin{pmatrix} -(\lambda_{\text{loss}} + \lambda_{\text{switch}}) & \lambda_{\text{loss}} & \lambda_{\text{switch}} \\ (1 - \pi_+)\lambda_{\text{gain}} & -\lambda_{\text{gain}} & \pi_+ \lambda_{\text{gain}} \\ \lambda_{\text{switch}} & \lambda_{\text{loss}} & -(\lambda_{\text{loss}} + \lambda_{\text{switch}}) \end{pmatrix}. \tag{S47}$$

For branch $(u, v)$ of length $t_{u,v}$,

$$P\left(A_{j,i}^{(v)} = b \mid A_{j,i}^{(u)} = a\right) = \left[\exp\left(\mathbf{Q}_{\text{sim}} t_{u,v}\right)\right]_{a,b}. \tag{S48}$$

Thus, the simulated regulatory history explicitly contains transitions corresponding to edge gain, edge loss, state retention, and direct switching between positive and negative regulation.

For the retained lineage-signal benchmark,

$$\lambda_{\text{gain}} = 0.06,\ \lambda_{\text{loss}} = 0.70,\ \lambda_{\text{switch}} = 0.08,\ \pi_{+} = 0.60. \tag{S49}$$

When an absent edge was gained, a new interaction magnitude was sampled from the same weight distribution used at the root. For an interaction that remained present along a branch, the magnitude was allowed to drift around its parental value with Gaussian perturbation scaled by branch length,

$$\Delta w \sim \mathcal{N}\left(0, \sigma_{\text{drift}}^2 t_{u,v}\right), \tag{S50}$$

with $\sigma_{\text{drift}} = 0.08$, followed by restriction to the allowed weight range. A sign-switch event changed the regulatory direction while retaining the interaction as present.

**Synthetic cis-regulatory structure and chromatin accessibility.** To generate chromatin-derived evidence without directly exposing the ground-truth regulator–target edge table, we simulated a peak-level cis-regulatory layer. Each target gene was assigned one promoter, two or three candidate enhancer regions, and one decoy region. Promoters and enhancers were linked to their target genes, whereas decoy regions were included to introduce background accessibility and occasional false-positive candidate links.

Peak–gene link scores were defined from peak class and genomic distance. Promoter links were assigned maximal link strength, enhancer links decayed with genomic distance according to

$$L_{r,j} = \exp\left(-\frac{d_{r,j}}{75{,}000}\right), \tag{S51}$$

and emitted decoy links received a reduced score proportional to

$$0.1 \exp\left(-\frac{d_{r,j}}{75{,}000}\right). \tag{S52}$$

Decoy peak–gene links were introduced at low probability to provide background regulatory candidates.

For each true regulator–target interaction, one or two non-decoy regions linked to the target were selected as active regulatory regions. Motif evidence was then simulated at the peak–regulator level, with substantially higher motif-hit probability and motif scores for true regulator-associated regions than for background peak–regulator pairs. In the primary configuration, the motif-hit probabilities were 0.85 for true peak–regulator associations and 0.03 for background associations.

scATAC-seq-like observations were generated only for terminal leaves. For terminal state $v$ and peak $r$, the baseline accessibility probability $\phi_{v,r}$ was sampled according to the role of the peak:

$$\phi_{v,r} \sim \begin{cases} \text{Beta}(8, 2), & \text{active regulatory peak,} \\ \text{Beta}(2, 8), & \text{inactive non-decoy peak,} \\ \text{Beta}(1, 12), & \text{decoy peak.} \end{cases} \tag{S53}$$

For cell $c$, an accessibility-depth factor was sampled as

$$d_c \sim \text{LogNormal}\left(0, 0.3^2\right), \tag{S54}$$

and the cell-specific accessibility probability was

$$q_{v,r,c} = 1 - \left(1 - \phi_{v,r}\right)^{d_c}. \tag{S55}$$

Binary accessibility was then sampled as

$$X_{v,r,c}^{\text{ATAC}} \sim \text{Bernoulli}\left(q_{v,r,c}\right). \tag{S56}$$

No internal or root chromatin observations were generated.

**Primary GRN-driven scRNA-seq simulation.** scRNA-seq-like observations were also generated only for terminal leaves. The primary RNA simulator was designed to generate expression from the node-specific ground-truth GRN while introducing nonlinear count-generation and technical noise that differ from the standardized Gaussian working model used during RegArch inference.

For terminal node $v$, a node-level regulator shift was sampled as

$$\mathbf{b}_v \sim \mathcal{N}\left(\mathbf{0}, 0.35^2 \mathbf{I}\right), \tag{S57}$$

and cell-level regulator noise was sampled as

$$\mathbf{E}_{c\cdot}^{(R,v)} \sim \mathcal{N}\left(\mathbf{b}_v, \sigma_R^2 \mathbf{I}\right), \qquad \sigma_R = 0.65. \tag{S58}$$

Let $\mathbf{W}_R^{(v)}$ denote the regulator-by-regulator submatrix of the ground-truth GRN. To maintain stable linear feedback, the effective regulatory scale was

$$\alpha_v = \min\left\{\alpha, \frac{0.8}{\rho_{\text{spec}}(\mathbf{W}_R^{(v)})}\right\}, \qquad \alpha = 0.55, \tag{S59}$$

with a numerical lower bound used when the spectral radius was zero. Regulator expression was generated as

$$\mathbf{X}^{(R,v)} = \mathbf{E}^{(R,v)} \left(\mathbf{I} - \alpha_v (\mathbf{W}_R^{(v)})^{\mathsf{T}}\right)^{-1}. \tag{S60}$$

For target gene $j$ in cell $c$, the regulatory signal was

$$z_{c,j}^{(v)} = \frac{\displaystyle\sum_{i \in \mathcal{R}} X_{c,i}^{(R,v)} W_{j,i}^{(v)}}{\sqrt{\max\left(1, \sum_i I\{W_{j,i}^{(v)} \neq 0\}\right)}}. \tag{S61}$$

The latent target log-expression mean was

$$\eta_{c,j}^{(v)} = \beta_j + \alpha_v z_{c,j}^{(v)} + \epsilon_{c,j}, \tag{S62}$$

where

$$\beta_j \sim \mathcal{N}\left(0, 0.55^2\right), \qquad \epsilon_{c,j} \sim \mathcal{N}\left(0, \sigma_T^2\right), \qquad \sigma_T = 0.25. \tag{S63}$$

Genes occurring in both the regulator and target sets retained both components, with the corresponding regulator-expression contribution added to their target log-expression mean.

The latent log means were clipped to $[-5, 5]$ and transformed by softmax to obtain relative expression probabilities $\pi_{c,j}$. Cell-specific library sizes were sampled as

$$L_c \sim \text{LogNormal}\left(\log 5000, 0.25^2\right), \tag{S64}$$

giving mean counts $\mu_{c,j} = L_c \pi_{c,j}$. Counts were generated using a Gamma–Poisson negative-binomial model,

$$\lambda_{c,j} \sim \text{Gamma}\left(\vartheta, \frac{\mu_{c,j}}{\vartheta}\right), \qquad Y_{c,j} \sim \text{Poisson}\left(\lambda_{c,j}\right), \tag{S65}$$

with dispersion parameter $\vartheta = 12$. Finally, expression-dependent dropout was applied with probability

$$p_{c,j}^{\text{drop}} = \delta_{\text{drop}} \exp\left[-\frac{\mu_{c,j}}{\text{median}\{\mu_{c,g} : \mu_{c,g} > 0\}}\right], \qquad \delta_{\text{drop}} = 0.20. \tag{S66}$$

The negative exponent makes high-expression genes less likely to be removed by dropout.

**Alternative SERGIO-based scRNA-seq simulation.** In addition to the primary RNA simulator, the RegArch implementation retains an alternative GRN-guided expression-generation procedure based on SERGIO. This alternative is used to provide an RNA observation model that is independent of the custom count-generation procedure described above.

For each observed terminal node, the corresponding ground-truth node-specific GRN is converted to the regulator–target format required by SERGIO. For each target gene, the input records its upstream regulators and their signed regulatory coefficients. Basal expression parameters for the regulator genes are generated independently of the target regulatory architecture.

In the current implementation, SERGIO is run separately for each terminal state using one expression bin, a decay parameter of 0.8, sampling state 15, and the `dpd` noise model. The number of simulated cells is specified by the corresponding simulation configuration. As in the primary simulation, only terminal-state expression profiles are made available to RegArch.

The SERGIO-based procedure should be interpreted as an alternative scRNA-seq observation model rather than as the generator underlying the primary benchmark. It changes the mapping from a ground-truth GRN to terminal gene-expression observations while leaving the lineage-resolved regulatory history conceptually distinct. Consequently, a SERGIO-based analysis evaluates sensitivity to the RNA observation model and should not be interpreted as a test of misspecification of the lineage CTMC itself.

**Shared benchmark inputs and ATAC-derived regulatory priors.** All compared methods were evaluated from the same underlying terminal RNA observations, ATAC observations, regulator and target lists, motif information, peak coordinates, and peak–gene links wherever those inputs were supported by the method. Method-specific input files were generated only as adapters to the formats required by individual software packages. RNA-only methods received the common terminal RNA matrices and regulator list, whereas multi-omic methods received the corresponding RNA, ATAC, and chromatin-derived evidence. No method was supplied with the ground-truth regulator–target edge table.

For RegArch and other methods requiring a regulator–target prior, a terminal-state ATAC-derived prior was constructed from the common peak-level evidence. For terminal node $v$, peak $r$, regulator $i$, and target $j$, the raw evidence was

$$a_{v,r,i,j} = \overline{X}_{v,r}^{\mathrm{ATAC}} M_{r,i} L_{r,j}, \tag{S67}$$

where $\overline{X}_{v,r}^{\mathrm{ATAC}}$ is mean peak accessibility, $M_{r,i}$ is the peak–regulator motif score, and $L_{r,j}$ is the peak–gene link score. The leaf-level regulator–target prior was

$$P_{v,i,j} = \max_{r} a_{v,r,i,j}, \tag{S68}$$

followed by within-leaf normalization to $[0, 1]$.

No ancestral ATAC profile was directly observed. For the informative RegArch root-prior mode, the root edge-presence score was instead constructed as the mean terminal prior,

$$P_{i,j}^{\mathrm{root}} = \frac{1}{|\mathcal{L}|} \sum_{v \in \mathcal{L}} P_{v,i,j}. \tag{S69}$$

Thus, ancestral chromatin states were not supplied as ground-truth observations.

**Evaluation universe and standardized method outputs.** All inferred networks were converted to a common edge-table representation containing the method, node identity, regulator, target, unsigned confidence score, and, when available, inferred regulatory sign.

For node $v$, the evaluation universe contained all candidate non-self regulator–target pairs,

$$\mathcal{U}_v = \{(i, j) : i \in \mathcal{R}, j \in \mathcal{G}, i \neq j\}. \tag{S70}$$

The binary ground-truth label was

$$y_{v,i,j} = I\left\{W_{j,i}^{(v)} \neq 0\right\}, \tag{S71}$$

and the ground-truth sign for a present edge was

$$s_{v,i,j} = \text{sign}\left(W_{j,i}^{(v)}\right). \tag{S72}$$

For RegArch, the ranking confidence was

$$r_{v,i,j} = \left|\widehat{\Omega}_{i,j}^{(v)}\right|. \tag{S73}$$

For interactions with a resolved modal sign, this score equals the edge-presence support $p_{i,j,\text{pres}}^{(v)}$ under the normalized RegArch lineage-evidence model. The corresponding inferred regulatory sign was $\widehat{s}_{i,j}^{(v)}$. For other methods, the absolute value of the standardized method-specific edge score was used as ranking confidence. Missing candidate-edge scores were assigned zero. When a method did not return regulatory direction, its sign was treated as unavailable for sign-specific evaluation.

**Evaluation metrics.** For each method and evaluated node, AUROC and AUPRC were calculated by ranking all candidate edges in $\mathcal{U}_v$ according to $r_{v,i,j}$. AUROC quantifies discrimination between true regulatory edges and non-edges, whereas AUPRC emphasizes recovery of positives in the sparse candidate-edge universe. The random-ranking expectation of AUROC is 0.5; the random expectation of AUPRC equals the prevalence of positive edges and is therefore not generally 0.5.

Let

$$K_v = \sum_{(i,j)\in\mathcal{U}_v} y_{v,i,j} \tag{S74}$$

denote the true number of regulatory edges at node $v$, and let $\text{TopK}_v$ denote the $K_v$ highest-ranked inferred interactions. Precision at the true edge count was defined as

$$\text{Precision@}\,K_v = \frac{1}{K_v} \sum_{(i,j)\in\text{TopK}_v} y_{v,i,j}. \tag{S75}$$

Because exactly $K_v$ interactions are selected, recall at $K_v$ is numerically identical to Precision@$K_v$ when $K_v > 0$.

For methods returning regulatory signs, signed precision at the true edge count was

$$\text{SignedPrecision@}\,K_v = \frac{C_v^{\text{signed}}}{K_v}, \tag{S76}$$

where $C_v^{\text{signed}}$ is the number of top-$K_v$ interactions that are true regulatory edges and whose inferred regulatory sign agrees with the simulated sign. We additionally recorded sign accuracy among recovered true edges with available signs, sign coverage, and regulator-level recovery summaries where appropriate.

##### 1.4.2 Conditional expression-consistency evaluation for inferred ancestral GRNs in *C. elegans*

Unlike the synthetic benchmark, complete node-specific ground-truth GRNs are not available for experimental *C. elegans* development. We therefore assessed conditional expression consistency using measured ancestral regulator expression together with the inferred ancestral GRNs. This analysis compares target-expression predictions with observed ancestral target signatures. Because regulator expression is an observed, node-specific input, correct node correspondence alone does not establish that changes in the inferred ancestral GRNs provide independent predictive information or that individual inferred regulator–target interactions are correct.

The measured regulator and target expression profiles used in this evaluation were obtained from the lineage-resolved embryonic scRNA-seq atlas, whose sampled cells can be assigned to a subset of ancestral lineage nodes (*13*). The nodes used for this validation were determined by experimental sampling coverage rather than by the RegArch inference results. Six ancestral nodes—ABalp, ABara, ABaraap, ABplpa, ABprap, and ABprp—contained sufficient numbers of sampled cells to support well-resolved node-level expression profiles and were therefore used for the primary high-coverage analysis shown in Fig. 3c. Additional ancestral nodes with lower cellular coverage are considered separately in Supplemental Note 1.4.3.

**Prediction of target-gene expression from an inferred ancestral GRN.** Suppose that $M$ ancestral nodes are included in a given validation analysis. For node $m$, let $\widehat{\mathbf{G}}^{(m)}$ denote the RegArch-inferred GRN, $\mathbf{V}_{\mathrm{Exp}}^{(m)}$ the experimentally measured expression matrix of the regulator genes, and $\mathbf{U}_{\mathrm{Exp}}^{(m)}$ the experimentally measured expression matrix of the target genes.

We use the experimentally measured regulator expression together with the inferred GRN to generate a predicted target-expression matrix,

$$\mathbf{U}_{\mathrm{Pred}}^{(m)} = \mathbf{V}_{\mathrm{Exp}}^{(m)} \widehat{\mathbf{G}}^{(m)} + \mathbf{C}, \tag{S77}$$

where $\mathbf{C}$ denotes the offset term used in this expression-prediction step.

Thus, this analysis is not a de novo prediction of the complete ancestral transcriptome. Regulator expression is experimentally observed, and the validation asks whether the inferred GRN maps those measured regulator profiles to target-expression patterns that are characteristic of the correct ancestral lineage node.

**High-expression signatures.** Direct comparison of absolute predicted and measured expression values can be sensitive to sequencing depth, normalization, and dropout. We therefore compare predicted and experimental profiles primarily through the identities of highly expressed target genes.

For expression source $X \in \{\mathrm{Pred}, \mathrm{Exp}\}$, let $u_{c,j}^{(m,X)}$ denote the expression value of target gene $j$ in sampled cell $c$ of ancestral node $m$. For each target gene, we first calculate the fraction of sampled cells in which its expression exceeds an expression threshold $\nu_1$,

$$q_{m,j}^{(X)} = \frac{1}{n_m} \sum_{c=1}^{n_m} I\left\{ u_{c,j}^{(m,X)} > \nu_1 \right\}, \tag{S78}$$

where $n_m$ is the number of experimentally sampled cells assigned to node $m$. The threshold $\nu_1$ is defined from the mean expression level of the corresponding expression matrix, following the same rule for predicted and experimental profiles.

A target gene is classified as highly expressed when this fraction exceeds a second threshold $\nu_2 \in (0, 1]$:

$$h_{m,j}^{(X)} = I\left\{ q_{m,j}^{(X)} > \nu_2 \right\}. \tag{S79}$$

The binary vector

$$\mathbf{h}_{m}^{(X)} = \left( h_{m,1}^{(X)}, \ldots, h_{m,n_{\mathrm{targets}}}^{(X)} \right) \tag{S80}$$

therefore represents the high-expression target-gene signature of node $m$.

Using the fraction of cells rather than the number of cells above the expression threshold reduces the direct dependence of the signature on sample size. Nevertheless, estimates from nodes with fewer sampled cells are naturally less stable, which motivates the separate high-coverage and broader analyses described here and in Supplemental Note 1.4.3.

**Pairwise inferred–experimental matching cost.** For inferred node $m$ and experimental node $n$, we define the pairwise loss as the Hamming distance between their high-expression target-gene signatures,

$$L_{m,n} = \sum_{j=1}^{n_{\mathrm{targets}}} \left| h_{m,j}^{(\mathrm{Pred})} - h_{n,j}^{(\mathrm{Exp})} \right|. \tag{S81}$$

A small value of $L_{m,n}$ therefore indicates that the inferred GRN at node $m$ generates a target-expression program similar to the experimentally measured transcriptional program at node $n$.

Let

$$\sigma : \{1, \ldots, M\} \to \{1, \ldots, M\} \tag{S82}$$

denote a one-to-one assignment of inferred nodes to experimental nodes. The total loss of this mapping is

$$L_{\mathrm{total}}(\sigma) = \sum_{m=1}^{M} L_{m,\sigma(m)}. \tag{S83}$$

The biologically correct lineage mapping corresponds to the identity assignment, $\sigma_{\text{true}}(m) = m$.

This formulation deliberately evaluates node identity at the level of the complete one-to-one mapping rather than testing each inferred node independently. The pairwise cost matrix can also be used with standard assignment algorithms such as the Hungarian algorithm (*14*); however, for the six-node primary analysis we enumerated the complete assignment space in order to determine the exact rank of the biologically correct mapping.

**Exact six-node evaluation.** For the six well-sampled ancestral nodes, $M = 6$, so the complete assignment space contains $6! = 720$ possible one-to-one mappings. We calculated $L(\sigma)$ for every one of these 720 assignments and ranked the mappings from lowest to highest loss. Loss values were normalized for visualization in Fig. 3c; this normalization does not alter their rank.

The biologically correct mapping had the smallest loss among all possible assignments, $\text{rank}(\sigma_{\text{true}}) = 1/720$. Thus, when node labels were withheld from the *assignment step*, the signatures produced from the inferred networks and node-matched measured regulator expression favored the correct experimental target profiles. The regulator-expression inputs themselves were not blinded to node identity.

##### 1.4.3 Expression-profile matching across lower-coverage ancestral nodes

The six-node analysis in Supplemental Note 1.4.2 focuses on ancestral lineage nodes supported by comparatively abundant sampled cells. To determine whether the correspondence between inferred regulatory programs and measured transcriptional states persists when experimental sampling is more limited, we extended the analysis to all ancestral nodes for which direct single-cell expression measurements were available.

The broader set contained 15 ancestral lineage nodes in total. It included the six well-sampled nodes used in the primary analysis together with nine additional ancestral nodes represented by smaller numbers of sampled cells. The remaining ancestral nodes in the *C. elegans* lineage contained no sampled cells in the expression dataset and were excluded solely because no experimental node-level expression profile was available for comparison.

For each of the 15 nodes, we generated the predicted target-expression profile from the inferred GRN and experimentally measured regulator expression using the procedure in Supplemental Note 1.4.2. The corresponding predicted and experimental high-expression signatures were constructed using Equations (S78) and (S79), and pairwise inferred–experimental costs were calculated using Equation (S81). For a candidate one-to-one mapping $\sigma$, the total mapping loss was therefore $L_{\text{total}}(\sigma) = \sum_{m=1}^{15} L_{m,\sigma(m)}$.

An exhaustive evaluation is infeasible because the complete mapping space contains $15! \approx 1.31 \times 10^{12}$ possible assignments. We therefore used a Monte Carlo permutation analysis. A total of $B = 10000$ one-to-one mappings were evaluated, with the biologically correct lineage mapping explicitly included among the sampled assignments. For every mapping $b$, we calculated the corresponding loss $L_b$. The sampled mappings were ranked from lowest to highest loss.

The empirical one-sided permutation probability for the correct mapping was defined as the fraction of evaluated mappings whose loss was no greater than that of the biologically correct assignment,

$$P_{\text{emp}} = \frac{\#\{b : L_b \leq L_{\text{true}}\}}{B}. \tag{S84}$$

The biologically correct mapping ranked 369/10000, yielding $P_{\text{emp}} = 0.0369$. Thus, even after all ancestral nodes with direct expression measurements were included, including those with relatively low cellular coverage, the correct lineage correspondence remained favored relative to randomly sampled alternative mappings.

The reduced separation relative to the six-node analysis is consistent with the lower sampling coverage of the additional nine nodes, although cell number is not isolated experimentally as the sole cause of the change. Because the broader set contains the six primary nodes, this is a coverage extension of the same conditional expression-consistency test, not an independent validation of ancestral GRN edges.

###### 1.4.4 Correlation-baseline and expression-reference evaluation

To assess whether the differentiation-associated regulators prioritized by RegArch reflect lineage-structured regulatory information beyond simple gene-expression association, we compared RegArch with a deliberately simple correlation-based baseline. This analysis is intended as a comparative expression-level consistency test rather than as a direct functional validation of the predicted regulators.

For each observed terminal node $l$, we first construct a correlation-based GRN directly from the scRNA-seq data. Let $V_{k,i}^{(l)}$ and $U_{k,j}^{(l)}$ denote the expression levels of regulatory gene $g_i^{\text{regulator}}$ and target gene $g_j^{\text{target}}$, respectively, in cell $k$ assigned to node $l$. The Pearson correlation between the regulator and target is

$$r_{i,j}^{(l)} = \frac{\sum_{k=1}^{n_l} \left( V_{k,i}^{(l)} - \overline{V}_i^{(l)} \right) \left( U_{k,j}^{(l)} - \overline{U}_j^{(l)} \right)}{\sqrt{\sum_{k=1}^{n_l} \left( V_{k,i}^{(l)} - \overline{V}_i^{(l)} \right)^2} \sqrt{\sum_{k=1}^{n_l} \left( U_{k,j}^{(l)} - \overline{U}_j^{(l)} \right)^2}}, \tag{S85}$$

where $n_l$ is the number of sampled cells assigned to terminal node $l$, and $\overline{V}_i^{(l)}$ and $\overline{U}_j^{(l)}$ denote the corresponding mean expression levels.

Following the original baseline definition, regulator–target pairs with $r_{i,j}^{(l)} > 0.3$ are treated as positive correlations, pairs with $r_{i,j}^{(l)} < -0.3$ as negative correlations, and pairs satisfying $\left| r_{i,j}^{(l)} \right| \leq 0.3$ as absent from the correlation-based GRN. Correlation is used here only as a simple association score; it is not interpreted as evidence of a direct regulatory interaction.

Because expression measurements are unavailable for unobserved ancestral nodes, the correlation baseline does not directly produce ancestral GRNs. For comparison with RegArch at lineage commitment nodes, we therefore use a simple lineage-smoothing heuristic. For an internal node $p$ with immediate children $c_1$ and $c_2$, its correlation-based GRN is recursively defined as

$$\mathbf{G}_{\text{corr}}^{(p)} = \frac{\mathbf{G}_{\text{corr}}^{(c_1)} + \mathbf{G}_{\text{corr}}^{(c_2)}}{2}. \tag{S86}$$

This averaging procedure is intentionally used as a naïve baseline and is not interpreted as a probabilistic reconstruction of the ancestral regulatory state. It provides a simple comparison for asking whether lineage-aware RegArch inference contributes information beyond terminal co-expression followed by smooth interpolation.

For each commitment event, the same downstream DRC/DRS procedure described above is applied to the RegArch GRN and the correlation-based GRN, respectively. This ensures that the comparison concerns the source of the regulatory network rather than differences in the subsequent regulator prioritization rule.

We next construct an expression-based reference set from experimentally measured regulator expression at ancestral lineage nodes for which such measurements are available. Let $\mathcal{R}_{\text{expr}}^{(p)}$ denote the regulatory genes satisfying the predefined high-expression criterion at ancestral node $p$, and let $\mathcal{R}_{\text{pred}}^{(p)}$ denote the regulators prioritized by a given GRN-based method. We summarize their concordance using

$$\text{Precision}^{(p)} = \frac{\left| \mathcal{R}_{\text{pred}}^{(p)} \cap \mathcal{R}_{\text{expr}}^{(p)} \right|}{\left| \mathcal{R}_{\text{pred}}^{(p)} \right|}, \tag{S87}$$

$$\text{Recall}^{(p)} = \frac{\left| \mathcal{R}_{\text{pred}}^{(p)} \cap \mathcal{R}_{\text{expr}}^{(p)} \right|}{\left| \mathcal{R}_{\text{expr}}^{(p)} \right|}, \tag{S88}$$

$$\text{FPR}^{(p)} = \frac{\left| \mathcal{R}_{\text{pred}}^{(p)} \setminus \mathcal{R}_{\text{expr}}^{(p)} \right|}{\left| \mathcal{R} \setminus \mathcal{R}_{\text{expr}}^{(p)} \right|}, \tag{S89}$$

where $\mathcal{R}$ denotes the complete candidate-regulator set.

The high-expression regulator set is used as a permissive expression-based reference rather than as ground truth for functional differentiation regulators. A transcriptional regulator generally needs to be molecularly available to exert an effect, so concordance with regulator expression provides a useful consistency criterion. However, high expression alone is neither sufficient to establish regulatory activity nor evidence that a gene causally drives a fate transition; conversely, regulatory activity can also depend on protein abundance, localization, post-translational modification, or other mechanisms not captured by mRNA abundance.

Accordingly, higher precision and recall and lower FPR in this analysis indicate greater agreement between the prioritized regulators and the independent expression-based reference set. They should not be interpreted as direct estimates of functional-regulator identification accuracy. This analysis therefore serves as a comparative sanity check against a simple co-expression baseline. More specific biological corroboration is provided in the Results by individual regulators and regulator–target relationships that agree with previously reported experimental functions and regulatory relationships.

#### 1.5 Supplementary *C. elegans* network analyses

Two candidate-gene sets were analyzed separately. The larger set comprised 244 regulators and 339 targets selected from the available scRNA-seq and scATAC-seq gene universes; the smaller set (34 regulators and 41 targets) also intersected with genes represented in the fluorescence-based expression resource (*15, 16*) (Fig. S7a). The fluorescence-based resource was used only for this gene-set intersection, not as the source of ancestral expression measurements in Fig. 3. These different candidate universes support complementary analyses, but absolute edge counts from their separately inferred GRNs are not directly comparable.

**Connectivity and target coverage in the larger set.** The 244-regulator/339-target analysis produced nonmonotone edge counts across the displayed EMS-related nodes (Fig. S7b–d). MSa- had more retained connections than MS, and Ep- and Ea- had more than E, whereas the corresponding comparisons in the smaller main-figure network showed the opposite direction (Fig. 4c). This dependence on the candidate interaction universe precludes a general claim that developmental GRN connectivity increases or decreases monotonically. For *elt-7*, inferred target-directed inputs were concentrated in the intestinal E-related nodes, whereas its regulator-level target coverage could remain similar along a path despite changes in the identities or signed support of individual interactions (Fig. S7c–d). The known intestinal association of *elt-7* provides context, not independent verification of each inferred ancestral edge (*17*).

**Additional regulator candidates.** Expression-aligned DRC and DRS patterns for the larger set include *ceh-27* at ABalp, ABpr, and ABplpa, and *ceh-8* and *nhr-25* at ABpla (Figs. S15 and S16). The high-expression reference indicates consistency with regulator availability, not a functional-regulator ground truth. Branch-bias summaries highlight *efl-1*, *skn-1*, and *ceh-38* for the ABprappa-associated neuronal program, and *nhr-104*, *hlh-28*, and *hlh-16* for the ABprapa-associated epidermal program (Figs. S17 and S18). These are candidate associations rather than demonstrated causal fate decisions.

**Module distribution and cross-set agreement.** Fuzzy C-means analysis considered the $244 \times 339 = 82{,}716$ candidate regulator–target pairs and assigned them to five profile clusters (Fig. S19). In the larger-set cluster labelling, $\widetilde{E}_1$ was broadly represented across the EMS nodes, $\widetilde{E}_2$ and $\widetilde{E}_5$ were enriched in the E and MS branches, respectively, and $\widetilde{E}_3$ showed little retention in the displayed nodes. These cluster labels are specific to the larger-set fit and should not be equated with the cluster numbers in Fig. 5. Among the ten highest-ranked DRC/DRS-prioritized regulators for EMS, four names appeared in both gene-set analyses: *elt-7*, *ref-1*, *ceh-16*, and *die-1*; *elt-7* ranked first in both. This concordance is descriptive and does not establish robustness to every change in gene selection or preprocessing.

### 2. Supplemental Tables

**Algorithm 1:** Time-scaled fate map reconstruction

**Input:** Sampling time; barcode matrix; allele mutation matrix; scale parameter of the Gamma distribution; maximum number of iterations (`max_iter`); convergence threshold.

**Output:** Shape parameter of the Gamma distribution (`alpha_vector`); most recent common ancestor time matrix (`MRCA_matrix`).

```
Initialization:
    num_cells = number of rows in the barcode matrix
    alpha_vector = a unit vector with one element per barcode column, representing Gamma shape parameters
    MRCA_matrix = num_cells × num_cells zero matrix, with (i, j) entry recording the MRCA time of cells i, j
Alternating iterative optimization of alpha_vector and MRCA_matrix:
for iteration in range(max_iter) do
    Fix alpha_vector and optimize MRCA_matrix
        Compute MRCA_time
    Fix MRCA_matrix and optimize alpha_vector
        Compute alpha_vector
    Calculate the change in alpha_vector
    if change smaller than the convergence threshold then
        Stop the iteration
    else
        Update alpha_vector with the new values
End Algorithm
```

**Algorithm 2:** GRN inference on cell lineage

**Input:** ATAC-derived regulatory prior data; RNA expression data; fate map containing lineage structure and branch lengths; model and optimization parameters; directory path to save results.

**Output:** Optimized terminal coefficients $\widehat{\boldsymbol{\Theta}}$; node and parent–child state marginals, presence support, signs and signed matrices $\widehat{\boldsymbol{\Omega}}^{(v)}$; projected and retained continuous coefficient matrices $\widehat{\mathbf{G}}^{(v)}_{\mathrm{proj}}$, $\widehat{\mathbf{G}}^{(v)}_{\mathrm{ret}}$ and retention indicators.

- Initialize the `GRNInference` object with RNA, ATAC prior data, fate map, parameters and save directory
- **foreach** *target gene in the RNA data* **do**
  - Prepare terminal-state RNA/ATAC data and construct data-informed initial regulatory coefficients
  - Define an optimization objective including:
    - RNA expression fit
    - ATAC-derived regulatory evidence
    - Lineage evidence based on the fate map and signed CTMC model
  - Perform upward and downward sum-product inference for node-specific state marginals and parent–child joint marginals
  - Calculate presence support, modal signs, sign certainty and signed regulatory-state support $\widehat{\Omega}^{(v)}_{i,j}$
  - Project terminal coefficient magnitudes toward the root using joint non-zero-state support $\kappa^{v \to c}_{i,j}$
  - Construct $\widehat{G}^{(v)}_{i,j,\mathrm{proj}}$ according to Step 3; preserve optimized terminal coefficients at terminal nodes
  - Apply coefficient-retention rule to obtain $\widehat{G}^{(v)}_{i,j,\mathrm{ret}}$ and save state-support and coefficient outputs separately
  - Perform upward/downward sum-product inference for three-state regulatory probabilities at terminal, internal and root nodes
  - Convert three-state probabilities into signed RegArch regulatory scores and save the target-gene results
- After all target genes, assemble node-specific state-support and continuous coefficient matrices separately
- Return terminal coefficients, state-support outputs, and projected and retained coefficient matrices
- **End Algorithm**

**Algorithm 3:** Differentiation-associated regulator prioritization

**Input:** Signed regulatory-state support matrices $\widehat{\boldsymbol{\Omega}}^{(v)}$; fate map; state-support selection threshold $\tau_{\text{edge}}$; regulator and target-gene name lists; high-expression target-gene sets for fate-map nodes; ancestor node ID.

**Output:** DataFrame containing DRC and DRS for every regulator at the specified ancestor node.

Retrieve the two daughter nodes of the specified ancestor
Construct descendant high-expression target set $H$ from target genes highly expressed in at least one daughter state
Retrieve ancestor-node support scores and construct thresholded $G_{i,j}^{(v)}$ by the main Methods selection rule
**foreach** *regulator in `regulator_names`* **do**
    Identify retained positive interactions from the regulator to targets in $H$
    Count these positive interactions
    Sum their RegArch regulatory scores
    Calculate DRC = number of positive interactions divided by $|H|$
    Calculate DRS = mean score of positive interactions; set DRS to 0 if none is retained
Store DRC and DRS together with regulator and ancestor-node identifiers
Rank or visualize regulators using DRC and DRS
Return the regulator-level DataFrame
**End Algorithm**

**Algorithm 4:** Branch-biased regulator prioritization

**Input:** Signed regulatory-state support matrices $\widehat{\boldsymbol{\Omega}}^{(v)}$; fate map; edge selection threshold $\tau_{\text{edge}}$; regulator and target-gene names; daughter-specific high-expression target sets; ancestor node ID.

**Output:** DataFrame for regulators evaluated toward daughter $l_1$; DataFrame for regulators evaluated toward daughter $l_2$.

Retrieve daughter states $l_1$ and $l_2$ of the specified ancestor

Construct mutually exclusive daughter high-expression sets $H_{l_1}$ and $H_{l_2}$

Retrieve ancestor state-support scores and thresholded $G_{i,j}^{(v)}$ using the main Methods selection rule

**foreach** *regulator* **do**

  Count retained positive interactions with $H_{l_1}$ and $H_{l_2}$

  Count retained negative interactions with $H_{l_1}$ and $H_{l_2}$

  Sum positive RegArch scores separately for $H_{l_1}$ and $H_{l_2}$

  Calculate Fate Activation Preference (FAP) for each daughter

  Calculate Fate Repression Preference (FRP) for each daughter

  Calculate Fate Bias Preference (FBP) = FAP + FRP

  Calculate Fate Bias Index (FBI) from summed positive regulatory scores (Eq. (23))

If an FAP, FRP or FBI denominator is zero, set that component to 0

Prioritize toward $l_1$ if $\text{FBP}_{i \to l_1} > 1$ and $\text{FBI}_{i \to l_1} > 0.5$; evaluate $l_2$ analogously

Return daughter-specific regulator DataFrames

**End Algorithm**

**Algorithm 5:** Fuzzy C-Means clustering of lineage-resolved regulatory interactions

**Input:** Signed regulatory-state support matrices $\widehat{\boldsymbol{\Omega}}^{(v)}$; fate map; edge threshold $\tau_{\text{edge}}$; regulator/target names; number of edge clusters (`n_clusters`); fuzziness $m$; maximum iterations (`max_iter`); convergence threshold $\theta$; membership threshold $\tau_{\text{mem}}$; random seed.

**Output:** Binary lineage-presence matrix; cluster centers; membership weight matrix; node-specific edge module activity (EMA) scores.

Apply state-support edge selection at every node to obtain $G_{i,j}^{(v)}$ and retained edge sets $\mathcal{E}^{(v)}$  
**foreach** *candidate regulator–target interaction* $e$ **do**  
    Construct its binary lineage profile $\mathbf{x}_e$ indicating presence/absence over fate-map nodes  
Assemble the edge profiles into matrix $\mathbf{X}$, with interactions as rows and fate-map nodes as columns  
Initialize fuzzy membership weights across clusters and normalize memberships  
**while** *not converged and iteration* $<$ *`max_iter`* **do**  
    Update cluster centers from current fuzzy memberships  
    Update membership weights from distances between edge profiles and centers  
    **if** *membership matrix change* $< \theta$ **then**  
        Stop  
Define the edge set of each cluster $k$ using membership threshold $\tau_{\text{mem}}$  
**foreach** *fate-map node* $v$ *and cluster* $k$ **do**  
    Calculate $\text{EMA}(v, k)$ as the fraction of cluster-$k$ interactions retained in the node-$v$ GRN  
Return binary edge profiles, cluster centers, memberships and EMA scores  
**End Algorithm**

**Table S1:** Capabilities and inference targets of all 32 examples in Supplemental Note 1.1

| **Method / reference** | **Primary modeled object or output** | **M**<br>RNA–ATAC integration | **L**<br>Ancestry / hierarchy | **N**<br>Molecular network | **A**<br>Latent internal-node model | **T**<br>Edge-state CTMC | **S**<br>Signed ancestor state support |
|---|---|---|---|---|---|---|---|
| **A. General, bulk and single-omic network methods (Notes 1.1)** | | | | | | | |
| GENIE3 (*18*) | Expression-based regulatory edges | ✗ | ✗ | ✓ | ✗ | ✗ | ✗ |
| ARACNe (*19*) | Gene-dependency network | ✗ | ✗ | ✓ | ✗ | ✗ | ✗ |
| TF2Network (*20*) | Motif-supported regulator–target links | ✗ | ✗ | ✓ | ✗ | ✗ | ✗ |
| Bulk time-course study (*21*) | Time-specific footprint-based GRNs | ✓ | ✗ | ✓ | ✗ | ✗ | ✗ |
| SCENIC (*22*) | Regulons and cell-wise regulon activity | ✗ | ✗ | ✓ | ✗ | ✗ | ✗ |
| GRNBoost2 (*23*) | Expression-based regulatory edges | ✗ | ✗ | ✓ | ✗ | ✗ | ✗ |
| MINI-EX (*24*) | Plant cell-type-specific regulons | ✗ | ✗ | ✓ | ✗ | ✗ | ✗ |
| DeepTFni (*25*) | ATAC-derived TF interaction network | ✗ | ✗ | ✓ | ✗ | ✗ | ✗ |
| **B. Multi-omic GRN methods (Note 1.1)** | | | | | | | |
| SCENIC+ (*26*) | Enhancer-driven GRNs | ✓ | ✗ | ✓ | ✗ | ✗ | ✗ |
| Pando (*27*) | Multi-omic regulomes / GRNs | ✓ | ✗ | ✓ | ✗ | ✗ | ✗ |
| GRaNIE (*28*) | Enhancer-mediated GRNs | ✓ | ✗ | ✓ | ✗ | ✗ | ✗ |
| CellOracle (*29*) | Cell-state GRNs; perturbation simulation | ✓ | ✗ | ✓ | ✗ | ✗ | ✗ |
| FigR (*30*) | Cis-regulatory links and TF–gene GRNs | ✓ | ✗ | ✓ | ✗ | ✗ | ✗ |
| LINGER (*31*) | Multiome-based regulatory interactions | ✓ | ✗ | ✓ | ✗ | ✗ | ✗ |
| **C. Time-, trajectory- and cell-lineage-aware network methods (Note 1.1)** | | | | | | | |
| SCODE (*32*) | ODE-based regulatory network | ✗ | ✗ | ✓ | ✗ | ✗ | ✗ |
| SINCERITIES (*33*) | Time-stamped regulatory interactions | ✗ | ✗ | ✓ | ✗ | ✗ | ✗ |
| Topographer (*34*) | Cell landscapes and marker-gene networks | ✗ | ✗ | ✓ | ✗ | ✗ | ✗ |
| Dictys (*35*) | Continuum-resolved dynamic GRNs | ✓ | ✗ | ✓ | ✗ | ✗ | ✗ |
| scMEGA (*36*) | Trajectory-associated enhancer GRNs | ✓ | ✗ | ✓ | ✗ | ✗ | ✗ |
| MTLRank (*37*) | Velocity-informed TF–gene networks | ✓ | ✗ | ✓ | ✗ | ✗ | ✗ |
| TREEGL (*9*) | Tree-coupled gene-dependency networks | ✗ | ✓ | ✓ | ✗ | ✗ | ✗ |
| scMTNI (*11*) | Lineage-coupled cell-type GRNs | ✓ | ✓ | ✓ | ✗ | ✗ | ✗ |

Continued on the next page; definitions and qualifications follow the final row.

**Table S1 (continued). Capabilities and inference targets**

| Method / reference | Primary modeled object or output | **M** RNA–ATAC integration | **L** Ancestry / hierarchy | **N** Molecular network | **A** Latent internal-node model | **T** Edge-state CTMC | **S** Signed ancestor state support |
|---|---|---|---|---|---|---|---|
| **D. Hierarchical and phylogenetic network precedents (Note 1.1)** | | | | | | | |
| GNAT[a] (*38*) | Tissue hierarchy / co-expression networks | ✗ | ✓ | ✓ | ✓ | ✗ | ✗ |
| MRTLE[b] (*10*) | Species GRNs with latent ancestral edges | ✗ | ✓ | ✓ | ✓ | ✓ | ✗ |
| PLVM / plum[c] (*39*) | Ancestral protein-interaction networks | ✗ | ✓ | ✓ | ✓ | ✓ | ✗ |
| **E. Related cell-state and fate-map methods: different inference targets (Note 1.1)** | | | | | | | |
| LineageOT (*40*) | Lineage-informed cell-state couplings | ✗ | ✓ | ✗ | ✗ | ✗ | ✗ |
| CoSpar (*41*) | Clonal cell-state transition maps | ✗ | ✓ | ✗ | ✗ | ✗ | ✗ |
| LineageVAE (*8*) | Historical cell states / transcriptomes | ✗ | ✓ | ✗ | ✗ | ✗ | ✗ |
| Carta (*5*) | Differentiation maps and progenitor potency | ✗ | ✓ | ✗ | ✗ | ✗ | ✗ |
| LEAP[d] (*42*) | Ancestral transcriptional states | ✗ | ✓ | ✗ | ✗ | ✗ | ✗ |
| PhyloFM[d] (*43*) | Lineage-constrained gene-program dynamics | ✗ | ✓ | ✗ | ✗ | ✗ | ✗ |
| **F. RegArch (Note 1.1)** | | | | | | | |
| **RegArch**[e] | **Signed ancestral edge-state support** | ✓ | ✓ | ✓ | ✓ | ✓ | ✓ |

**Reading the matrix.** ✓ = the precisely defined feature is a documented component of the cited formulation; ✗ = it is not a documented native component or is outside that method's target. A cross does not establish mathematical impossibility, poor performance, or inability to be adapted. This is a capability/scope comparison, not an accuracy or efficiency benchmark.

**Column definitions.** **M**: RNA expression and measured ATAC accessibility (or ATAC-derived evidence) jointly inform GRN inference; optional ATAC inputs and bulk/pseudobulk integration count, whereas sequence motifs alone or ATAC alone do not. **L**: an explicit ancestry, clone, tissue-hierarchy or species-phylogeny constraint is modeled; sampling time, pseudotime and RNA velocity alone do not count. Known and inferred input trees both count. **N**: explicit molecular interaction edges, including TF–target, gene-dependency and protein-interaction networks; cell-state transition graphs do not count. **A**: network parameters or edge variables are modeled at internal tree/hierarchy nodes without molecular observations; this does *not* require an exported ancestral-network output. **T**: a branch-length-dependent CTMC describes molecular *edge-state* evolution; a generic ODE, stochastic expression model or cell-state Markov chain does not count. **S**: explicit support over negative/absent/positive regulatory-edge states at molecularly unobserved ancestors; signed regression coefficients alone do not count.

**Qualifications.** [a]GNAT's internal nodes are tissue-hierarchy summaries, not established historical cell ancestors. [b]MRTLE explicitly models binary ancestral edge variables and marginalizes them in its phylogenetic prior; its check in A credits this latent model, not a demonstrated signed cellular-ancestor GRN output. [c]PLVM/`plum` reconstructs binary protein-interaction states along a species phylogeny. [d]LEAP v2 (2 August 2026) and PhyloFM v1 (1 August 2026) are cited preprints; entries reflect their reported scope, not a source-code audit. [e]The RegArch row summarizes the framework described in this study. Its ancestral state supports and separately projected continuous coefficients are distinct outputs; neither a tick nor the term “support” establishes calibrated uncertainty, causal effects or superior empirical accuracy. Estimates depend on the fate map, branch lengths, transition model, root prior and terminal evidence.

**Coverage.** The general GNN/scATAC example is shown under its published name, DeepTFni; the RNA-velocity example is MTLRank. “Bulk time-course study” denotes the specific Ramírez et al. study, not every bulk time-course algorithm. No inference about single-cell applicability is made merely from a method's original bulk-data demonstration.

**Scope of the contrast.** Among the formulations tabulated here, RegArch combines RNA–ATAC regulatory evidence, lineage-structured latent-node network modeling and three-state signed ancestral edge support. The table does not establish that it is the first possible such combination or that it outperforms methods with different targets.

**Table S2:** Biological evidence and interpretation limits for selected RegArch regulator candidates

| Candidate | RegArch context | Prior experimental evidence | Inference boundary |
| --- | --- | --- | --- |
| *nhr-25* | Repeated target coverage along selected AB-derived lineage nodes (Fig. 4a). | Functional analysis implicates NHR-25 in nematode epidermal development (*44, 45*). | Does not verify target identities or edge retention in the displayed branches. |
| *ceh-16* | Changes in signed association scores along an ABal-derived lineage (Fig. 4b). | CEH-16/Engrailed participates in embryonic seam-cell and epidermal patterning (*46*). | Does not establish specific modeled gains, losses, or edge signs. |
| *elt-7* | Differentiation-aligned regulator support and E-associated module context (Fig. 5). | Perturbation experiments identified cooperative functions of ELT-2 and ELT-7 in intestinal differentiation (*17*). | Biological function is supported; inferred ancestral edges are not individually verified. |
| *klf2a* | Model-derived iP5–iP3–endocardium association changes (Fig. 6e). | Klf2a functions in blood-flow-responsive endocardial signaling during zebrafish valve development (*47*). | Embryonic valve development differs from adult injury response; candidate downstream edges are untested. |
| *jun*/AP-1 | Epicardium-associated regulator preferences near modeled iP3 (Fig. 6g). | Injury-responsive epicardial regulatory regions show AP-1 family motif enrichment (*48*); nonmyocyte chromatin profiling also implicates AP-1 in regenerative activation (*49*). | Motif enrichment does not identify exact targets. Dong et al. supplies overlapping ATAC input, not wholly independent validation. |

*Interpretation:* Prior literature documents gene function or molecular context; none of the listed studies directly verifies the specific ancestor-node GRN edges inferred by RegArch. L2-stage chromatin accessibility used in the worm analysis is not a direct measurement of the embryonic lineage nodes.

### 3. Supplemental Figures

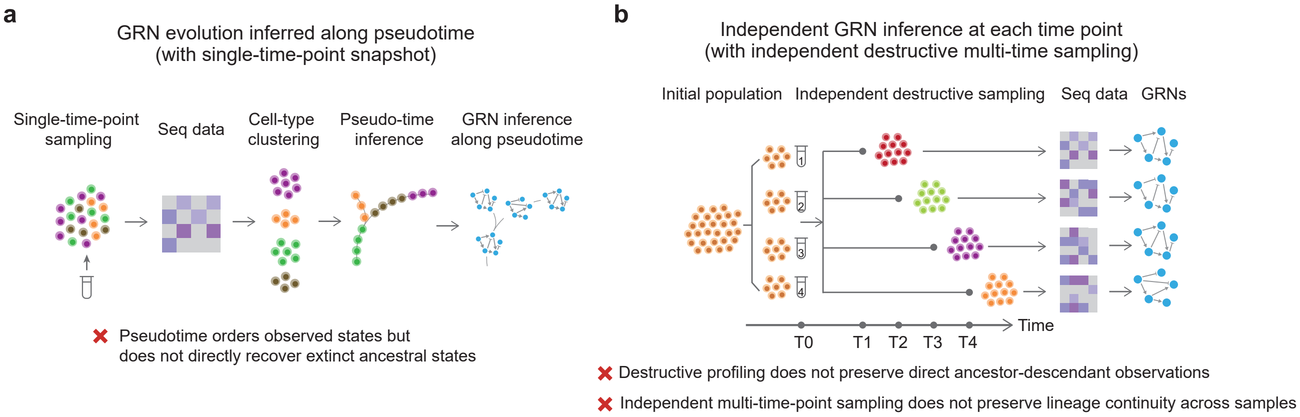


**Figure S1. Limitations of GRN inference based on computational pseudotime and independent destructive sampling across time points.** **(a)** GRN inference along pseudotime reconstructed from a single-time-point snapshot. Computational ordering connects observed states but does not directly recover extinct ancestral states or experimentally recorded ancestor–descendant relationships. **(b)** Independent GRN inference from destructively sampled time points. Although temporal snapshots are available, different cells are measured at each time point, so direct lineage continuity between sampled states is not preserved.

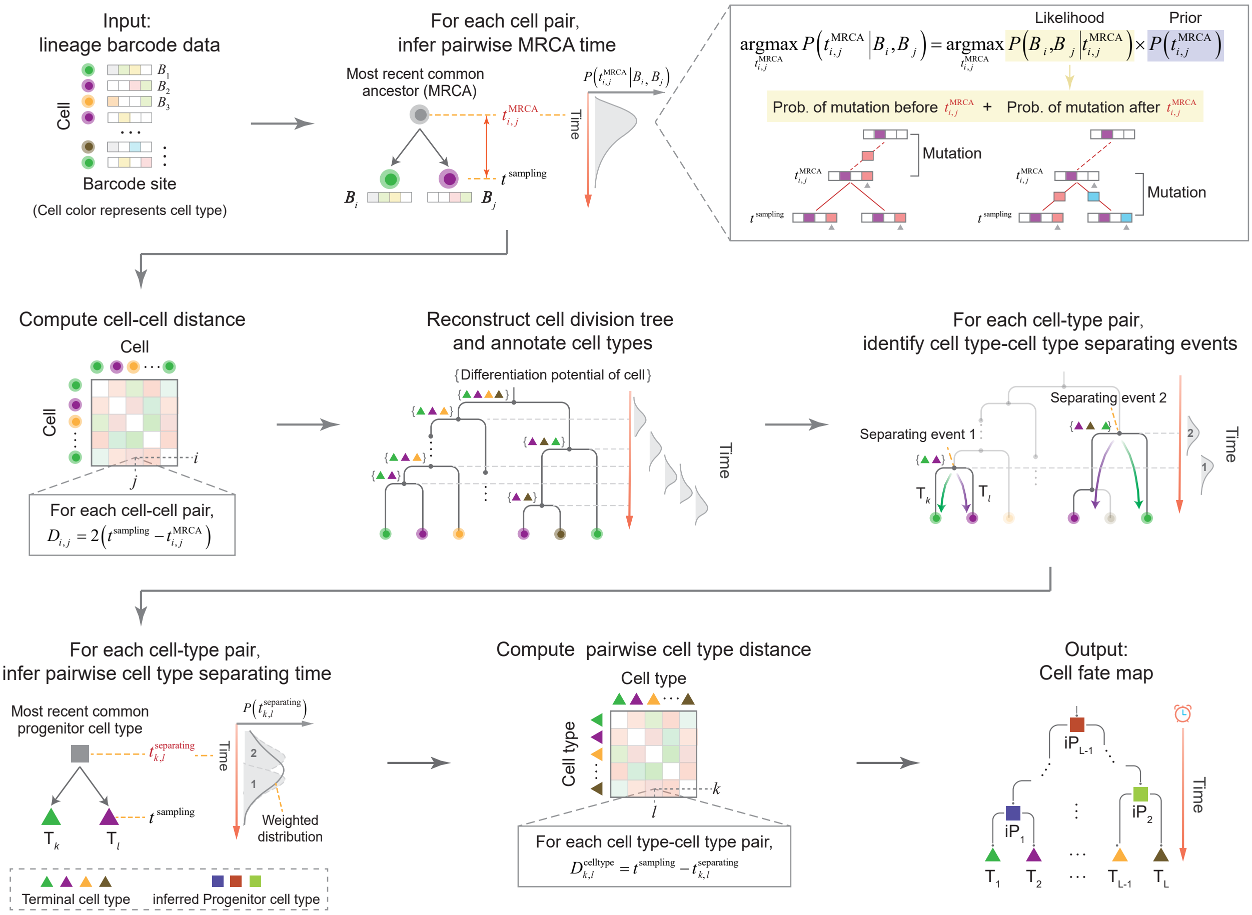


**Figure S2. Reconstruction of a time-scaled cell fate map.** The map is reconstructed from single-cell lineage barcodes and cell-state annotations. Pairwise most recent common ancestor (MRCA) times are inferred from barcode observations and converted into cell–cell distances. A single-cell lineage tree is then reconstructed and annotated, cell-type separation information is summarized, and a time-scaled cell fate map is constructed from the resulting inter-type distances.

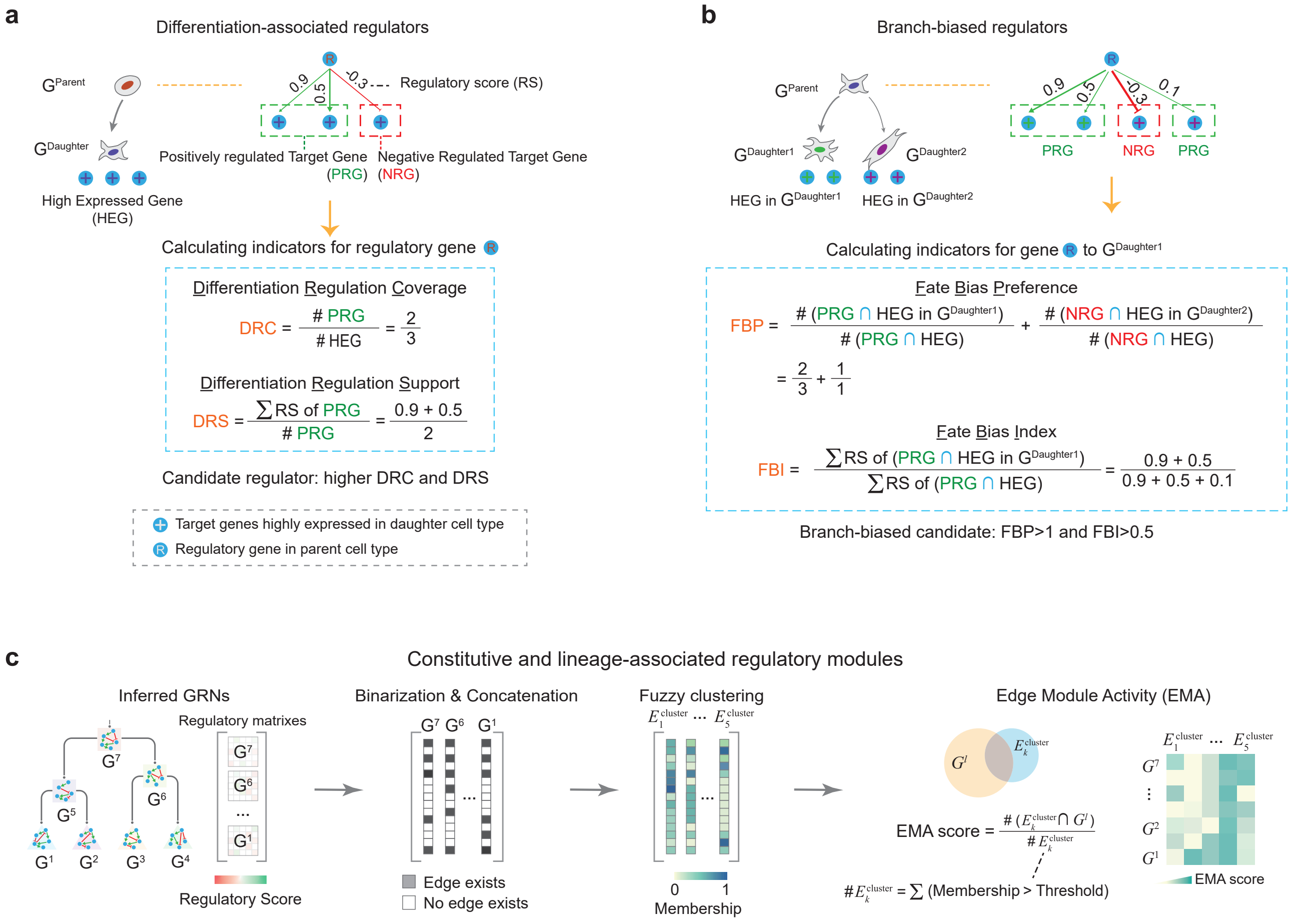


**Figure S3. Schematic overview of differentiation-associated regulator, branch-biased regulator, and regulatory-module analyses.** **(a)** Differentiation-associated regulator prioritization using Differentiation Regulation Coverage (DRC) and Differentiation Regulation Support (DRS). DRC measures the fraction of the descendant high-expression target program receiving retained positive interactions from a regulator; DRS summarizes the mean RegArch score for those interactions. **(b)** Branch-biased regulator prioritization using Fate Bias Preference (FBP) and Fate Bias Index (FBI). FBP combines preferential positive regulation of the specified daughter program with preferential negative regulation of the alternative daughter program. FBI measures the fraction of summed positive regulatory support assigned to the specified daughter branch. Regulators with $FBP > 1$ and $FBI > 0.5$ are prioritized as branch-biased candidates. **(c)** Identification of constitutive and lineage-associated regulatory modules. Thresholded lineage-resolved GRNs are converted into binary edge-presence profiles and clustered using Fuzzy C-Means. Edge Module Activity (EMA) measures the fraction of a module's retained interactions represented at each fate-map node.

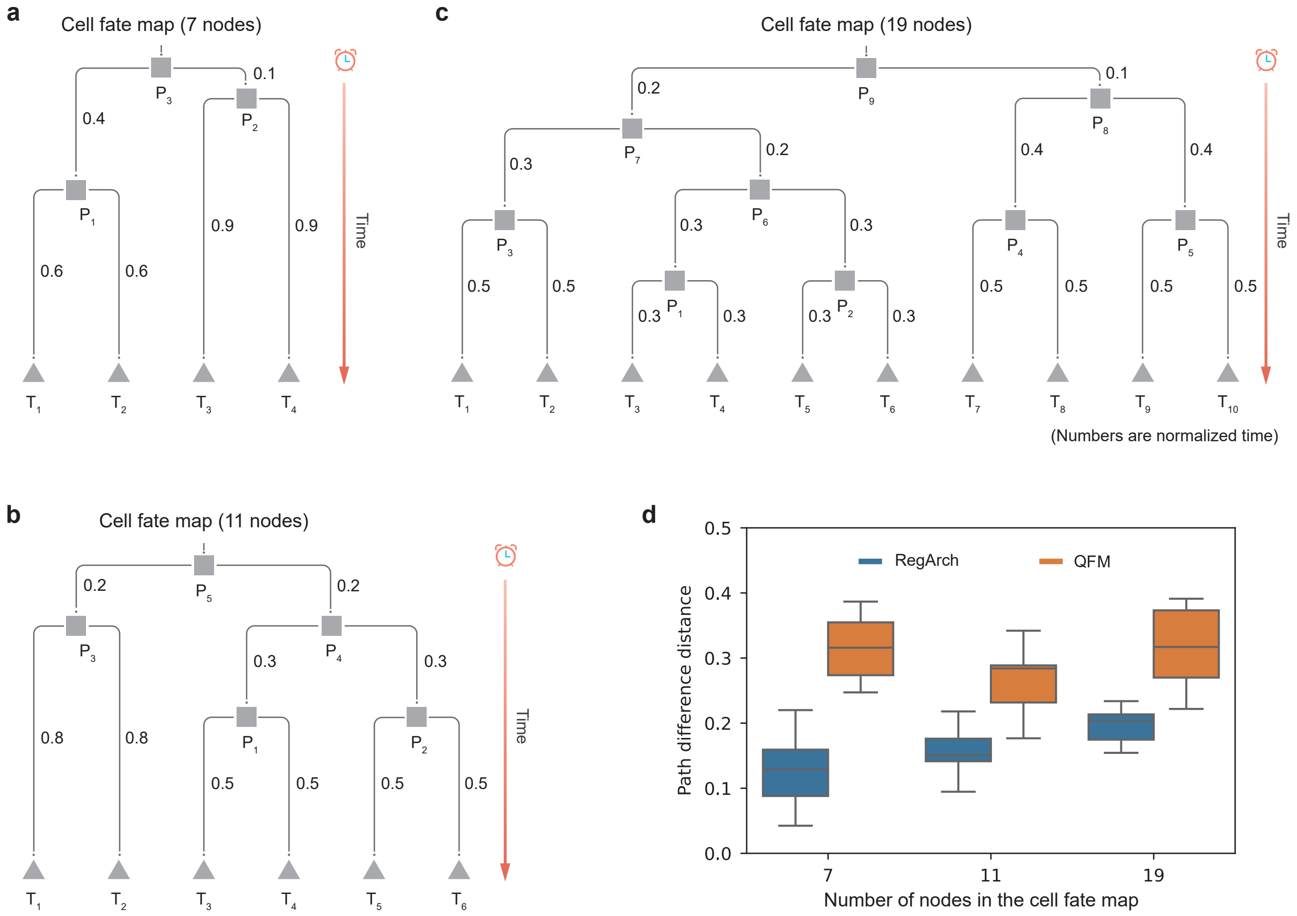


**Figure S4. Benchmarking time-scaled fate-map reconstruction against QFM.** **(a–c)** Ground-truth synthetic fate maps containing 7, 11, and 19 total nodes, respectively. Numbers indicate normalized lineage-time intervals. **(d)** Normalized path-difference distances between reconstructed and ground-truth fate maps for RegArch and QFM across the three tree sizes. Lower values indicate closer agreement with the ground-truth lineage structure.

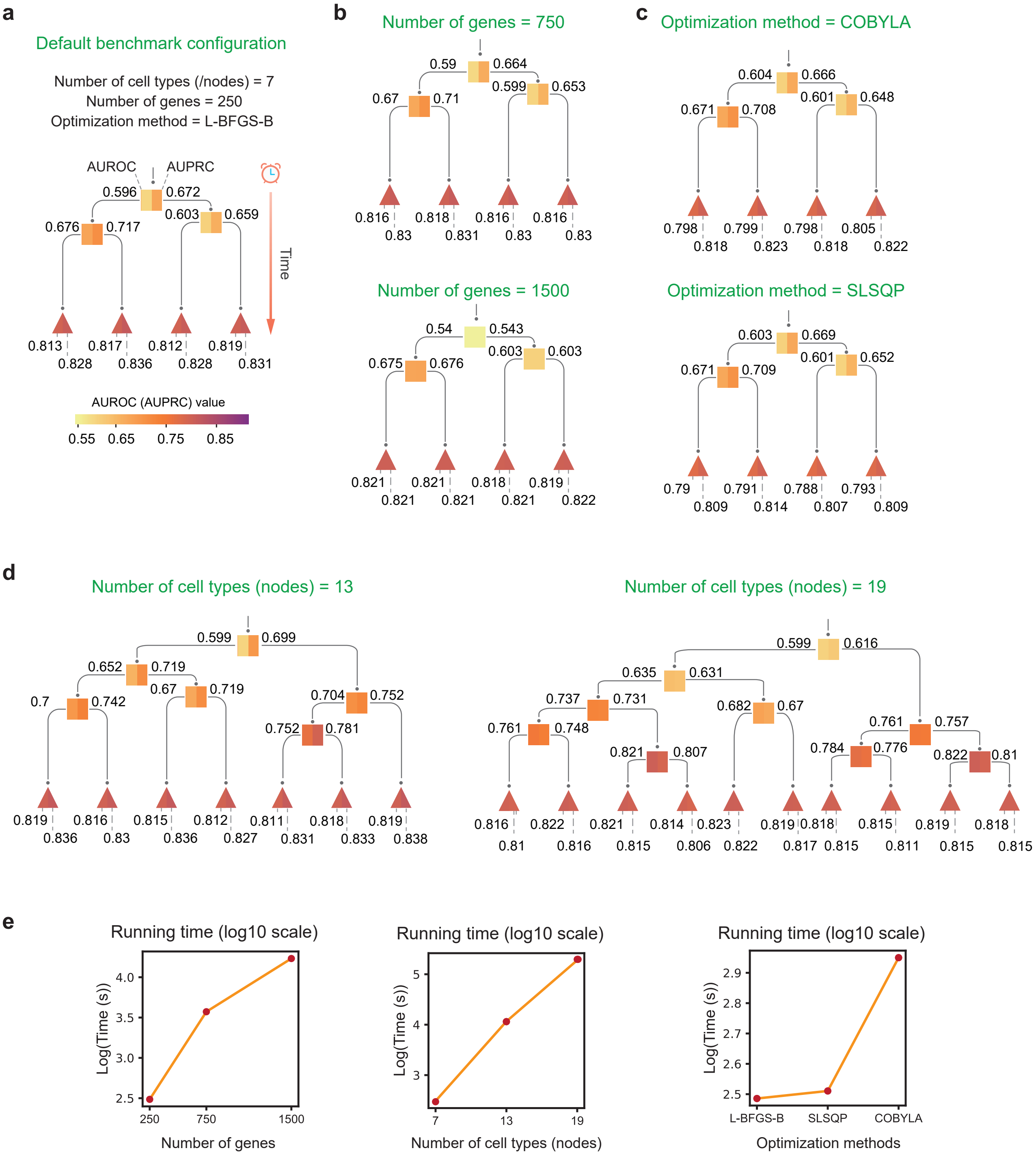


**Figure S5. Sensitivity and computational performance of RegArch across network sizes, fate-map sizes, and numerical optimizers.** **(a)** Node-level AUROC and AUPRC under the default benchmark configuration with seven fate-map nodes, 250 genes, and L-BFGS-B optimization. **(b)** Inference performance with the number of genes increased to 750 or 1,500. **(c)** Performance with COBYLA or SLSQP replacing the default L-BFGS-B optimizer. **(d)** Performance on larger fate maps containing 13 or 19 nodes. **(e)** Computational runtime as a function of gene number, fate-map node number, and optimization algorithm. Runtimes are shown on a $\log_{10}$ scale.

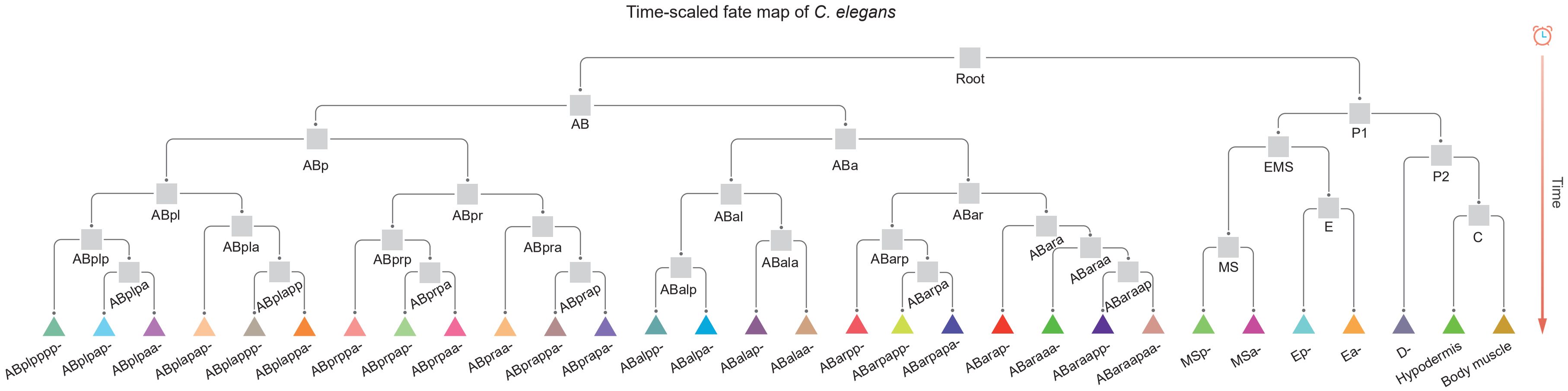

Time-scaled fate map of *C. elegans*
Time
Root
AB
P1
ABp
ABa
EMS
P2
ABpl
ABpr
ABal
ABar
E
C
ABplp
ABpla
ABprp
ABpra
ABalp
ABala
ABarp
ABara
MS
ABplpa
ABplapp
ABprpa
ABprap
ABarpa
ABaraa
ABaraap
ABplppp-
ABplpap-
ABplpaa-
ABplapap-
ABplappp-
ABplappa-
ABprppa-
ABprpap-
ABprpaa-
ABpraa-
ABprappa-
ABprapa-
ABalpp-
ABalpa-
ABalap-
ABalaa-
ABarpp-
ABarpapp-
ABarpapa-
ABarap-
ABaraaa-
ABaraapp-
ABaraapaa-
MSp-
MSa-
Ep-
Ea-
D-
Hypodermis
Body muscle

**Figure S6. Canonical time-scaled *C. elegans* lineage scaffold used for RegArch analysis.** The experimentally established embryonic lineage is shown from the root through major ancestral branches to the sampled terminal lineage states. Internal nodes follow standard *C. elegans* lineage nomenclature, and the horizontal axis indicates developmental progression.

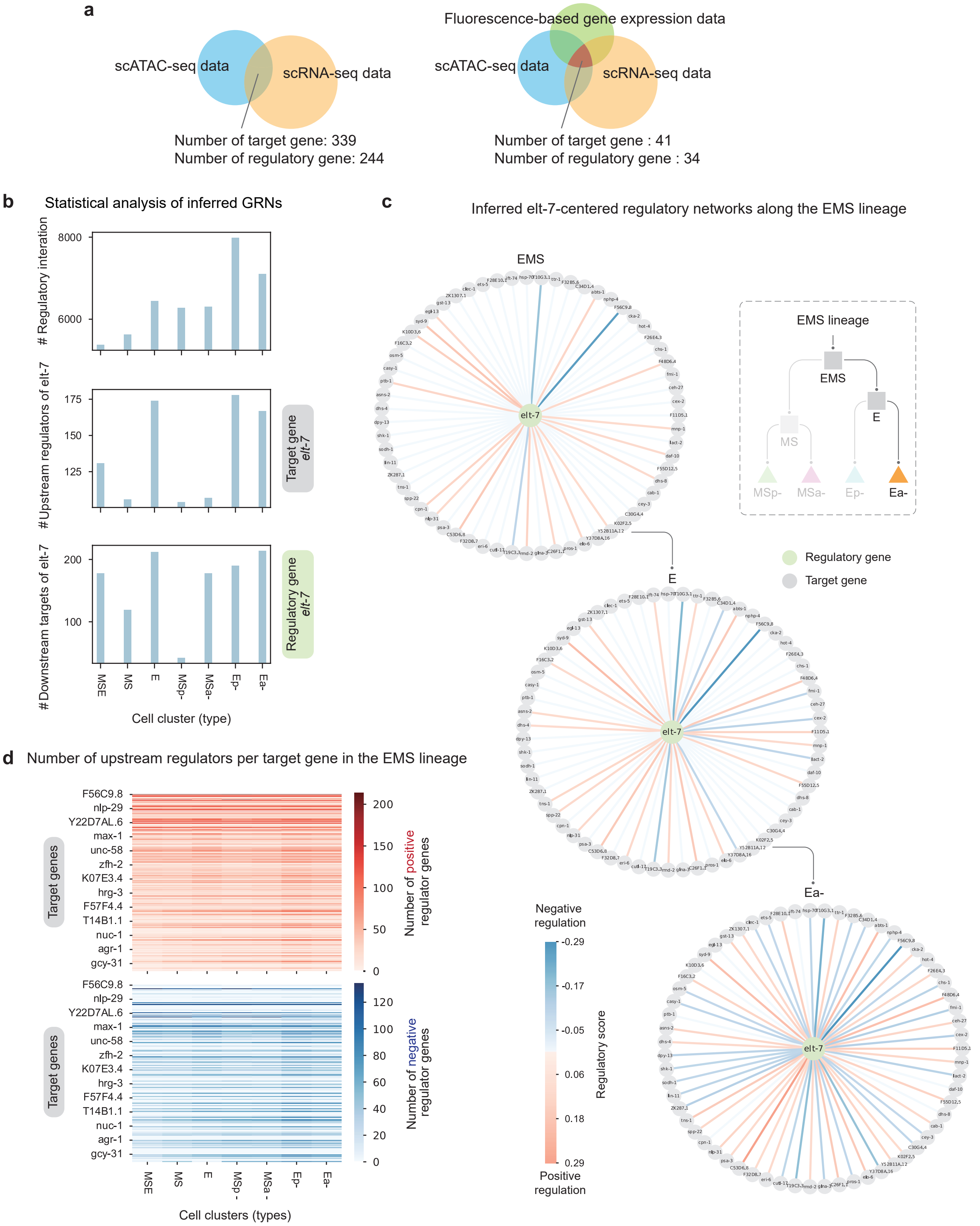


**Figure S7. Dataset intersections and full-scale lineage-resolved GRN analyses in *C. elegans*.** **(a)** Gene-set construction. The intersection of scRNA-seq and scATAC-seq data contains 244 regulatory genes and 339 target genes; further intersection with the fluorescence-based expression dataset yields 34 regulatory genes and 41 target genes. **(b)** Inferred GRN statistics across the EMS lineage: the total number of retained regulatory interactions, the number of upstream regulators of *elt-7*, and the number of downstream targets of *elt-7*. **(c)** Inferred *elt-7*-centered regulatory networks at representative EMS-lineage nodes. Red and blue edges indicate positive and negative inferred interactions, respectively; color intensity represents the RegArch regulatory score. **(d)** Counts of retained positive and negative upstream regulators per target gene across EMS-lineage states.

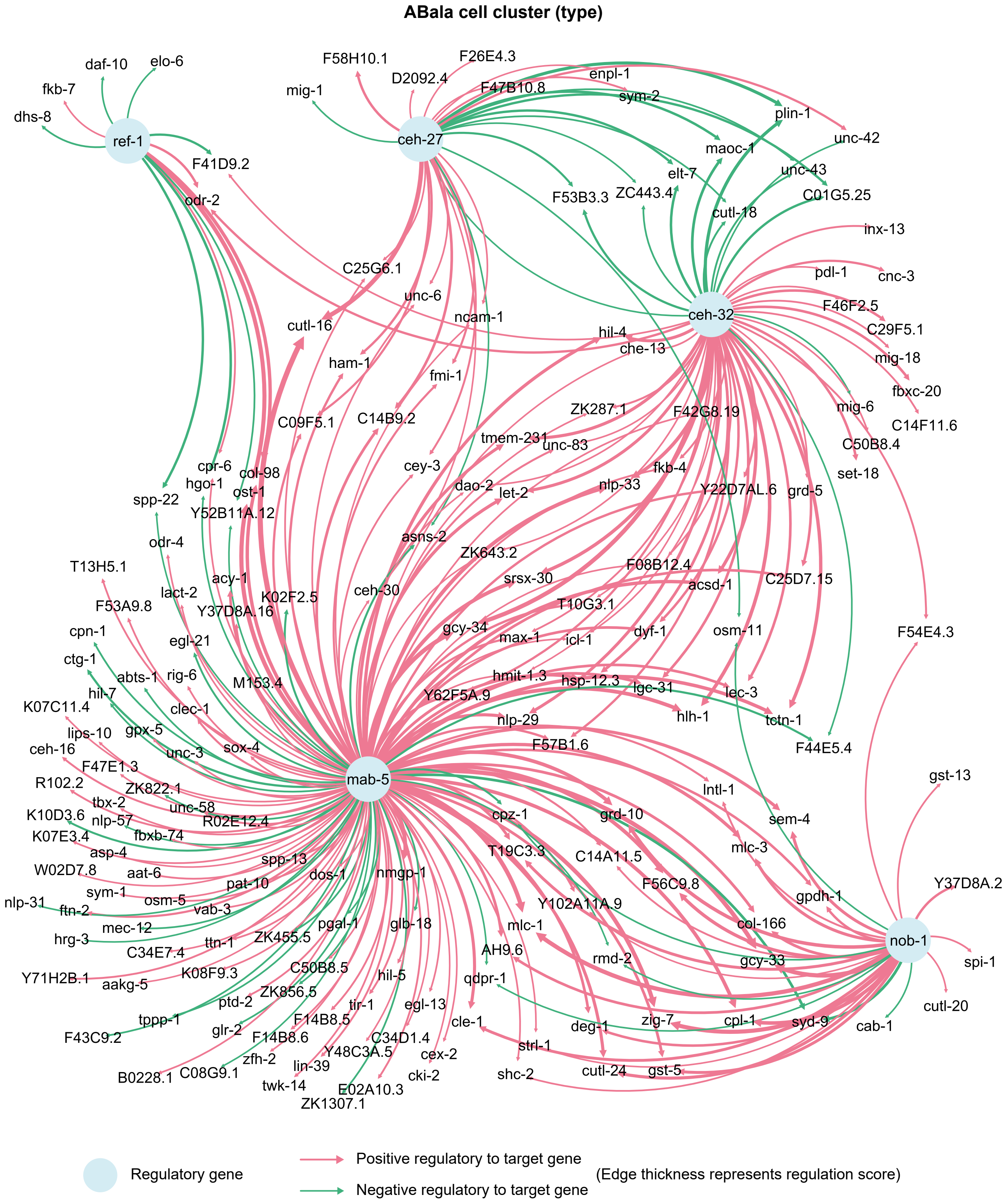


**Figure S8. Regulatory subnetwork of differentiation-associated regulators in the ABala lineage.** The subnetwork is extracted from the inferred ABala GRN. Highlighted regulator nodes indicate differentiation-associated candidates prioritized by DRC/DRS. Pink and green directed edges indicate retained positive and negative regulator–target interactions, respectively; edge thickness represents the RegArch regulatory score.

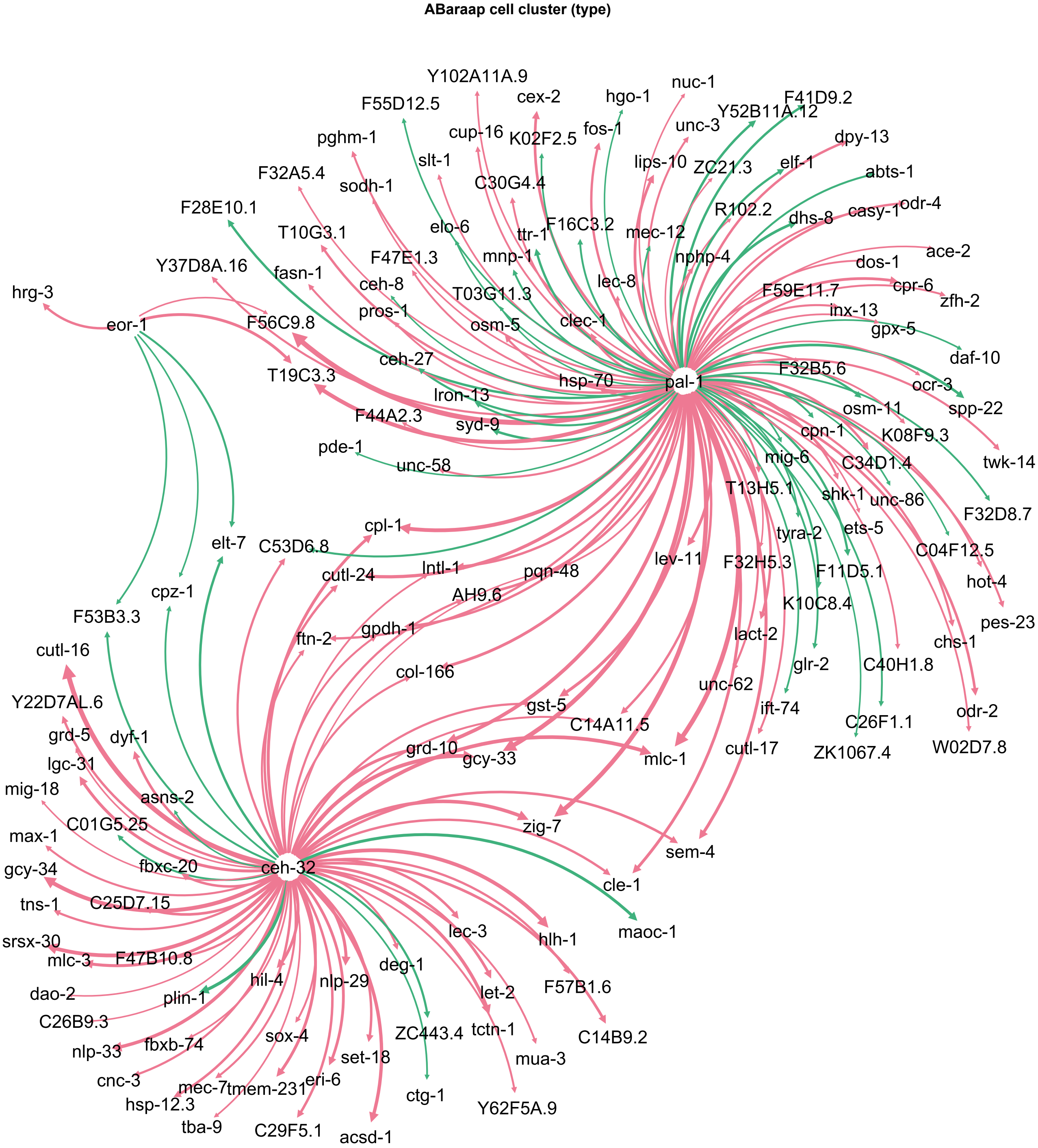


**Figure S9. Regulatory subnetwork of differentiation-associated regulators in the ABaraap lineage.** The subnetwork is extracted from the inferred ABaraap GRN. Highlighted regulator nodes indicate differentiation-associated candidates prioritized by DRC/DRS. Pink and green directed edges indicate retained positive and negative regulator–target interactions, respectively; edge thickness represents the RegArch regulatory score.

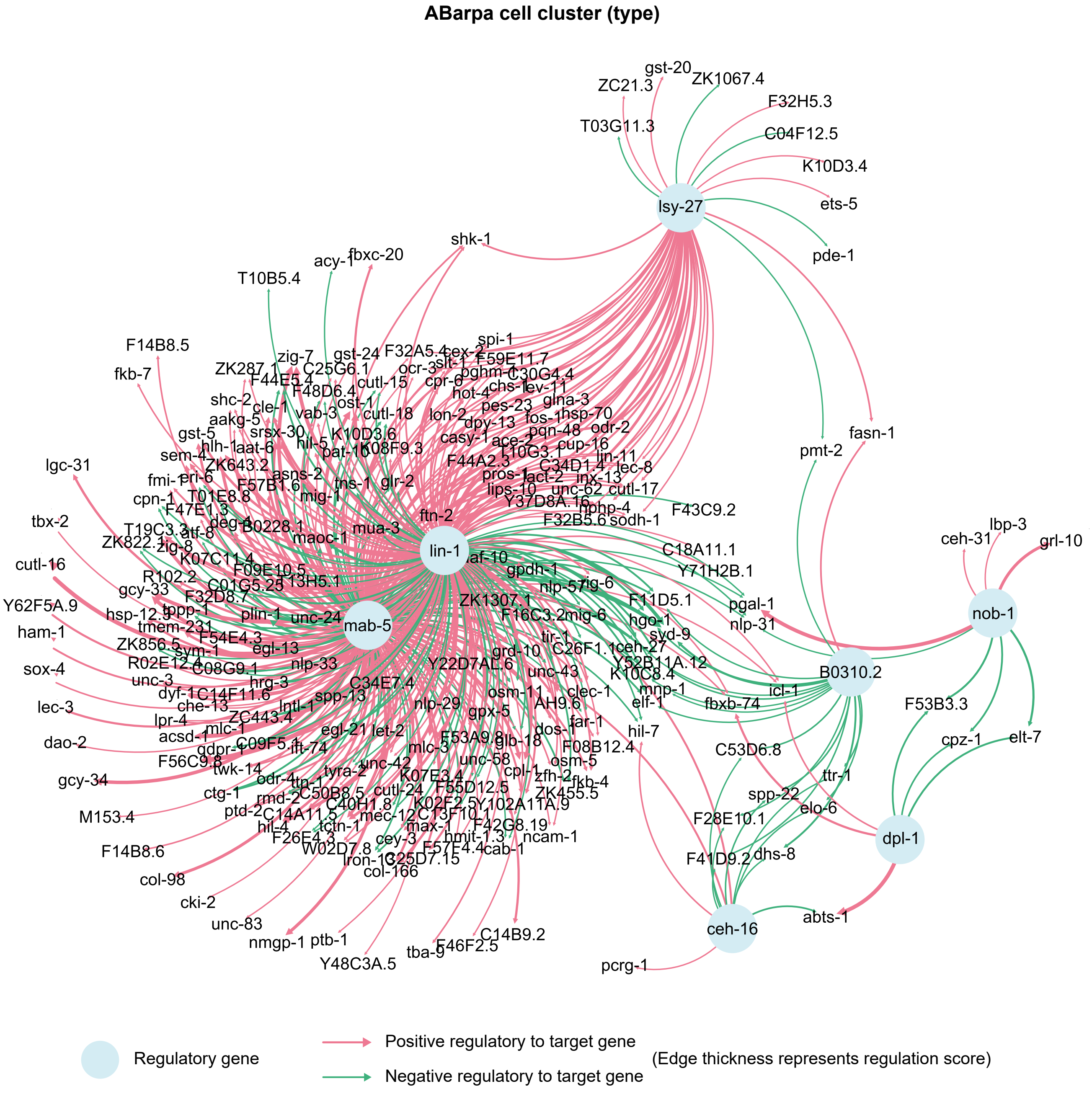


**Figure S10. Regulatory subnetwork of differentiation-associated regulators in the ABarpa lineage.** The subnetwork is extracted from the inferred ABarpa GRN. Highlighted regulator nodes indicate differentiation-associated candidates prioritized by DRC/DRS. Pink and green directed edges indicate retained positive and negative regulator–target interactions, respectively; edge thickness represents the RegArch regulatory score.

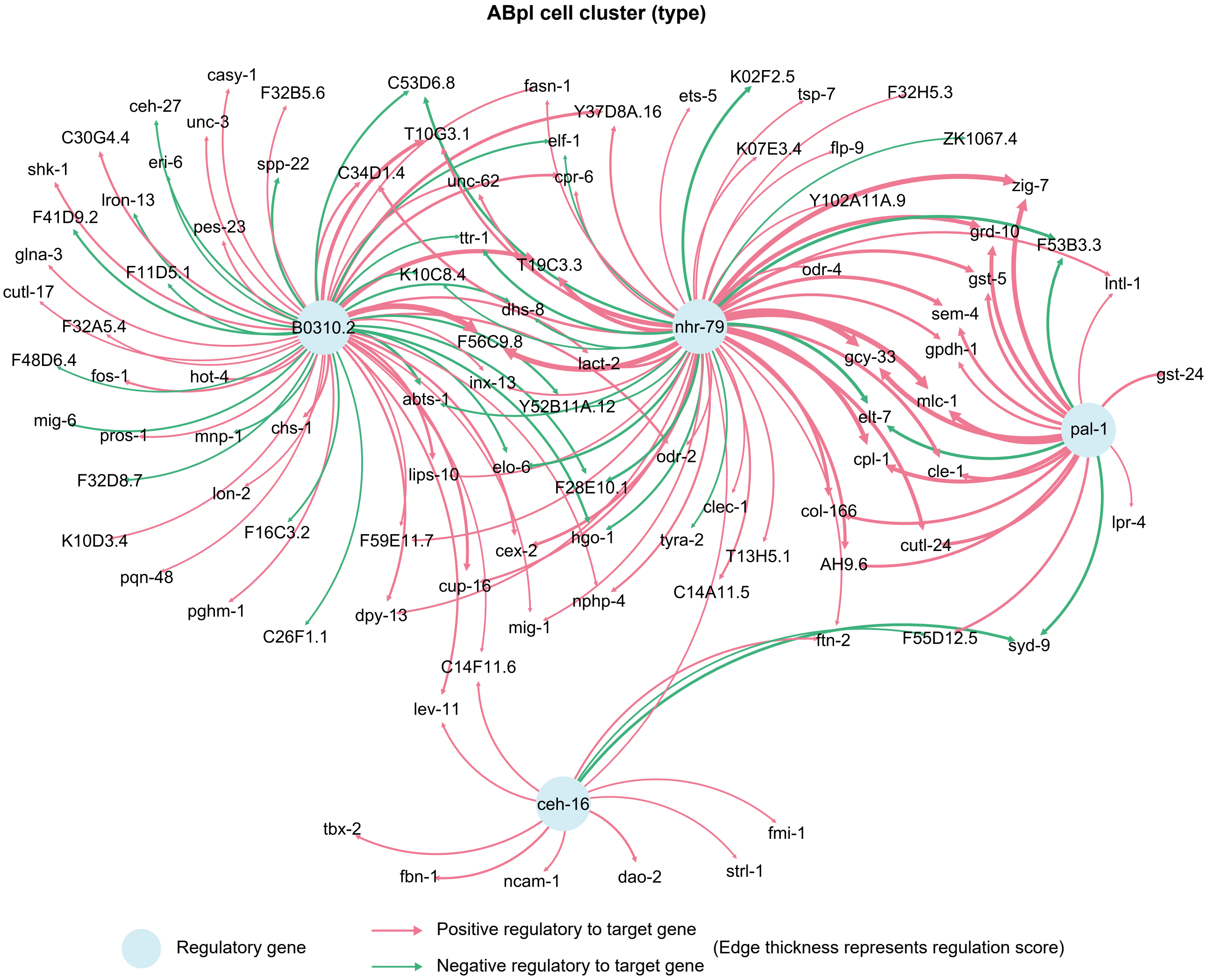


**Figure S11. Regulatory subnetwork of differentiation-associated regulators in the ABpl lineage.** The subnetwork is extracted from the inferred ABpl GRN. Highlighted regulator nodes indicate differentiation-associated candidates prioritized by DRC/DRS. Pink and green directed edges indicate retained positive and negative regulator–target interactions, respectively; edge thickness represents the RegArch regulatory score.

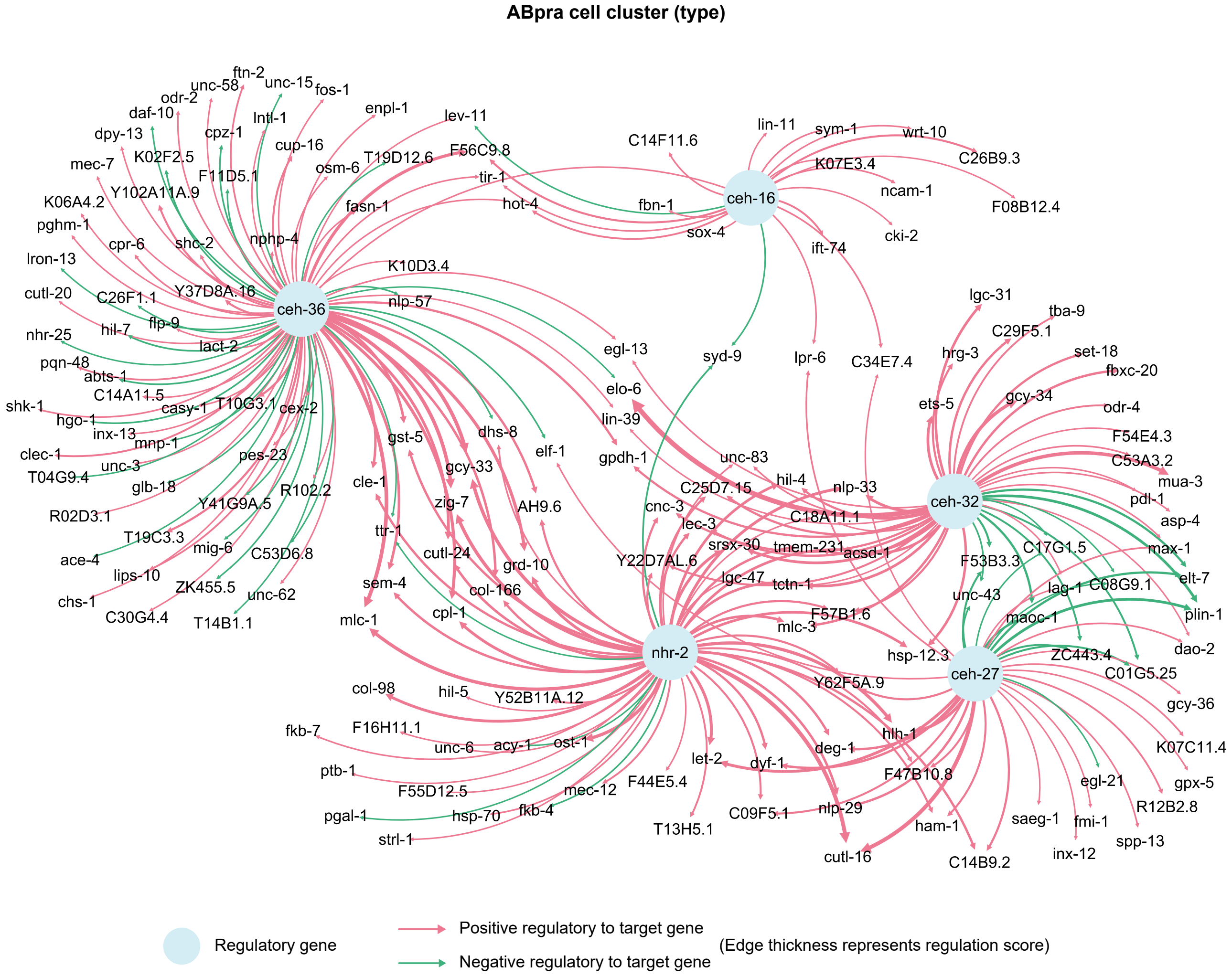



**Figure S12. Regulatory subnetwork of differentiation-associated regulators in the ABpra lineage.** The subnetwork is extracted from the inferred ABpra GRN. Highlighted regulator nodes indicate differentiation-associated candidates prioritized by DRC/DRS. Pink and green directed edges indicate retained positive and negative regulator–target interactions, respectively; edge thickness represents the RegArch regulatory score.

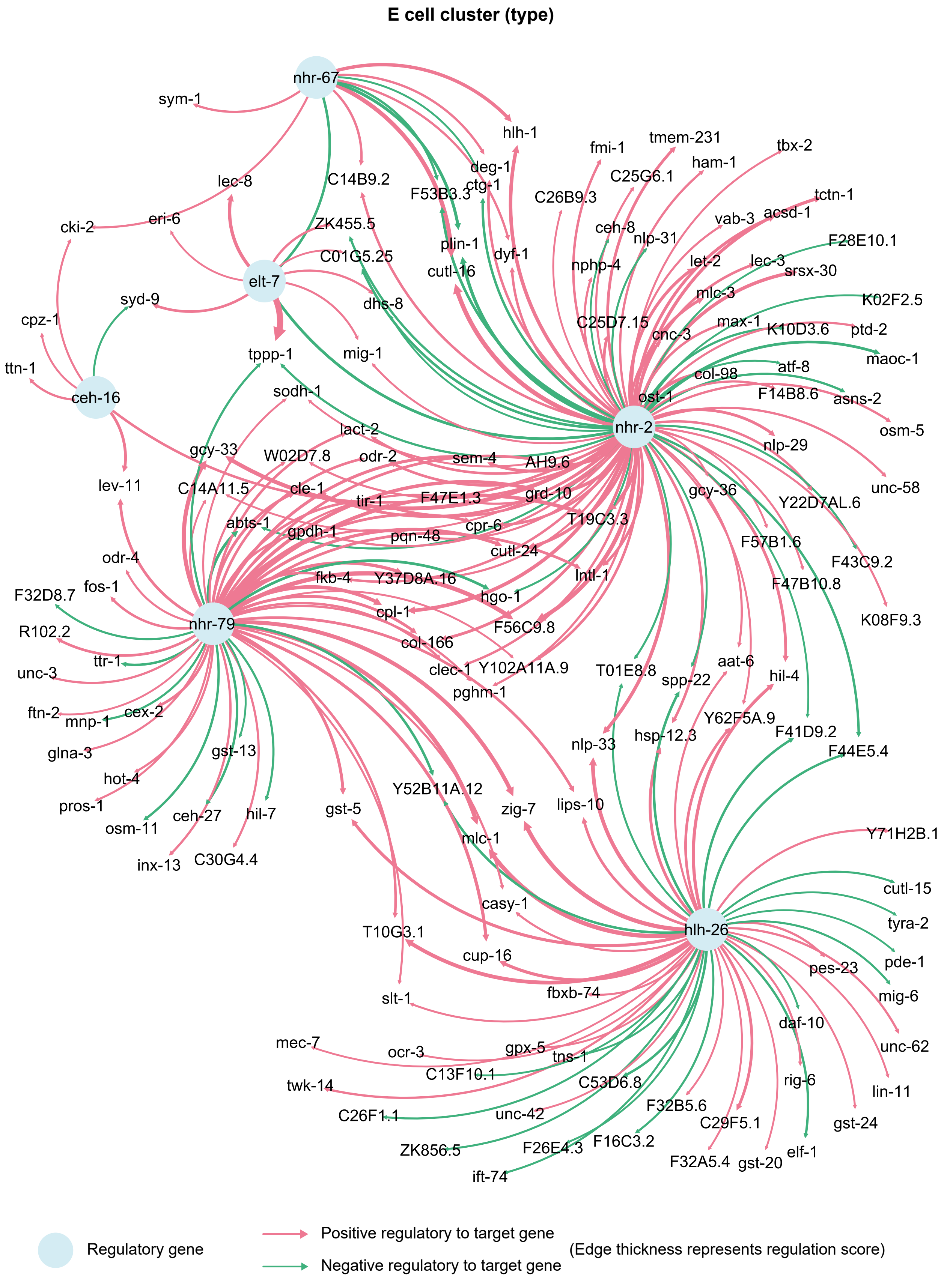


**Figure S13. Regulatory subnetwork of differentiation-associated regulators in the E lineage.** The subnetwork is extracted from the inferred E-lineage GRN. Highlighted regulator nodes indicate differentiation-associated candidates prioritized by DRC/DRS. Pink and green directed edges indicate retained positive and negative regulator–target interactions, respectively; edge thickness represents the RegArch regulatory score.

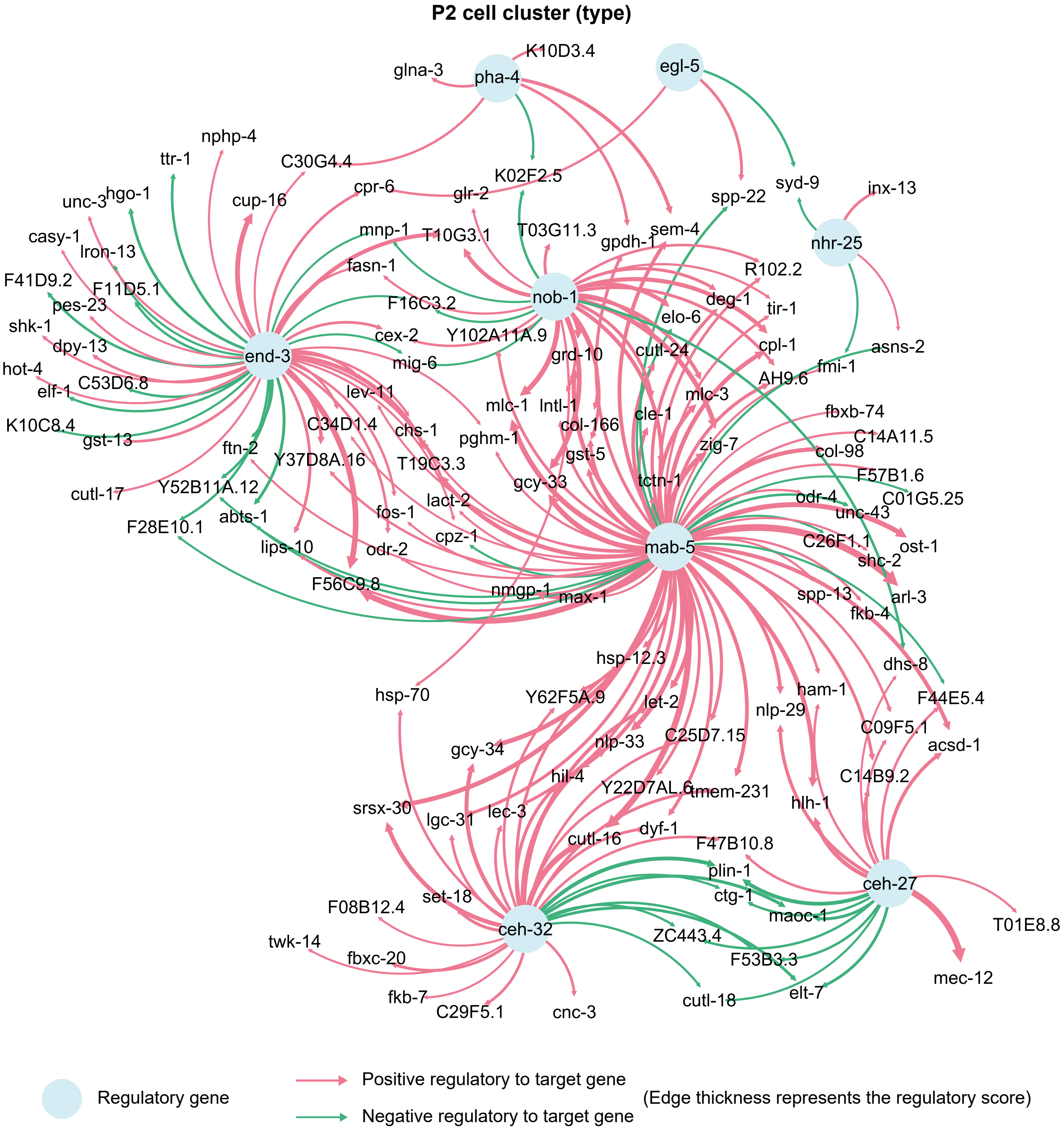


**Figure S14. Regulatory subnetwork of differentiation-associated regulators in the P2 lineage.** The subnetwork is extracted from the inferred P2 GRN. Highlighted regulator nodes indicate differentiation-associated candidates prioritized by DRC/DRS. Pink and green directed edges indicate retained positive and negative regulator–target interactions, respectively; edge thickness represents the RegArch regulatory score.

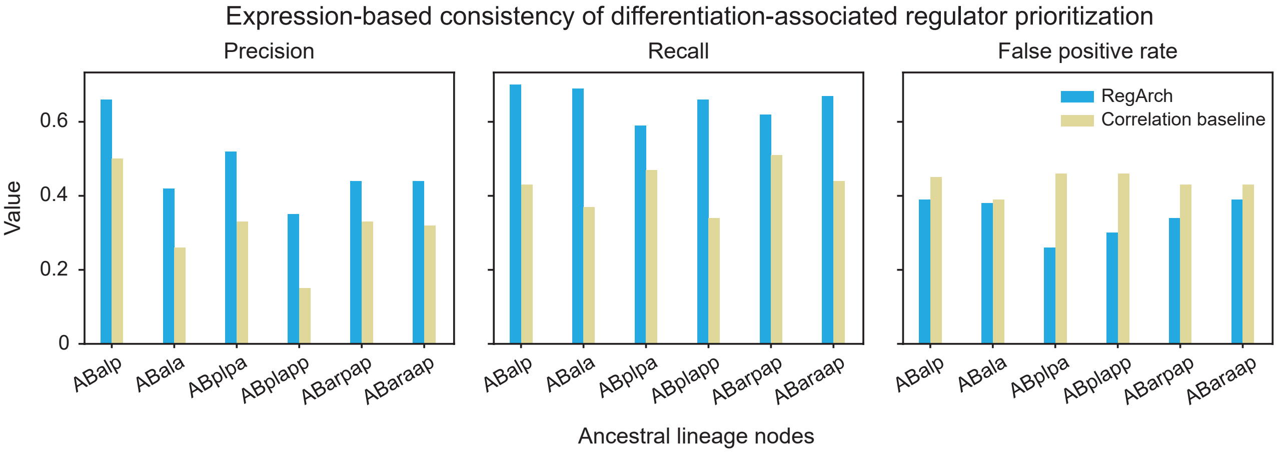


**Figure S15. Expression-based consistency comparison of differentiation-associated regulator prioritization using RegArch and a correlation baseline.** Precision, recall, and false-positive rate are calculated against the independent expression-based reference set at six evaluable ancestral lineage nodes. RegArch-based prioritization is compared with a correlation-based GRN followed by the same regulator-prioritization procedure. These metrics measure agreement with the expression-based reference and do not constitute direct functional ground truth for differentiation regulators.

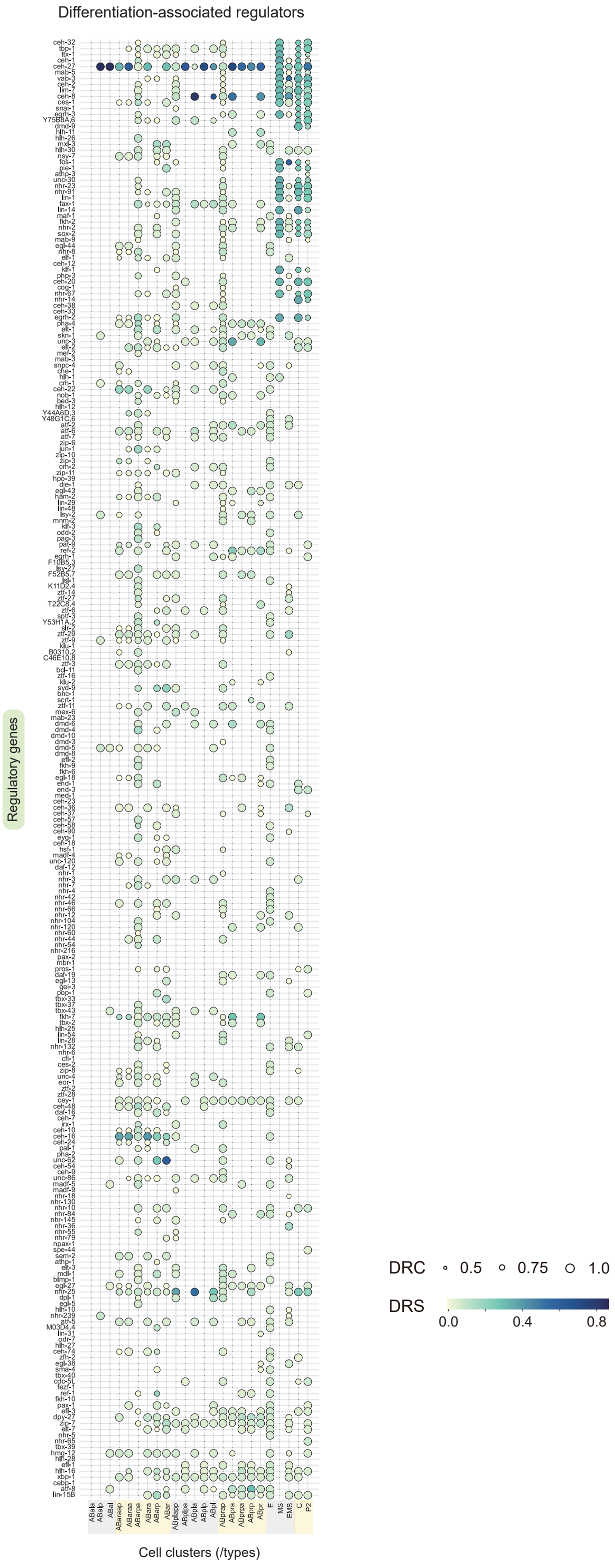

Differentiation-associated regulators
Regulatory genes
ceh-32
tbp-1
ttx-1
ceh-1
ceh-27
mab-5
vab-3
ceh-2
lim-7
ceh-8
ces-1
snai-1
egrh-3
Y75B8A.6
dmd-9
hlh-11
hlh-26
mxl-3
hlh-30
nsy-7
fos-1
pie-1
athp-3
unc-30
nhr-23
nhr-91
lin-1
fax-1
lin-14
maf-1
fkh-2
nhr-2
sox-2
mab-9
egl-44
nhr-8
elf-1
ceh-12
klf-1
php-3
ceh-20
cog-1
nhr-67
nhr-14
ceh-38
ceh-33
egrh-2
pha-4
elt-1
skn-1
unc-3
elt-2
mef-2
mab-3
snpc-4
che-1
hlh-1
crh-1
ceh-22
nob-1
bed-3
hlh-12
Y44A6D.3
Y48G1C.6
atf-2
atf-6
atf-7
zip-6
jun-1
zip-10
zip-3
crh-2
zip-11
hpo-39
die-1
egl-43
ham-2
lin-29
lin-48
lsy-2
mnm-2
klf-3
odd-2
pag-3
pat-9
ref-2
egrh-1
F10B5.3
lsy-27
F52B5.7
lsl-1
K11D2.4
ztf-14
ztf-27
T22C8.4
ztf-6
sptf-3
Y53H1A.2
slr-2
ztf-29
ztf-9
klu-1
B0310.2
C46E10.8
ztf-3
bcl-11
ztf-16
klu-2
syd-9
bnc-1
scrt-1
ztf-11
mex-6
mab-23
dmd-6
dmd-4
dmd-10
dmd-3
dmd-5
dmd-8
efl-2
fkh-9
fkh-6
egl-18
end-1
end-3
med-1
ceh-23
ceh-36
ceh-37
ceh-57
ceh-58
ceh-90
eyg-1
ceh-18
hsf-1
madf-4
unc-120
daf-12
nhr-1
nhr-3
nhr-7
nhr-4
nhr-42
nhr-46
nhr-66
nhr-12
nhr-104
nhr-120
nhr-60
nhr-44
nhr-54
nhr-216
pax-2
mbr-1
pros-1
daf-19
egl-13
gei-3
pop-1
tbx-33
tbx-37
tbx-43
fkh-7
tbx-2
hlh-25
lin-54
lin-28
nhr-132
nhr-6
cfi-1
ces-2
zip-8
unc-4
eor-1
ztf-2
ztf-28
cey-1
ceh-48
daf-16
ceh-7
irx-1
ceh-10
ceh-16
ceh-24
pal-1
pha-2
unc-62
ceh-54
ceh-9
unc-86
madf-5
madf-9
nhr-18
nhr-130
nhr-10
nhr-84
nhr-145
nhr-36
nhr-55
nhr-79
npax-1
spe-44
sem-2
athp-1
elt-3
mdl-1
blmp-1
egl-27
nhr-25
dpl-1
egl-5
hlh-10
nhr-239
atf-5
M03D4.4
lin-31
odr-7
hlh-27
ceh-74
zfh-2
egl-38
sma-4
tbx-40
cdc-5L
fezf-1
ref-1
fkh-10
pax-1
efl-3
dpy-27
zip-7
elt-7
nhr-5
nhr-65
tbx-39
hmg-12
hlh-28
efl-1
hlh-16
xbp-1
cebp-1
atf-8
lin-15B
ABala
ABalp
ABal
ABaraap
ABaraa
ABarpa
ABara
ABarp
ABar
ABplapp
ABplpa
ABpla
ABplp
ABpl
ABprap
ABpra
ABprpa
ABprp
ABpr
E
MS
EMS
C
P2
Cell clusters (/types)
DRC 0.5 0.75 1.0
DRS
0.0 0.4 0.8

**Figure S16. Differentiation-associated regulator prioritization in full-scale *C. elegans* GRNs.** The analysis uses the larger gene set of 244 regulatory genes and 339 target genes. Across ancestral lineage nodes, circle size indicates Differentiation Regulation Coverage (DRC), and color indicates Differentiation Regulation Support (DRS). Higher values indicate broader coverage and greater mean regulatory support for positive interactions with descendant high-expression programs.

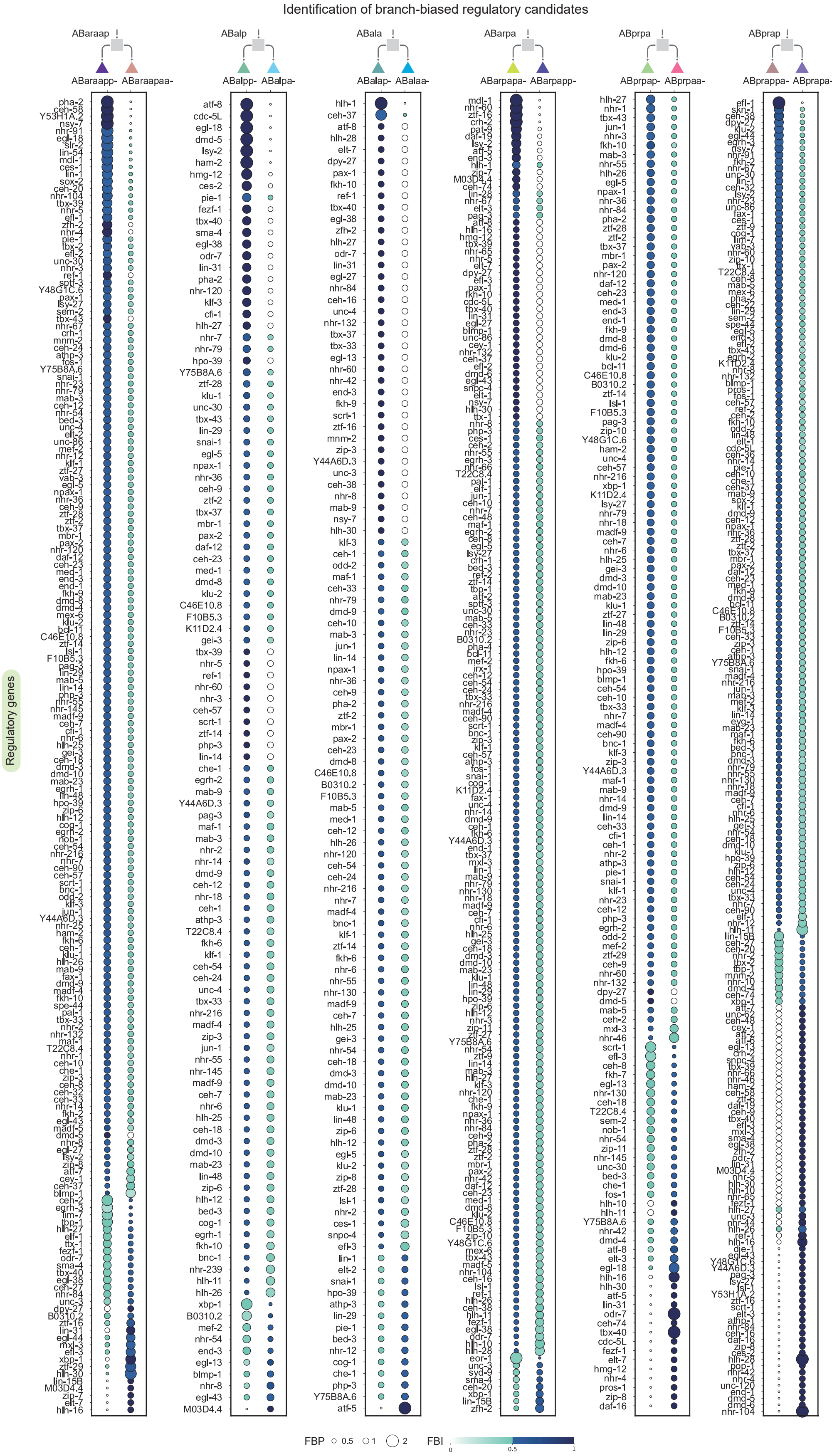


**Figure S17. Branch-biased regulatory candidates at representative *C. elegans* lineage bifurcations in full-scale GRNs.** Branch-specific regulator prioritization is shown for ABaraap, ABalp, ABala, ABarpa, ABprpa, and ABprap bifurcations using the 244-regulator/339-target gene set.

Circle size indicates Fate Bias Preference (FBP), and color indicates Fate Bias Index (FBI). Regulators satisfying $\mathrm{FBP} > 1$ and $\mathrm{FBI} > 0.5$ for a daughter branch are prioritized as branch-biased candidates.

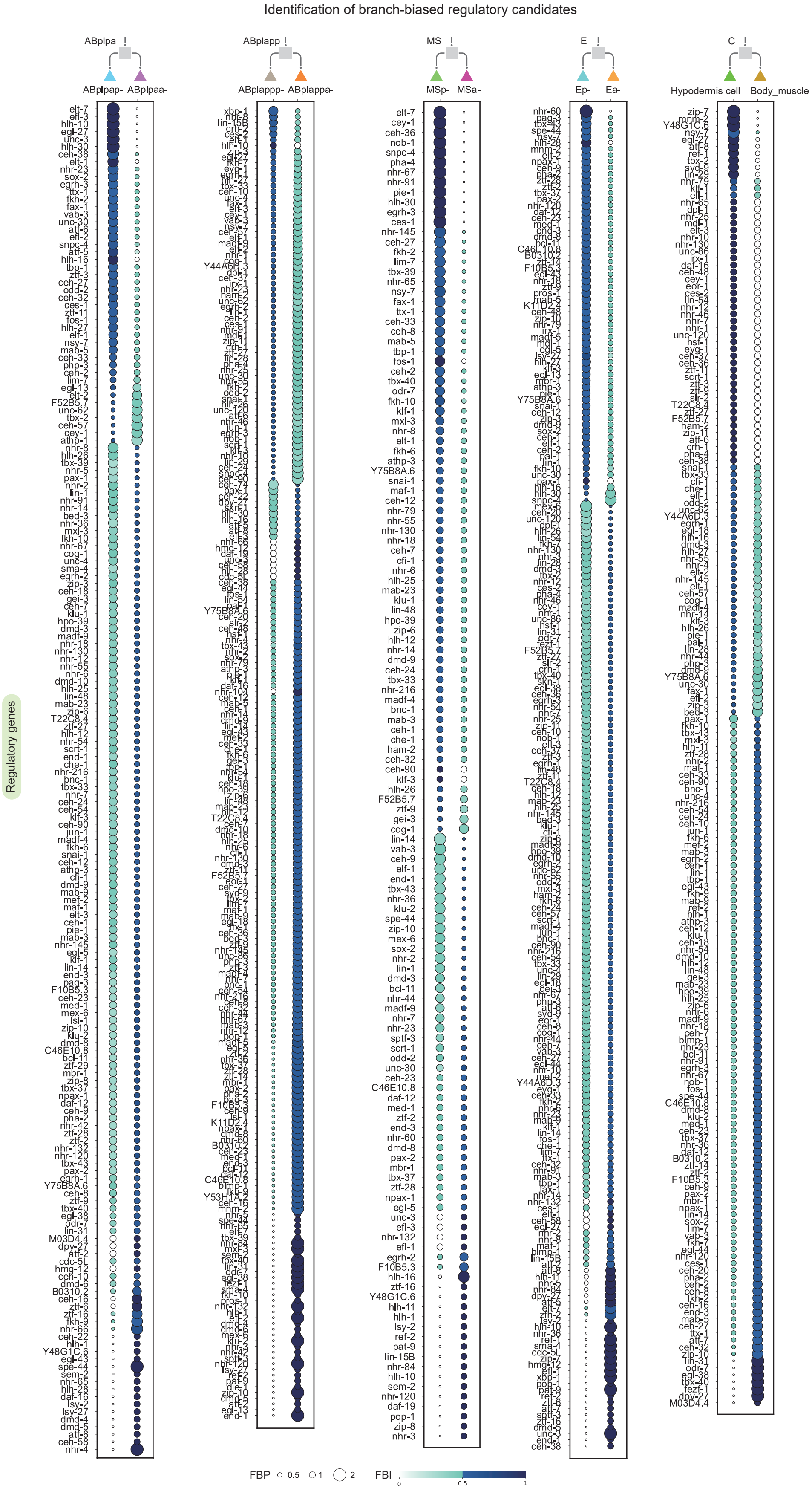


**Figure S18. Branch-biased regulatory candidates at additional *C. elegans* lineage bifurcations in full-scale GRNs.** Branch-specific regulator prioritization is shown for ABplpa, ABplapp, MS, E, and C bifurcations using the 244-regulator/339-target gene set. Circle size indicates Fate Bias Preference

(FBP), and color indicates Fate Bias Index (FBI). Regulators satisfying $\mathrm{FBP} > 1$ and $\mathrm{FBI} > 0.5$ for a daughter branch are prioritized as branch-biased candidates.

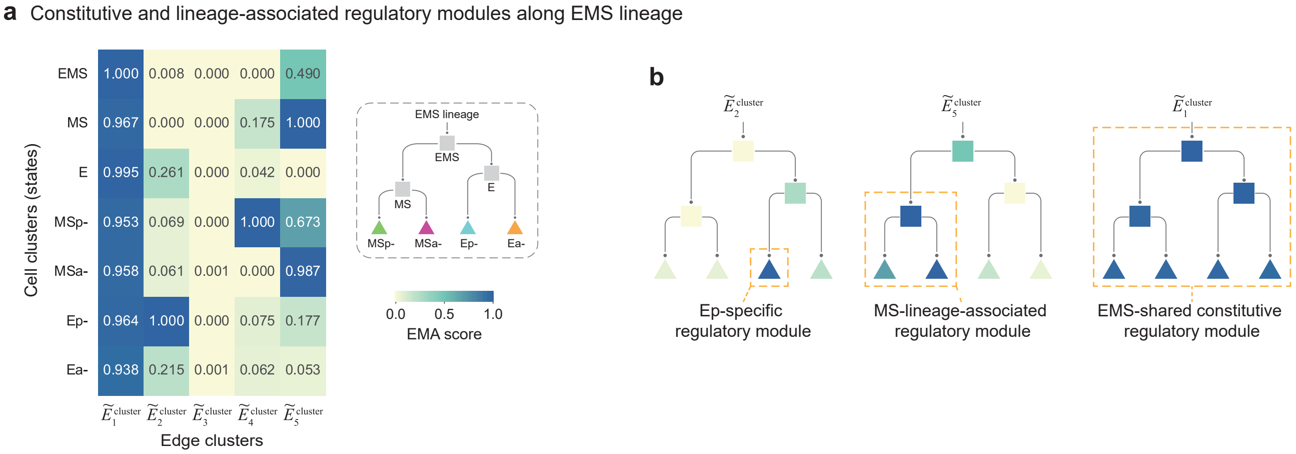



**Figure S19. Constitutive and lineage-associated regulatory modules across the EMS lineage in full-scale *C. elegans* GRNs.** **(a)** Edge Module Activity (EMA) for five fuzzy edge modules across EMS, MS, E, MSp-, MSa-, Ep-, and Ea-. Each value is the fraction of retained interactions from the corresponding module represented in the GRN at that lineage node. **(b)** Representative module-distribution patterns mapped onto the EMS fate map. $\widetilde{E}_2^{\text{cluster}}$ is predominantly specific to Ep, $\widetilde{E}_5^{\text{cluster}}$ is preferentially represented across the MS branch, and $\widetilde{E}_1^{\text{cluster}}$ is broadly retained across EMS descendants, representing an EMS-shared constitutive module.

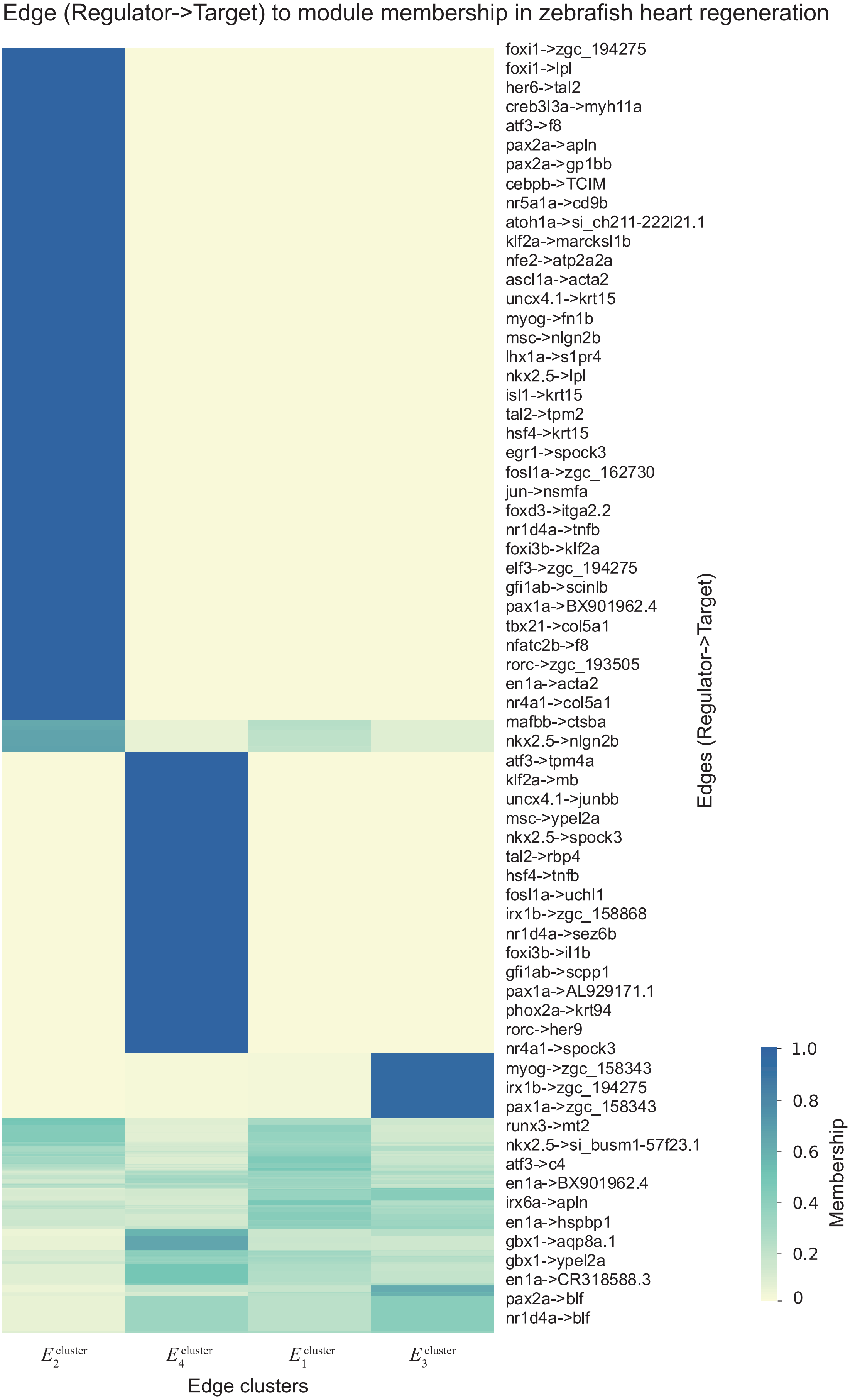

Edge (Regulator->Target) to module membership in zebrafish heart regeneration
foxi1->zgc_194275
foxi1->lpl
her6->tal2
creb3l3a->myh11a
atf3->f8
pax2a->apln
pax2a->gp1bb
cebpb->TCIM
nr5a1a->cd9b
atoh1a->si_ch211-222l21.1
klf2a->marcksl1b
nfe2->atp2a2a
ascl1a->acta2
uncx4.1->krt15
myog->fn1b
msc->nlgn2b
lhx1a->s1pr4
nkx2.5->lpl
isl1->krt15
tal2->tpm2
hsf4->krt15
egr1->spock3
fosl1a->zgc_162730
jun->nsmfa
foxd3->itga2.2
nr1d4a->tnfb
foxi3b->klf2a
elf3->zgc_194275
gfi1ab->scinlb
pax1a->BX901962.4
tbx21->col5a1
nfatc2b->f8
rorc->zgc_193505
en1a->acta2
nr4a1->col5a1
mafbb->ctsba
nkx2.5->nlgn2b
atf3->tpm4a
klf2a->mb
uncx4.1->junbb
msc->ypel2a
nkx2.5->spock3
tal2->rbp4
hsf4->tnfb
fosl1a->uchl1
irx1b->zgc_158868
nr1d4a->sez6b
foxi3b->il1b
gfi1ab->scpp1
pax1a->AL929171.1
phox2a->krt94
rorc->her9
nr4a1->spock3
myog->zgc_158343
irx1b->zgc_194275
pax1a->zgc_158343
runx3->mt2
nkx2.5->si_busm1-57f23.1
atf3->c4
en1a->BX901962.4
irx6a->apln
en1a->hspbp1
gbx1->aqp8a.1
gbx1->ypel2a
en1a->CR318588.3
pax2a->blf
nr1d4a->blf
Edges (Regulator->Target)
1.0
0.8
0.6
0.4
0.2
0
Membership
$E_2^{\text{cluster}}$
$E_4^{\text{cluster}}$
$E_1^{\text{cluster}}$
$E_3^{\text{cluster}}$
Edge clusters

**Figure S20. Fuzzy C-Means membership of regulatory edges in zebrafish heart regeneration.** The heatmap shows fuzzy membership values for inferred regulator–target interactions across four edge modules. Rows represent retained regulator–target interactions, and columns represent edge modules; darker colors indicate stronger membership. These values are subsequently used to define module-specific edge sets and calculate Edge Module Activity across the inferred fate map.
